# Inward opening pathway for substrate translocation in MFSD2A transporter and its inhibition by Lithium

**DOI:** 10.64898/2026.12.10.773056

**Authors:** Margarida Rosa, Anirban Das, Omar Alvarenga, Ariana Ivanić, Eva Gil-Iturbe, Anna Moon, Brian Kloss, Audrey M. Parrott, Rosemary J. Cater, Filippo Mancia, Matthias Quick, George Khelashvili

**Affiliations:** Physiology, Biophysics and Systems Biology Graduate Program, Weill Cornell Medical College, New York, NY, USA; Department of Systems and Computational Biomedicine, Weill Cornell Medicine, New York, NY 10065; Department of Psychiatry, Columbia University Irving Medical Center, New York, NY, USA; Department of Physiology and Cellular Biophysics, Columbia University Irving Medical Center, New York, NY, USA; Centre for Chemistry and Drug Discovery, Institute for Molecular Bioscience, The University of Queensland, St Lucia QLD 4072, Australia; New York State Psychiatric Institute, New York, NY, USA; Institute for Computational Biomedicine, Weill Cornell Medicine, New York, NY 10065, USA

**Author notes:** Corresponding Author: Address: Department of Systems and Computational Biomedicine, Weill Cornell Medicine, 1300 York Avenue, room LC-501C, New York, NY, 10065.

## Abstract

Major Facilitator Superfamily Domain containing 2A (MFSD2A) is a blood–brain barrier transporter mediating Na⁺-dependent uptake of fatty acids into the brain. During transport, MFSD2A transitions between outward-facing, occluded, and inward-facing states. We previously showed that Na⁺ and substrate binding at conserved E312 drive the outward-facing→occluded transition, but the path to the inward-facing state remained unclear. Here, using enhanced sampling molecular dynamics, we identify candidate structural intermediates along a proposed occluded→inward-facing pathway, associated with a tail orientation switch of the substrate interacting with E312 via Na^+^. This switch is related to extracellular vestibule contraction, Na^+^ unbinding from E312, and the substrate’s intracellular translocation. When Na^+^ is substituted by Li⁺, which inhibits transport, the substrate remains engaged in Li⁺-mediated interactions with E312. Binding assays reveal Li⁺’s 5-fold higher affinity for MFSD2A compared to Na⁺. These results offer novel mechanistic insights into MFSD2A-mediated transport and reveal the molecular basis of Li⁺ inhibition.

## INTRODUCTION

Major Facilitator Superfamily Domain containing 2A (MFSD2A) is a membrane transporter highly enriched within endothelial cells of the blood-brain barrier (BBB), where it mediates Na^+^-dependent uptake of omega-3 fatty acids in the form of zwitterionic lysolipids (e.g., lysophosphatidylcholine-docosahexaenoic acid, LPC-DHA)^1,2^. MFSD2A transport activity has been directly linked to suppression of transcytosis in brain endothelial cells and preservation of BBB integrity^3–5^. Single nucleotide polymorphisms in MFSD2A and/or changes in its expression levels have been implicated in severe neurological disorders including autosomal recessive primary microcephaly, developmental delay, neurodegeneration, intracranial hemorrhage, sepsis-associated encephalopathy, and Alzheimer’s disease^6–9^. Notably, Li^+^, a first-line treatment for bipolar disorder, inhibits MFSD2A-mediated transport^1^. Yet the structural mechanisms underlying MFSD2A transport and how these mechanisms are disrupted during dysfunction remain poorly understood.

MFSD2A belongs to a small subset of atypical MFS transporters (including MFSD2B, Spns1, Spns2, and LplT) ^9–14^, which, unlike most other members of the superfamily (e.g., GlpT, LacY, MelB, GLUTs)^15–19^, transport amphipathic lipidic substrates rather than water-soluble molecules. Similar to the other MFS transporters, MFSD2A contains 12 transmembrane helices arranged in two pseudo symmetric six-helix bundles, comprising the N-terminal (TM1-6) and C-terminal (TM7-12) domains^20,21^. The primary Na⁺-binding site is located in the intracellular (IC) region of the N-terminal bundle at the conserved residue D92 (**Figure 1**)^2^. Cryogenic electron microscopy (cryo-EM) structures have captured MFSD2A in outward-facing (OFS) and inward-facing (IFS) states, in which the central polar cavity, containing the conserved residue E312, becomes accessible from the extracellular (EC) or IC side, respectively^2,6,22,23^. Two pairs of membrane-exposed helices, TM2/11 and TM5/8, are arranged differently in these two states, forming a V-shape in the OFS and an inverted V-shape in the IFS (**Figure 1**)^22^. Thus, these helices form lateral openings (portals) toward membrane leaflets, suggesting they may serve as substrate entry and exit pathways during transport^22^.

**Figure 1.**
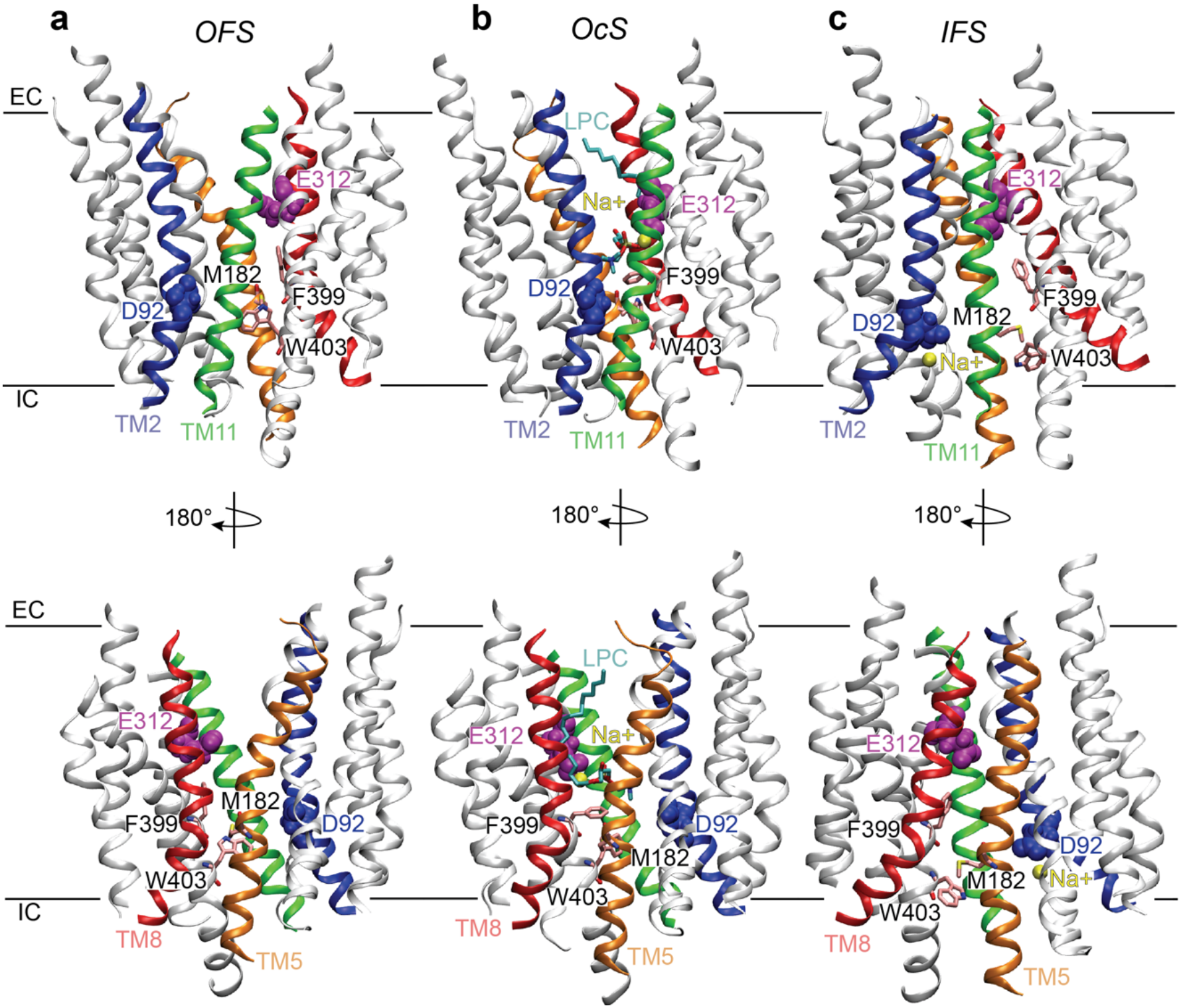
Structural states of MFSD2A. Structures of MFSD2A in the **(a)** outward facing state (OFS)^23^ PDB: 7N98; **(b)** occluded state (OcS), predicted model from atomistic MD simulations^22^; and **(c)** inward facing state (IFS)^2^ PDB: 7MJS. Key structural features are highlighted: TM2 (blue), TM5 (orange), TM8 (red), and TM11 (green). The intracellularly located primary Na⁺-binding site at D92 is shown in blue, while the proposed secondary Na^+^ binding site, at the central cavity residue E312 is shown in magenta. The IC gate residues M182, F399, and W403 are shown in pink licorice. Na^+^ is depicted as a yellow sphere and the LPC substrate in OcS is shown in licorice.

In our molecular dynamics (MD) simulations initiated from the OFS, lysolipid substrates from the EC membrane leaflet penetrated the transporter via the lateral portals toward the central cavity^22^. At this site, the substrate was stabilized in a head-down (flipped) orientation, with its headgroup bound to residue E312 via Na^+^-bridged interactions (**Figure 1b**), while the tail inserted between the aromatic residues F60, F61, and F329 in the EC vestibule^22^. Thus, the computations defined E312 as the secondary Na^+^-binding site. Importantly, the MD also revealed that the observed Na^+^-mediated substrate binding mode at this site triggered a concomitant transition of MFSD2A from OFS to an occluded state (OcS; **Figure 1b**)^22^. Our simulations initiated from the IFS additionally revealed that Na^+^ binding at the D92 site facilitated widening of the lateral portals between TM5/8, triggering substrate release to the cytoplasmic leaflet via a pathway opened by the dissolution of the IC network of functional gates comprising residues M182, F399, and W403^2^.

Together with functional data, these findings support a mechanism that combines elements from “rocker-switch” and “trap-and-flip” models in which substrates enter and exit via lateral membrane portals as the transporter undergoes conformational transitions between OFS, OcS, and IFS^1,2,6,22–24^. Central to this mechanism, Na^+^ mediates substrate trapping and concomitant protein occlusion as well as substrate IC release from the IFS, consistent with its well-established functional role in MFS transporters (e.g., OCTN2^25^, MelB^26^). However, mechanistic details of how Na^+^ mediates the OcS→IFS transition, a critical step enabling substrate translocation to the IC side, remain unknown. Elucidating this step is therefore essential for a complete understanding of MFSD2A’s transport mechanism.

To address this, we combined extensive unbiased atomistic ensemble MD simulations (∼millisecond cumulative time) with enhanced sampling Linear Discriminant Analysis – well-tempered metadynamics (LDA-WTMetaD)^27–31^. We validated computational findings by the established scintillation proximity binding (SPA)^32,33^ and flippase assays^24^, as well as by nano differential scanning fluorimetry (nanoDSF) thermostability assay^34^. Analysis of the ensemble MD data with time-lagged independent component analysis (tICA)^35,36^ and Markov State Models (MSMs)^36–38^ revealed previously uncharacterized candidate structural intermediates in MFSD2A along a proposed OcS→IFS transition pathway. LDA-WTMetaD confirmed that the intermediates lie along the energetically most favorable route connecting OcS and IFS, and revealed that along this route, the OcS→IFS transition is sequential: the IC gap between the TM2/11 pair and TM7 opens to give rise to the first intermediate. The EC side then closes in the second intermediate. Finally, the IC TM5/8 and TM2/11 lateral portals widen as the system enters the IFS. The rate-limiting step on the pathway is linked to the IC gate breaking. Interestingly, the transition to the intermediates from the OcS is related to the hydrocarbon tail of the Na^+^-coordinated substrate at E312 switching its orientation from being sequestered between TM1/8, as in OcS, to being inserted between TM7/8. This switch was temporally associated with Na^+^ unbinding from E312 and progression of the substrate toward the IC side.

These dynamic events appear to be specifically Na^+^-dependent. Indeed, when in our simulations the substrate at E312 was coordinated by inhibitory Li^+^, the tail orientation switch was still associated with transition to the intermediate. However, the substrate remained engaged in prolonged Li^+^-coordinated interactions with E312, preventing its forward translocation toward the IC side. The SPA further showed that Li⁺ binds MFSD2A with 5-fold higher affinity than Na⁺, and the flippase assay revealed that Li^+^ reduces MFSD2A’s Na^+^-dependent activity. Furthermore, the nanoDSF experiments suggest that MFSD2A samples different conformational ensembles under Na^+^- vs Li^+^-bound conditions. Together, our findings suggest a structural basis for substrate translocation in MFSD2A and a possible mechanism by which Li⁺ inhibits this process. These insights advance our mechanistic understanding of MFSD2A function and lay the foundation for future studies of conditions under which the transporter is dysfunctional.

## RESULTS

Our previous MD simulations revealed that Na^+^-bridged interactions between LPC-18:1 substrate (hereafter referred to as LPC) and residue E312 in the central cavity of MFSD2A promoted the protein conformational transition from OFS to OcS, a key step along the transport cycle^22^. However, the mechanistic role of Na^+^ in the subsequent OcS→IFS transition, which would enable substrate IC translocation from the central cavity remains unknown.

To address this question, we performed large-scale atomistic ensemble MD simulations of MFSD2A embedded in phosphatidylcholine (POPC)/LPC membrane in NaCl and an equivalent set of simulations in LiCl, replacing Na^+^ with Li^+^, which does not support MFSD2A-mediated transport^1^. For both NaCl and LiCl conditions, MD simulations were run in 456 independent 1μs-long replicates (see Methods) using the same starting structures (57 structures; each run in 8 replicates). These structures were derived from our previously published simulations^22^ initiated from the OFS and spanned a range of LPC insertion depths and ion occupancies. In these starting structures, the substrate headgroup penetrated the protein from either TM2/11 or TM5/8 portals and resided at various vertical depths within the cavity (**Figure 2)**. To further diversify the selected starting conformations, we considered varied ion occupancies at E312 and D92 (**Figure 3a**, **Supplementary Table 1**), with each site separately or simultaneously occupied by either Na^+^ (in the NaCl systems) or Li^+^ (in the LiCl systems) or left unoccupied (see Methods). Overall, the selected starting structures comprised a mixture of OFS-like and OcS-like conformations, as indicated by their low RMSDs (<1.56Å) to the cryo-EM OFS or the computationally predicted OcS structures, and substantially larger RMSD (>3Å) to the IFS (**Supplementary Table 1**).

**Figure 2.**
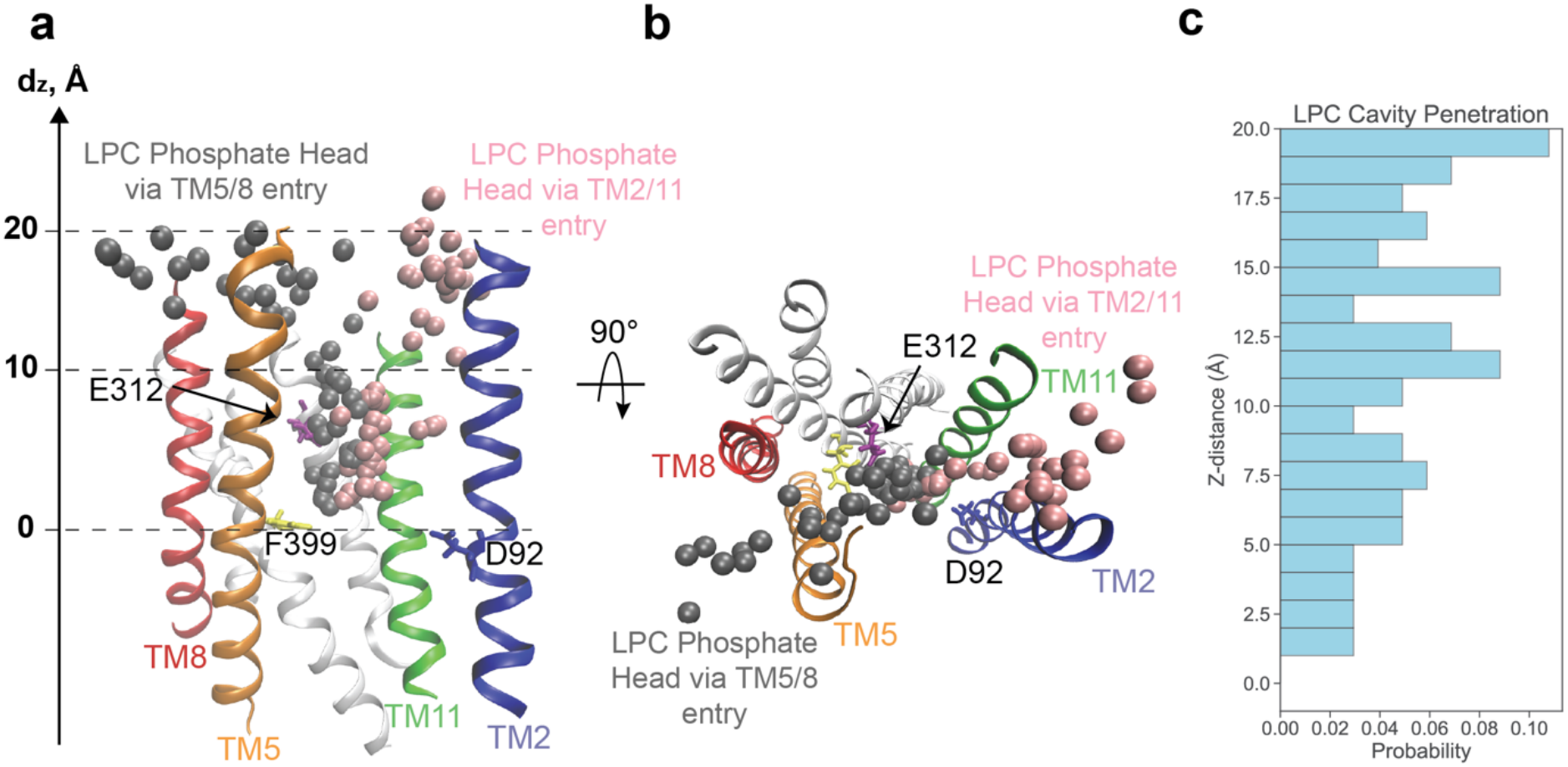
LPC insertion depths into MFSD2A in the starting frames for MD simulations. **(a)** Representative MFSD2A structure (selected TMs colored and labeled as in Figure 1) showing the superposition of LPC phosphorus (P) atoms from the previous MD trajectory frames, displayed as spheres. The z-axis (d_z_) is shown alongside the structure, with dashed lines representative of z=0,10, and 20 Å vertical levels, with z=0 defining F399 Cα atom. The atoms penetrating the central region through the two distinct pathways, TM5/8 and TM2/11, are colored in grey and pink, respectively. Residues D92, E312, and F399 are shown in blue, magenta and yellow respectively. **(b)** The same image viewed from the EC side. **(c)** Histogram of the z-directional distance between LPC P and the Cα of F399 (d_z_, see (a) for z axis definition).

**Figure 3.**
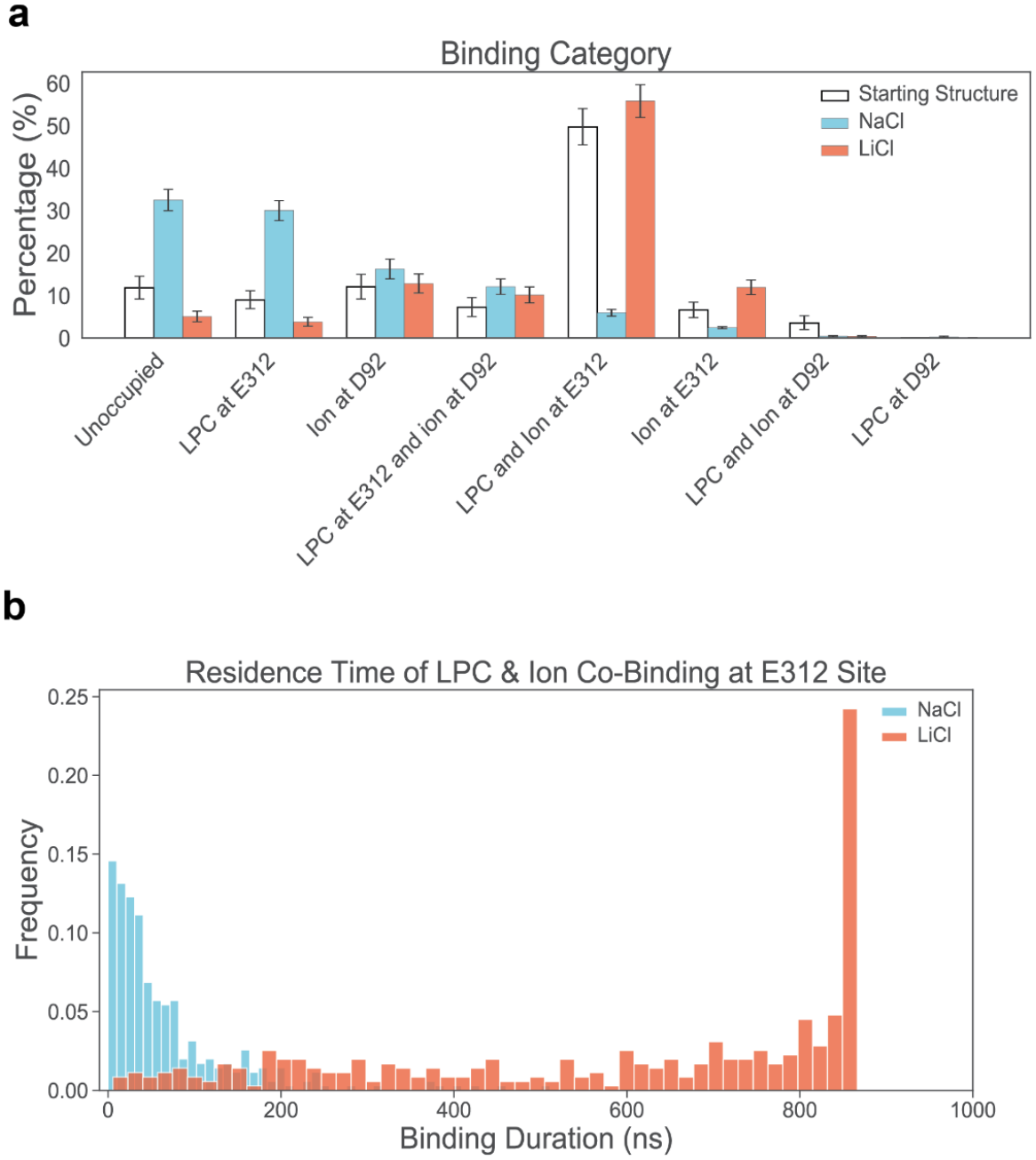
Ion and substrate binding preferences differ between NaCl and LiCl systems. **(a)** Percentage of simulation frames in each ion/ LPC binding category, shown for the starting frames (white bars; same for both NaCl and LiCl systems) and for the full NaCl (blue) and LiCl (red) trajectory ensembles. Error bars represent 95% confidence intervals from bootstrap resampling over independent trajectories; **(b)** Histograms of the LPC and ion co-binding time durations at residue E312 in NaCl (blue) and LiCl (red) systems.

### Compared to Na^+^, Li^+^ promotes more frequent and prolonged association between LPC and E312

Although all simulations were initiated from identical starting structures, during the dynamics, LPC and ion binding behaviors diverged between the NaCl and LiCl systems (**Figure 3a**). LPC and ion co-binding at the E312 site decreased drastically in NaCl simulations (from 50.9% to 6%) but increased in LiCl conditions (from 50.9% to 55.9%). In the NaCl system, we instead observed an increase in the “unoccupied” condition, where neither LPC nor ion was bound at E312 or D92 (from 8.8% to 32.4%), and an increase in the “LPC at E312 only” condition (from 7% to 30.1%). At the same time, the data show that the ion and LPC occupancies at D92 were changed minimally during MD in both the NaCl and LiCl systems (**Figure 3a**). These results suggest that the ion and LPC behaviors are the most divergent at the E312 site, whereby Li⁺ preserves LPC–ion co-binding at E312, while Na⁺ tends to unbind from E312, leaving this site either unoccupied or occupied solely by LPC.

Residence time analysis showed that in NaCl (blue in **Figure 3b**), LPC and ion co-binding events at E312 were relatively short-lived (<200ns), whereas in LiCl (red in **Figure 3b**), these interactions were much longer in duration (>800ns), suggesting that Li^+^ promotes longer-lasting LPC-ion interactions at E312. Because Li^+^ remains bound at E312 for extended periods while Na^+^ forms short-lived interactions, we examined the underlying kinetics by building MSMs and constructing transition pathways^36–38^.

### Transition pathway analysis reveals differential behaviors for Na^+^ and Li^+^ at E312

We constructed MSMs^36–38^ from 16 microstates representing all permutations of LPC and ion occupancy at E312 and D92 (**Supplementary Table 2**), and applied Transition Path Theory (TPT)^37,39,40^ to build transition pathways between microstates for the NaCl and LiCl systems (**Figure 4a-b**, see Methods for details). Focusing on the transitions initiated from the “LPC + Ion at E312” microstate (**Figure 4a-b**, cyan), in the NaCl system, ∼68.4% of transitions led to “LPC at E312 only”, reflecting Na^+^ dissociation while the substrate remained bound, and ∼27.2% led to the “unoccupied” microstate. In stark contrast, in the LiCl system, ∼88.5% of transitions proceeded to “ion at E312 only”, indicating Li⁺ retention after LPC unbinding, while only 7.5% led to Li^+^ dissociation. This highlights that unlike Na^+^, Li^+^ promotes persistent ion occupancy at E312, even in the absence of LPC, consistent with our previously published findings^2,22^.

**Figure 4.**
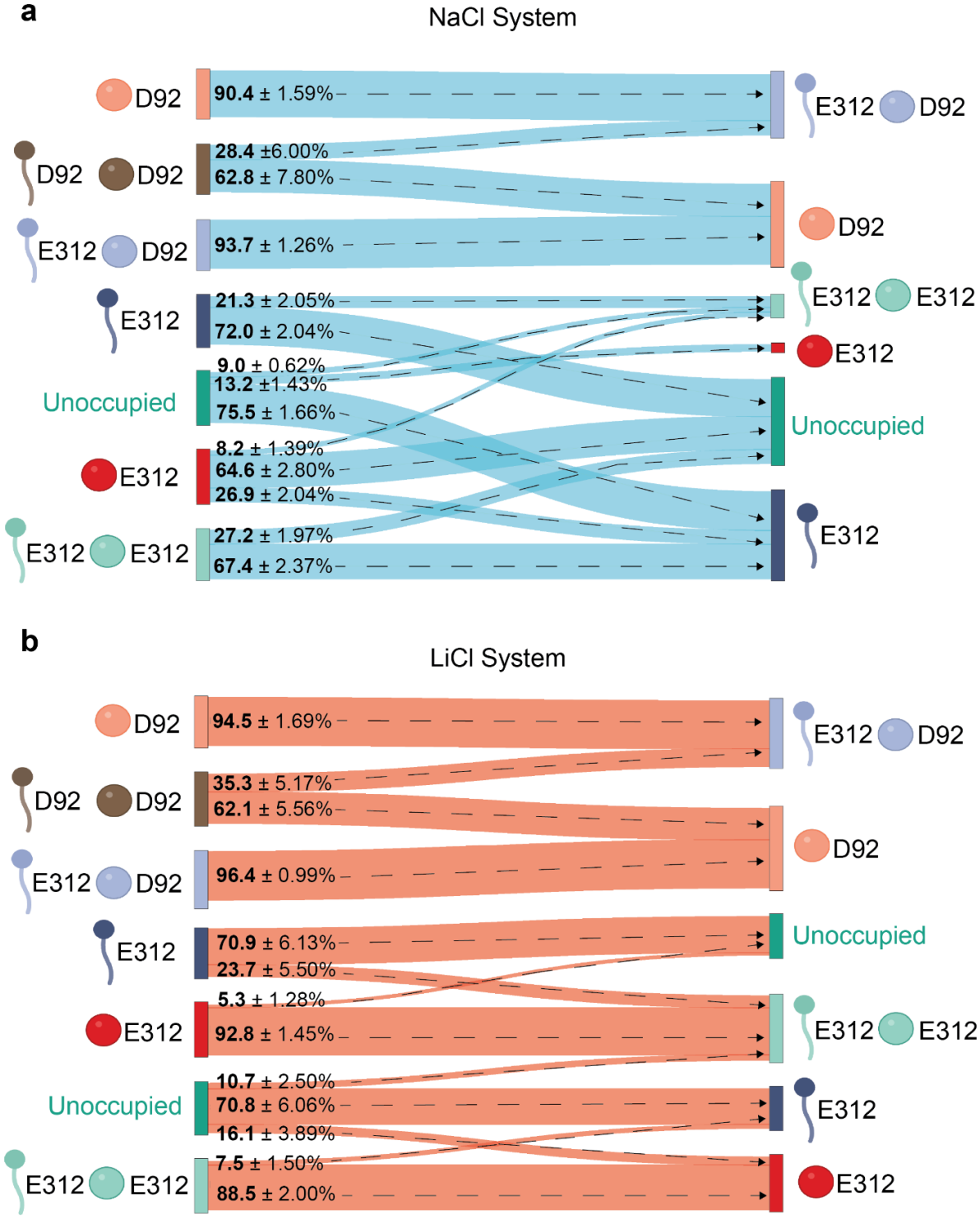
Transition pathways between microstates representing various ion/LPC binding conditions. (a-b) Sankey plots showing transition probabilities (from the MSM transition probability matrix) between microstates representing various ion/LPC binding conditions at the D92 and E312 sites in the NaCl (**a**) and LiCl (**b**) systems. The data excludes self-transitions. Uncertainties reported (95% confidence interval) were estimated by trajectory-level bootstrap resampling. For both panels only the transitions making up >5% of the total transitions are shown; the full complement of transition pathways is provided in **Supplementary Tables 3-4**.

Analysis of transitions initiated from the “ion at E312” microstate further highlights differences in the behaviors between the NaCl and LiCl systems. In NaCl, ∼64.6% of transitions led to the “unoccupied” microstate, indicating propensity for Na^+^ release. Conversely, in LiCl, 92.8% led to “LPC + ion at E312”, while only ∼5.3% led to Li^+^ unbinding, suggesting Li⁺ promotes LPC binding at E312. Together, these results indicate that Na^+^ tends to unbind at E312 while Li^+^ has a strong tendency to remain at E312 with or without LPC. In both ionic conditions, transitions from the “unoccupied” microstate preferentially led to LPC binding at E312, with a subset of the transitions ending up in the “LPC+Ion at E312” state (see full matrix of transitions in **Supplementary Table 3**). In contrast to the E312 site, transitions involving the D92 site showed largely similar trends for Na^+^ and Li^+^ (**Figure 4a-b**, **Supplementary Table 3**), suggesting D92 as a stable ion-binding site for these two ions.

### LPC binding to MFSD2A requires the presence of either Na⁺ or Li⁺

To test the computationally predicted coupling between ion binding and LPC interaction with MFSD2A, we next examined LPC binding using SPA-based equilibrium binding. Binding of 25 µM ^3^H-LPC to MFSD2A required the presence of either Na^+^ or Li^+^, with virtually indistinguishable binding activity under either condition (**Fig. 5a**). Testing the effect of varying concentrations of NaCl or LiCl on 25 µM ^3^H-LPC binding to MFSD2A revealed EC50 values of 100 µM (NaCl) and 20 µM (LiCl) for maximum ^3^H-LPC binding (**Fig. 5b**). The apparent binding affinity of LPC to MFSD2A was determined to be ∼40 µM in both Na^+^ and Li^+^ (**Fig. 5c**). This result reflects that the reported lack of transport activity when Na^+^ was replaced with Li^+^,^1^ cannot be attributed to differential substrate binding affinities but likely mirrors ion-specific differences in conformational changes as reported below in our computational findings.

**Figure 5.**
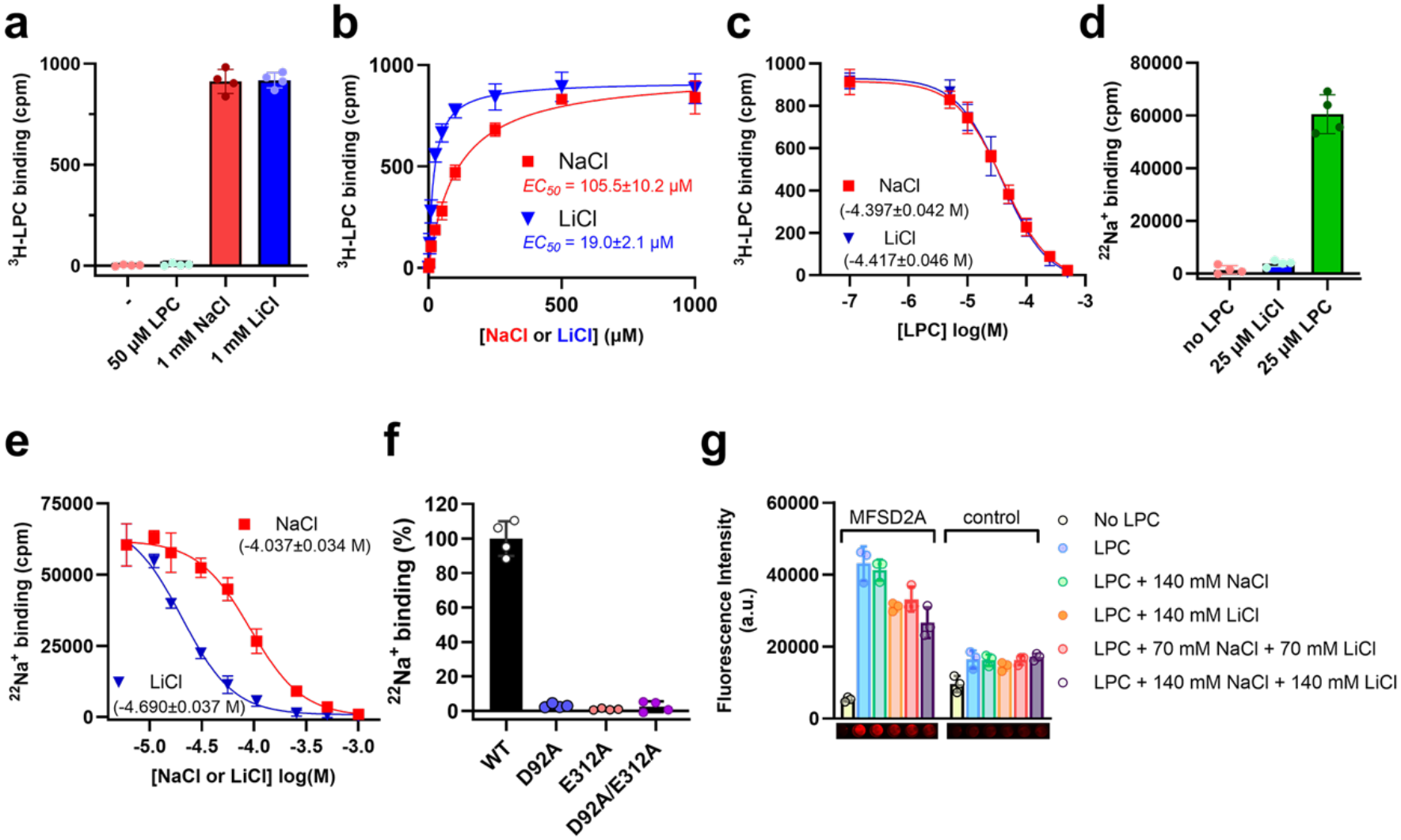
Functional characterization of MFSD2A. **(a)** Binding of 25 µM ^3^H-LPC by purified MFSD2A was measured with the SPA. The assay was performed in the absence of additional components, in the presence of 50 µM non-labeled LPC, or in the presence of 1 mM NaCl or 1 mM LiCl. The MFSD2A-specific signal (in counts-per-minute, cpm) was determined by subtracting the signal obtained in the presence of 400 mM imidazole, which competes with the His-tagged MFSD2A for binding to the copper-coated SPA beads, from the signal obtained in the absence of imidazole. Data are mean ± SD, n=4. **(b)** Binding of 25 µM ^3^H-LPC by purified MFSD2A was measured as shown in panel **a** in the presence of varying concentrations of NaCl or LiCl. Non-linear regression fitting of the background-corrected data (mean ± SD, n=4) was performed in Prism 11 to determine the effective concentration of NaCl or LiCl that yield 50% of maximum ^3^H-LPC binding (*EC_50_*) under the experimental conditions. The mean *EC_50_* ± s.e.m of the fit for each condition is displayed in the figure. **(c)** The effective concentration (*EC_50_*) of non-labeled LPC to displace 50 % of 25 µM ^3^H-LPC bound to MFSD2A was measured by isotopic dilution. The assay was performed either in the presence of 1 mM NaCl or 1 mM LiCl. Non-linear regression fitting of the background-corrected data (mean ± SD, n=4) was performed in Prism 11, and the mean log *EC_50_* ± s.e.m of the fit is displayed in parentheses) for each condition. Expressed in non-log scale, the *EC_50_* determined in the presence of NaCl is 40.12 µM, and for LiCl it is 38.26 µM. **(d)** Binding of 3 µM ^22^NaCl to purified MFSD2A was performed in the presence or absence of 25 µM LPC or 25 µM LiCl, revealing that Na^+^ binding by MFSD2A requires LPC. Background-corrected data are mean ± SD, n=4. **(e)** Binding of 3 µM ^22^NaCl to purified MFSD2A was performed in the presence of increasing concentrations of NaCl or LiCl. The assay was performed in the presence of 25 µM LPC. Isotopic replacement of ^22^Na^+^ with unlabeled Na^+^ yielded the effective concentration of unlabeled NaCl to replace 50% of 3 µM ^22^NaCl bound to MFSD2A, yielding a log *EC_50_* -4.037 ± 0.034 M (corresponding to 91.80 µM). Replacing 3 µM ^22^Na^+^ with non-labeled Li^+^ yielded the effective concentration of non-labeled LiCl to replace 50% of 3 µM ^22^NaCl bound to MFSD2A and was expressed as log *EC_50_* of - 4.690 ± 0.037 M (corresponding to an *EC_50_* of 20.42 µM). Background-corrected data (mean ± SD, n=4) were fit to a non-linear regression equation in Prism 11, and the mean log *EC_50_* ± s.e.m of the fit is displayed in parentheses) for each condition. **(f)** Binding of 3 µM ^22^NaCl to purified MFSD2A-WT, - D92A, E312A, or -D92A/E312A was performed in the presence of 25 µM LPC as shown in panel d. Background-corrected data were normalized with respect to MFSD2A-WT activity, and shown as mean ± SD, n=4. **(g)** Graphical representation of the flippase activity by MFSD2A-WT in proteoliposomes after 1-hour incubation in the absence and presence of LPS (sodium salt, 25 µM) and with the addition of 140 mM NaCl, 140 mM LiCl, and NaCl-LiCl mixture (70 and 140 mM of each), shown as mean ± SD, n=3. An unavoidable 25 µM Na^+^ contamination was present in the reactions with the commercially available LPS (sodium salt). The inset below shows a representative image of reaction wells from a 96-well plate after 1-hour incubation, showing LPS-dependent fluorescence produced by MFSD2A-WT in the presence of Na^+^ and partial inhibition by Li^+^. MFSD2A proteoliposomes (top row) showed significantly higher fluorescence than empty liposomes (bottom row) under equivalent reaction conditions.

### Na^+^ binding to MFSD2A is enhanced by LPC and is disrupted by Li^+^

To assess the interaction of Na^+^ and Li^+^ with MFSD2A we performed direct binding studies by means of the SPA in conjunction with radiolabeled Na^+^. **Figure 5d** shows that ^22^Na^+^ binding to MFSD2A is strictly dependent on the presence of LPC as binding in its absence, or in the presence of 25 µM LiCl, yielded a binding signal that was virtually indistinguishable from that observed in the control condition (in the presence of a molar excess of imidazole that competes with the binding of His-tagged MFSD2A to the copper-coated SPA beads)^32,33^. The displacement of ^22^Na^+^ bound to MFSD2A (when performed in the presence of 25 µM LPC) with non-labeled Na^+^ or Li^+^ revealed that the effective concentrations of Na^+^ (92 µM) or Li^+^ (20 µM) to replace 50% of 3 µM ^22^Na^+^ bound to MFSD2A reflect an about 5-fold apparent difference in competitive potency (**Fig. 5e**). These findings are consistent with the results from our MD revealing longer associations of Li^+^ with MFSD2A compared to Na^+^. Furthermore, the SPA also supports the results of our computational analyses described below proposing a mechanism according to which the higher apparent affinity of Li^+^ locks MFSD2A in a non-transporting conformation.

Attempts to determine differential effects of Na^+^ or Li^+^ on MFSD2A’s ion binding sites (D92, E312) were unsuccessful, as MFSD2A variants with replacement of D92 and/or E312 with Ala showed negligible binding of 3 µM ^22^Na^+^ (**Fig. 5f**), thus precluding robust determinations of the mutants’ apparent affinities for either ion. To determine the effect of Li^+^ on MFSD2A’s lipid translocation activity we performed the established flippase assay^24^ using MFSD2A reconstituted into proteoliposomes. The assay determines the transition of the MFSD2A substrate LPS (lysophosphatidylserine) from the outer leaflet of the membrane to the inner leaflet using a PS-sensitive fluorescent dye (PSVue550) incorporated into MFSD2A-containing proteoliposomes and control liposomes. Consistent with previous results^24^, the flippase activity in MFSD2A-containing proteoliposomes was strictly dependent on the presence of Na^+^. The addition of LPS in the presence of Na^+^ did not elicit a fluorescence signal above background in control liposomes (**Fig. 5g**). Note, however, that 25 µM of Na^+^ (as component of the 25 µM LPS used in the assay) stimulated Na^+^-dependent LPS incorporation in the inner leaflet of the proteoliposome membrane to levels similar to those observed at 140 mM NaCl (**Fig. 5g**). We conclude that the high apparent affinity of MFSD2A for Na^+^ as determined with the SPA (**Fig. 5e**) establishes flippase activity of MFSD2A even at concentrations below physiological Na^+^ concentrations. However, while we report Li^+^-dependent reduction of the flippase activity that is consistent with the computational studies, it appears that due to the high apparent Na^+^ affinity, contaminating Na^+^ in the assay buffer prevents Li^+^ from binding as the sole cation in MFSD2A.

### Na^+^ and Li^+^ induce distinct LPC binding modes at E312

Given the different binding affinities for Na^+^ and Li^+^, we next asked whether these differences were related to distinct modes of ion coordination at E312. To this end, we examined how the ions interacted with E312 and co-bound LPC, and how the LPC was positioned within the central cavity of the protein in the presence of Na^+^ or Li^+^. For this analysis, we focused on the 56 out of 456 trajectories initiated from the conformations in which both LPC and ion were simultaneously bound at E312, with the protein in OcS (selection is specified in **Supplementary Table 1**). Because the MD simulations for the Na^+^ and Li^+^ systems were initiated from identical structures (i.e., the same protein conformation and LPC binding mode), analyzing this set of trajectories enabled us to directly compare how the ion identity influences dynamics of the bound substrate (as described in this section) and concomitant protein conformational changes (described in the following section).

The trajectories were first analyzed for LPC tail orientation, LPC headgroup interactions with E312 and with Na⁺/Li⁺, and ion solvation. To quantify LPC tail orientation, we used a normalized signed-distance metric, S, relative to a plane *R* passing through the protein nearly vertically (see Methods and **Figure 6a-c**). As defined, S>0 values correspond to the tail orientations toward F60 and F61 (on TM1), where the tail becomes sandwiched between these two aromatic rings and that of the juxtaposed F329 on TM8 (**Figure 6c**), an orientation previously shown to facilitate OFS→OcS transition^22^. In contrast, S<0 values indicate the tail orientations toward F318 and I332 (**Figure 6a**) near the EC ends of TM7 and TM8.

**Figure 6.**
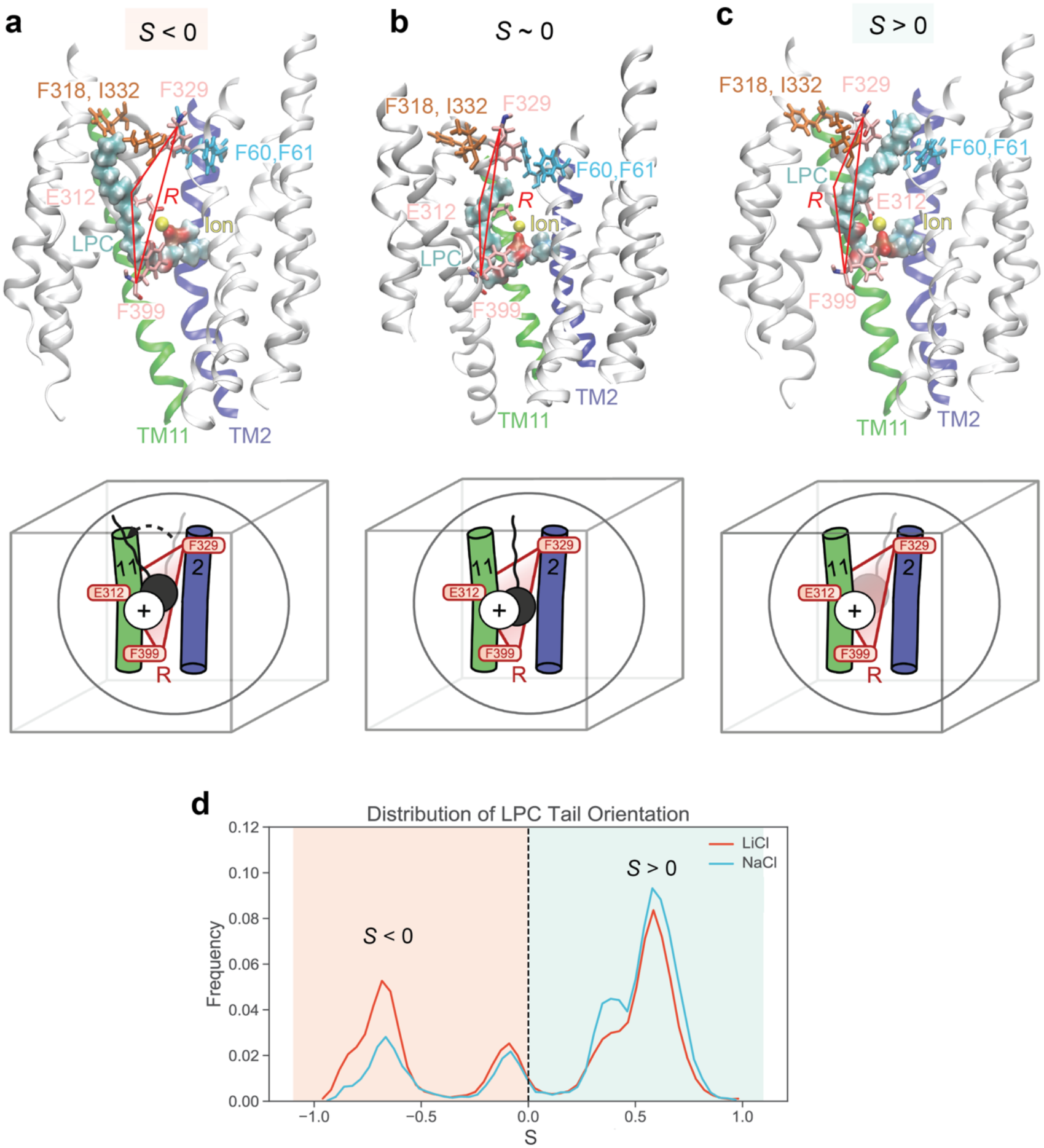
Different LPC tail orientation propensities when co-bound at E312 with ion in NaCl and LiCl systems. (a-c) Representative structural snapshots and corresponding cartoons showing different LPC tail orientations relative to the plane R passing through the Cα atoms of F329, E312, F399 residues, quantified by S (Eq.3-4 in Methods): **(a)** S<0, **(b)** S∼0, **(c)** S>0**. (d)** Distribution of normalized S values in the NaCl and LiCl systems.

Using this metric, we found that the LPC tail adopted distinct orientations depending on whether the E312 site was occupied by Na^+^ or Li^+^. Under Na^+^ occupancy, the tail largely sampled S>0 conformations, while under Li^+^ occupancy, sampling of S<0 conformations was increased (**Figure 6d**). As shown below, these distinct tail conformations related to stability of different protein conformations.

Analysis of the ion coordination shell at E312 revealed further differences between the NaCl and LiCl systems (**Supplementary Figure 2**). Li⁺ was coordinated by fewer atoms (mean ∼5.4) than Na⁺ (mean ∼6.3) and formed closer contacts with the E312 carboxylate (2.28 Å vs. 2.74 Å), bringing the LPC phosphate closer to E312 (4.92 Å vs. 5.76 Å in NaCl) and remaining more dehydrated than Na⁺ (2.47 vs. 3.48 coordinating waters). Together, these ion-specific differences in coordination and headgroup positioning provide an explanation for the different binding kinetics for the two ions at E312 uncovered in our MSM/TPT analysis.

### Dimensionality reduction tICA approach shows stabilization of OcS upon simultaneous substrate and ion binding at E312

To characterize how Na^+^ and Li^+^ ions modulate the conformational dynamics in MFSD2A, we first sought to identify metastable (high population) states visited by the protein in our simulations. To this end, we subjected our simulation data to a dimensionality reduction protocol, tICA (see Methods)^36,37^. During tICA, the MD trajectory frames were projected onto a space of tIC eigenvectors representing the slowest motions of the system. Construction of the tICA space required defining structural descriptors that would represent weighted components of the tIC eigenvectors. As detailed in Methods, we used a set of pairwise Cα residue distances as descriptors, previously identified as optimal features for structural differentiation of OFS, OcS and IFS states in MFSD2A through LDA-based^41^ and Convolutional Neural Network-based ML classification of MD trajectories^22^. These features, shown in **Supplementary Figure 1**, quantify distances between the EC ends of TM5/8, TM1/7, TM2/11, and TM6/12, as well as IC ends of TM2/11, TM3/7, TM7/11, and TM5/8.

The tICA dimensionality reduction performed on these distances resulted in the first three tICs accounting for ∼70% of the total variance of the system (**Supplementary Figure 4a)**, indicating that the dominant slow conformational transitions are well-captured within the 3D space of these tICs. Analysis of the descriptor contributions (**Supplementary Figure 4b)** revealed that the first tIC vector (tIC1) primarily reflects IC rearrangements between TM3/7 and TM7/11 as well as EC rearrangements between TM2/11. The second eigenvector (tIC2) is dominated by the EC TM5/8 distance, with additional contributions from the EC TM2/11 and the IC TM3/7 distances. The third eigenvector (tIC3) largely reflects rearrangements captured by tIC1, (i.e., IC distance changes between TM3/7 and TM7/11), with minor contributions from the IC TM2/11 distance. Together, these trends indicate that the slow collective modes of MFSD2A involve both IC and EC motions spanning multiple TMs, consistent with global conformational rearrangements.

Projection of the trajectories onto the tIC1-tIC2 and tIC1-tIC3 2D spaces (**Figures 7a-b**) reveals high-population basins corresponding to distinct metastable states, consistent with the expected descriptor ranges for each canonical state (**Supplementary Figure 1**): OFS, tIC1 ≤ 9 and tIC2 ≤-5; OcS, tIC1 ∈ [9, 10], tIC2 ∈ [-7,-6], and tIC3 ∈ [14, 16]; mixed state, tIC1 ∈ [10, 12], tIC2 ∈ [-7,-3], and tIC3 ∈ [12, 16], uncertainties are shown in **Supplementary Figure 5**. Traversing the tIC1-tIC2 space from left to right is associated with a progressive increase in the IC TM3/7 and TM7/11 distances (**Figure 7d**). Moving along the tIC2 from top to bottom reflects an increase in the EC TM5/8, TM1/7, and TM2/11 distances. Lastly, traversing tIC1-tIC3 space diagonally from upper left to lower bottom reflects mostly an increase in the IC TM7/11 and TM3/7 distances.

**Figure 7.**
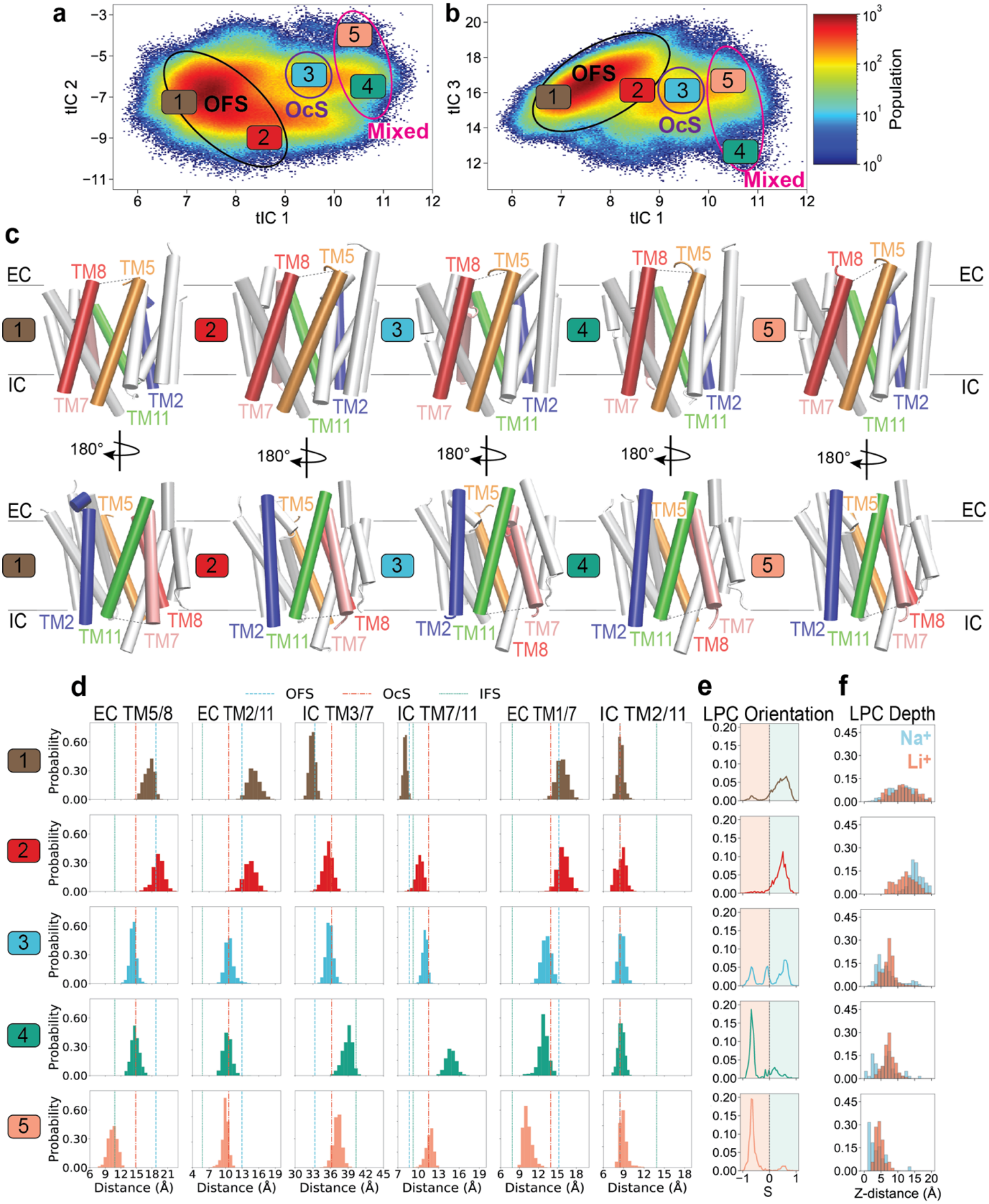
Substrate binding facilitates occlusion of MFSD2A. (a-b) Projection of the full simulation ensemble onto the first three tICA components. Each point represents a trajectory frame, colored by probability density (red = higher density). Distinct basins corresponding to OFS (1-2), OcS (3), and mixed (4-5) states are identified in the **(a)** tIC1–tIC2 and **(b)** tIC1–tIC3 projections. **(c)** structural representations of the microstates using same color scheme as previous. **(d)** Distributions of key interhelical distances (EC TM5/8, EC TM2/11, IC TM3/7, IC TM7/11, EC TM1/7) for microstates 1-5. Dashed lines indicate the reference distances (see **Supplementary** Figure 1) for OFS (cyan), OcS (red) and IFS (green). **(e)** LPC Tail orientation for the microstates, as described in Figure 6; **(f)** LPC cavity penetration using z-distance as described in Figure 2.

To test how the OFS and OcS states are populated under different ion and LPC binding conditions, we projected three separate sets of MD trajectory frames onto the tIC space, representing: (i) the apo conformations (**Supplementary Figure 6a-b**); (ii) ion-only bound conformations (**Supplementary Figure 6c-d**); and (iii) ion-substrate bound conformations (**Supplementary Figure 6e-f**). Under the apo and ion-only bound conditions, MFSD2A predominantly sampled the tIC region representing OFS, with limited sampling of the OcS basin (**Supplementary Figure 6a-d**). In contrast, simultaneous binding of LPC and an ion at the E312 site facilitated the sampling of the tIC space representing OcS (**Supplementary Figure 6e-f**). These results imply that OcS in MFSD2A is facilitated by simultaneous LPC and ion binding at E312, whereas ion binding alone (either Na^+^ or Li^+^) stabilizes the transporter in OFS. These trends are consistent with the proposed canonical mechanism of Na^+^-driven secondary active transport, in which coordinated Na^+^ and substrate binding at the central binding site are required to drive protein occlusion.

### Identified Structural Intermediates in MFSD2A Relate to LPC IC Translocation

Intriguingly, the tICA analysis identifies a region, defined by tIC1∼[10;12], tIC2 ∼[-7;-3], and tIC3 ∼[12;16] (**Figures 7a-b**), distinct from the canonical OFS, OcS, or IFS assignments. Instead, MFSD2A conformations in these microstates display structural features (**Figure 7c**) that combine characteristics of the OcS and IFS. We therefore refer to these conformations as “mixed states”. Structural analysis of the representative microstates from this region, Microstates 4 (ms4) and 5 (ms5) (**Figure 7**), reveals that these mixed states fall into two distinct conformations. Ms4 exhibits pronounced outward movement of TM7 on the IC side, expanding the IC TM3/7 and TM7/11 distances to IFS-like values, while its other structural features remain OcS-like (**Supplementary Figure 1**). Ms5, by contrast, exhibits a decrease in the EC TM5/8 and TM1/7 distances to IFS-like values, while its other distance markers remain OcS-like (**Supplementary Figure 1**).

These mixed states are reached in a sustained manner in 7 trajectories (4 from the Li^+^ and 3 from the Na^+^ trajectory sets) across the full ensemble of 912 trajectories and are transiently visited (<3.8% of trajectory) in an additional 27 Li^+^ trajectories and 22 Na^+^ trajectories. In these 7 trajectories, frequent transitions between OcS, ms4 and ms5 are observed (**Supplementary Figure 7**). The time-evolution of trajectories that reach ms5 showed temporal correlation between the shortening of the EC TM1/7 and TM5/8 distances, while in the trajectory that reached ms4 we observed concomitant increase in the IC TM3/7 and TM7/11 distances (**Supplementary Figure 8-9**). We reasoned that these concerted helical rearrangements could be related to dynamic changes in the tail orientation of the LPC bound at E312, i.e., switch from S>0 to S<0 (**Figure 6**). To test this, we examined the histograms of the S across the microstates (**Figure 7e**) and followed time-evolution of S in the trajectories that visited ms4 and ms5.

From the histograms, we found that S>0 orientations are predominantly enriched in OFS (Microstates 1 and 2), while ms4 and ms5 preferentially sample S<0. In the OcS (Microstate 3), the S displays intermediate behavior, with relatively equal sampling of S>0 and S<0 conformations. The analysis of the time-traces of S (**Supplementary Figure 8-9**) reveals that in the initial stages of the trajectories that reach the mixed states the LPC tail is in S>0 orientation (as the headgroup is engaged in ion-mediated interactions with E312, **Figure 6c**) but transitions to S<0 orientation as the above-described helical rearrangements occur.

Once the tail orientation shifts, LPC behavior at E312 diverges between the NaCl and LiCl systems. While in LiCl, LPC remains bound at E312 via Li^+^-mediated interactions, in NaCl simulations both LPC headgroup and Na^+^ unbind from E312 (**Supplementary Figure 8-9**). We hypothesized that this unbinding event may be associated with LPC translocation towards the IC side. To test this, we quantified LPC insertion (z-directional) depth across the microstates and examined the depth distributions separately in the NaCl and LiCl systems. As can be seen in **Figure 7f**, in the NaCl system, when the protein enters the mixed state, the LPC headgroup shifts towards the IC side, sampling z-levels near the F399 Cα atom. However, in the LiCl system, the LPC headgroup remains more centrally located as it continues to interact with E312. Together, these results suggest that under NaCl conditions, the S>0 to S<0 switch is related to the protein transition from OcS to the mixed state, a conformation structurally intermediate between OcS and IFS, and concomitant LPC translocation towards the IC side. In the LiCl system, the same orientation switch again leads to mixed state formation but does not facilitate IC LPC translocation. Rather, LPC remains engaged in Li^+^-mediated interactions with E312 in the S<0 conformation, preventing its forward translocation toward the IC side.

### The Identified Structural Intermediates Lie on the Energetically Most Favorable Pathway Connecting OcS and IFS

As described above, of the 912 unbiased simulations, only 7 left the OcS to reach ms4 and ms5, and none proceeded towards the IFS. Unbiased sampling therefore could not establish whether ms4 and ms5 are indeed intermediates on the OcS→IFS pathway. To address this, we used LDA-WTMetaD, which samples the full conformational landscape between OFS, OcS and IFS, enabling determination of the minimum free energy pathways.

In LDA-WTMetaD, biased WTMetaD sampling of the conformational dynamics of the system is driven by CVs representing LD eigenvectors^27–30^. Thus, to set up LDA-WTMetaD^31^, we first carried out LDA on the MD trajectory frames representing five structural classes: OFS, OcS, IFS, ms4 and ms5, and used as input features the same 8 distances as in tICA (see Methods, **Supplementary Figure 1**). As shown in **Figure 8a**, the 5 classes are clearly separated on the LD space. As expected, the projection of the ensemble MD trajectories onto this space only covered the region comprising OFS, OcS, and ms4-ms5 (**Figure 8b**). To select walkers for LDA-WTMetaD, we first performed targeted MD (TMD) simulations in which MFSD2A, bound to LPC and Na^+^ at E312, was driven from the OcS to IFS (see Methods). Through a multi-stage protocol which involved relaxation of the TMD intermediates with unbiased MD and path collective variable analysis (**Supplementary Figures 10, 11** and **12a-f**), we then selected 10 seeds that served as initial walkers for LDA-WTMetaD (see Methods, **Supplementary Text**). **Figure 8c** shows starting positions of these walkers on the LD space, and **Supplementary Figure 12g** details the walkers’ initial ion and LPC binding conditions.

**Figure 8.**
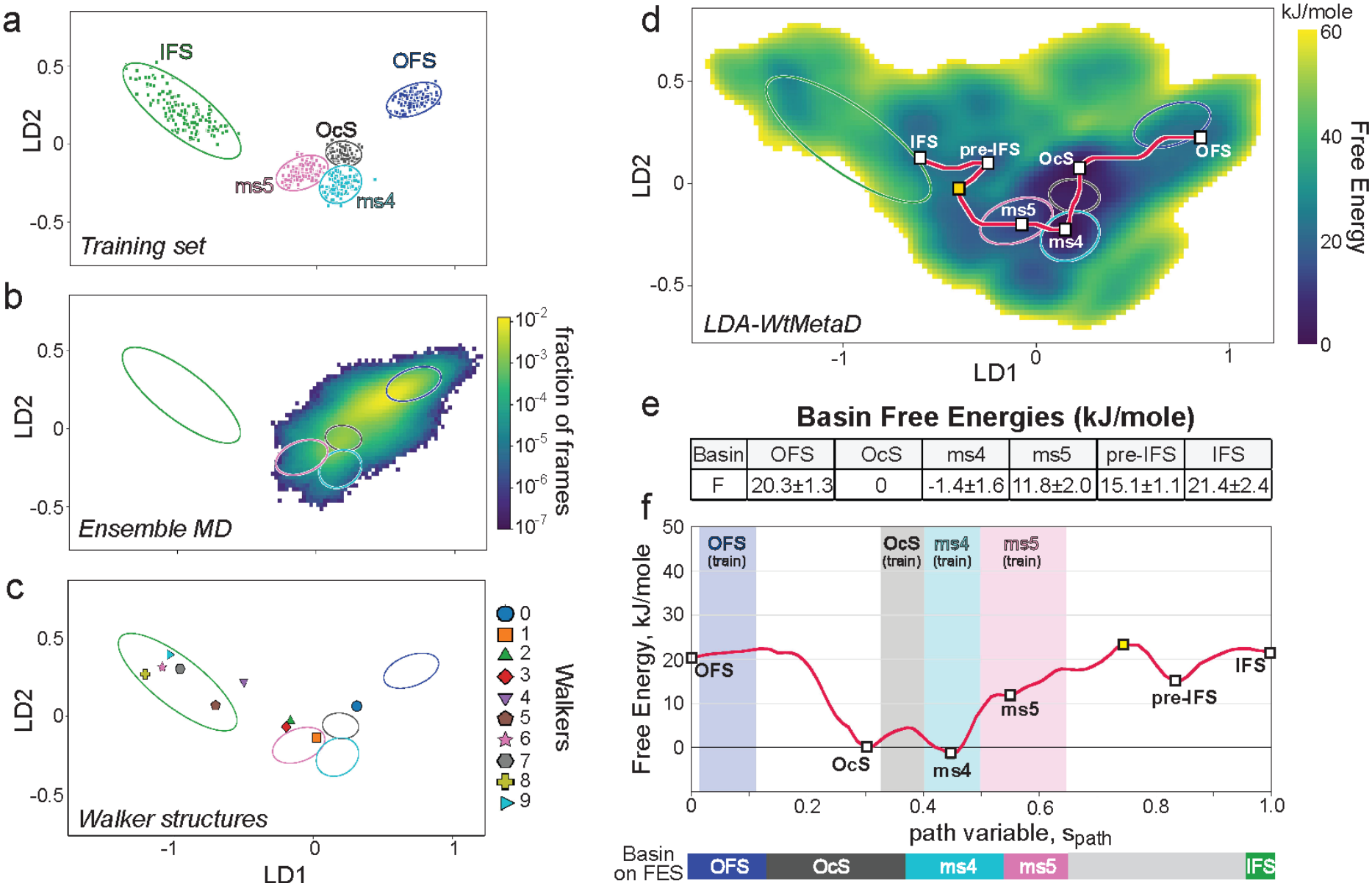
LD space and FES on this space from LDA-WTMetaD. **(a)** Projection of the training set onto the LD space illustrating good separation between the OFS, OcS, ms4, ms5, and IFS classes. Mahalanobis ellipses enclose 95% of the data in the respective classes (see Methods). **(b)** Projection of the ensemble MD simulation trajectories onto the LD space. The color-coding is according to the population. (**c**) Projection of the initial walker structures onto the LD space. (**d**) The most probable OFS→IFS route (Route 1, red) on the FES (colored according to the F value relative to the OcS basin). Squares mark basins (white) and the highest barrier (yellow). (**e**) Values of F along Route 1 from panel d for the different basins on the FES. The errors represent SDs (see Methods). (**f**) F (relative to the OcS basin) against the path variable along Route 1 from panel d. Shaded bands: stretches of the route inside the 95% ellipse of the indicated training states. The bar below shows the FES basin each point belongs to.

During LDA-WTMetaD, the conformational sampling of the system expanded significantly compared to that in the ensemble MD and covered the IFS part of the LD space (**Supplementary Figure 13a-b**). The resulting free energy surface (FES) revealed several major energy basins in the regions of the space representing OFS, IFS, OcS, ms4 and ms5 (**Figure 8d**; see also **Supplementary Text** and **Supplementary Figures 13c** and **14** for LDA-WTMetaD convergence analyses). The OcS and ms4 basins are the two lowest minima (within the uncertainty, **Figure 8d-e**). The ms5, OFS, and IFS basins lie 11.8 kJ/mole, 20.3 kJ/mole, and 21.4 kJ/mole higher, respectively, compared to the OcS basin. The preference for the OcS over the OFS and IFS may reflect the conditions sampled during the LDA-WTMetaD. LPC position and Na⁺ occupancy are not biased and relax slowly on the 300-ns per-walker sampling time scale, so the protein remained LPC-bound in the central cavity, with E312 largely unoccupied by Na⁺ and no Na⁺ at D92 (**Supplementary Figure 15**). Consistent with this, our unbiased MD showed that LPC binding increases sampling of the OcS relative to the OFS (**Supplementary Figure 6**), whereas IFS stability has been linked to Na⁺-D92 interactions and repositioning of LPC past F399 towards the IC gates^2^. Neither was established here: Na⁺ contacted D92 in <2% of frames of a single walker, and the LPC phosphate passed F399 only in walkers on the IFS side, and only marginally (by 0–2.7 Å, median 0.3 Å; < 1% of all frames).

To quantitatively examine pathways connecting OFS and IFS and identify energy barriers along them, we next performed minimum free energy pathway (MFEP) analysis on the FES (see **Methods**). The analysis identified two OFS→IFS routes, both of them passing through the OcS basin (**Figure 8d and 8f**; **Supplementary Figure 16a-b**). The saddle point between OFS→OcS costs 22.4 kJ/mole above the OcS basin, but only 2.1 kJ/mole above the OFS basin, making OFS a shallow, high-lying basin that drains into OcS. From the OcS, Route 1 then continues towards IFS passing through ms4, ms5, and an additional intermediate, termed pre-IFS (**Figure 8d-f**), not sampled in the unbiased MD. The OcS and ms4 are separated by a low 4.5 kJ/mole energy barrier, while the local barriers along ms4→ms5, ms5→pre-IFS, and pre-IFS→IFS are at 13.4 kJ/mole, 11.6 kJ/mole, and 7.3 kJ/mole, respectively. The ms5→pre-IFS saddle is the highest point on the route (23.4 kJ/mole above OcS).

Along OFS→ms5 part of the pathway, the orientation of LPC bound at E312 followed the trend seen in unbiased MD (**Supplementary Figure 17**): mean S decreased from OFS (0.65) and OcS (0.57) to ms4 (0.41) and ms5 (0.24), and the fraction of frames with S< 0 increased from ∼1% to 12% and 32%, respectively. Beyond ms5, the trend was not monotonic. In pre-IFS S was positive, but in the IFS S< 0 population re-appeared.

Along Route 2 (**Supplementary Figure 16a-b**), the system from OcS directly transitioned to pre-IFS, bypassing ms4 and ms5, and then continued, as in Route 1, to IFS. The energy barrier to OcS→pre-IFS transition along Route 2 is 26.9 kJ/mole. Overall, Route 1 is the dominant pathway carrying 0.77 weight compared to 0.23 for Route 2 (**Methods**). Route 1 was also the only pathway all of whose saddle points were crossed multiple times in both directions, while Route 2 saddle point was never crossed (**Supplementary Figure 16c**). Importantly, as detailed in **Supplementary Figure 7c-e**, Route 1 is closely followed (76-95% of time) in 5/7 of the unbiased MD trajectories that showed transitions between OcS, ms4, and ms5. The remaining 2/7 trajectories also maintained strong presence along Route 1 (45% and 56% of the time), while also exploring Route 2 (41% and 25%, respectively). These results suggest that the unbiased simulations track Route 1 much more closely than Route 2.

### Structural Changes in MFSD2A During the OFS→IFS Transition

To establish a structural context for the Route 1 pathway, we examined how the eight distances underlying the LDA and the functional IC gates (M182/F399/W403), linking TM5/10, change along this route (**Supplementary Figures 18-19**). The analysis revealed that along the pathway, the EC side closes in two stages (OFS→OcS and ms4→ms5), while the TM7/11 IC gap transiently widens (OcS→ms4). The IC gates open last. The rate-limiting step is the passage from ms5 to the pre-IFS basin (**Figure 8f**), and it coincides with the opening of the IC gates (**Supplementary Figure 19**). From OFS to ms5, M182 is packed between F399 and W403, and the gate gradually loosens: the M182-W403 distance increases from 6.0 to 7.5Å. At the saddle, M182 switches partner. It moves away from W403 (9.6Å) and packs against Q348 on TM8 (M182–Q348 distance 9.6Å in OcS, 5.4Å at the saddle). Meanwhile, W403 remains packed against F428 on TM11 (4.0–4.7Å throughout). In the IFS (sampled by one walker), concomitant with TM5/8 separation, the M182-Q348 contact also breaks (9.5Å), and F399 and W403 move apart (10Å), leaving the gate fully open. The saddle thus likely marks the point at which the closed EC side must be accommodated while the IC gates open. After the saddle, the IC vestibule widens (TM5–TM8 and TM2–TM11 separation) towards the IFS. These mechanistic steps are schematically summarized in **Figure 9**.

**Figure 9.**
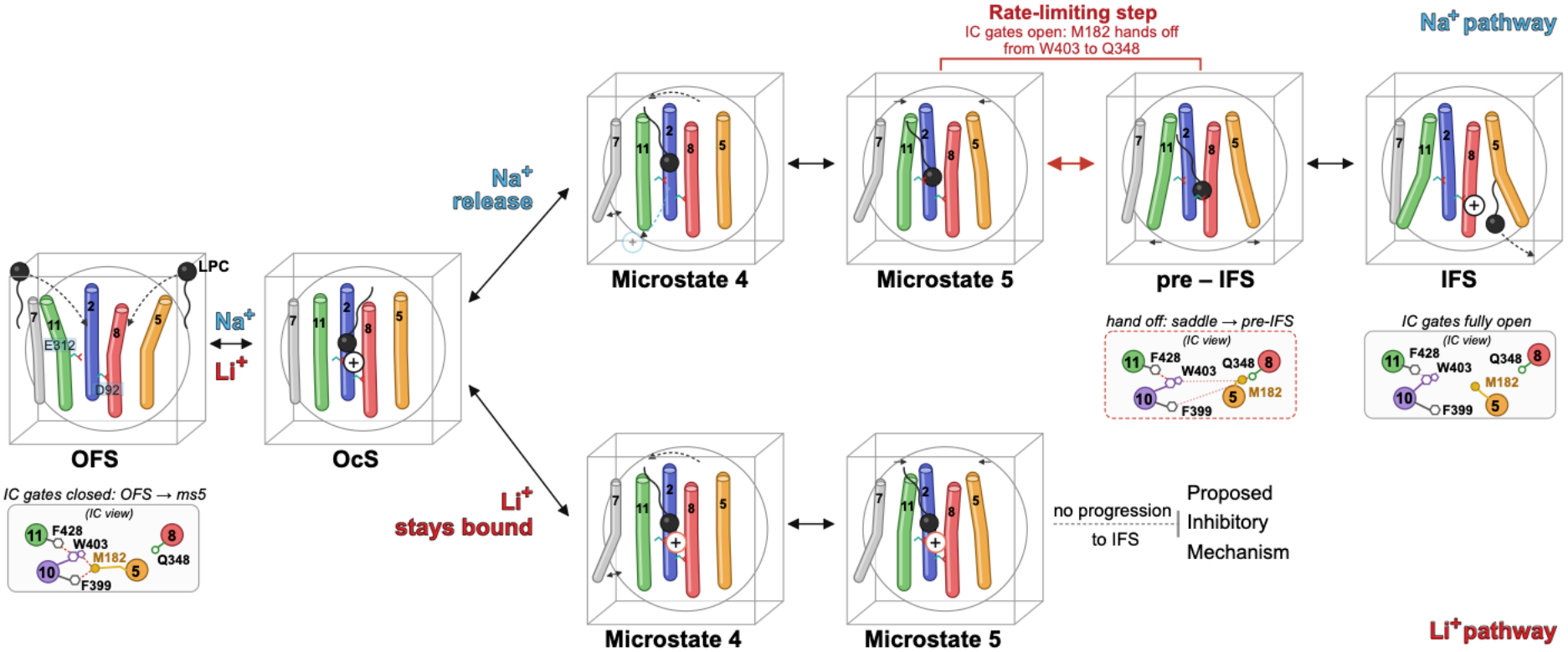
**Proposed sequence of Na^+^-dependent conformational transitions in MFSD2A along the OFS**→**IFS transition pathway and proposed inhibitory effect of Li**⁺ **on the pathway.** Schematic representation of MFSD2A conformational states and ion and LPC translocation in the NaCl and LiCl systems. Cylinders represent transmembrane helices (labeled and colored), black sphere with connected line denotes LPC headgroup and acyl chain, and “+” circle indicates bound ions. Residues D92 and E312 are highlighted as key ion sites. The insets show the IC views of the functionally critical IC gates (M182/F399/W403) and juxtaposed residue Q348 at different stages of the transition. *Top row (Na*⁺ *pathway).* From the OFS, LPC enters the central cavity via the TM5/8 and TM2/11 lateral portals and the transporter occludes when the LPC headgroup engages in Na^+^-mediated interactions with E312 (OcS). Na⁺ release from E312 is proposed to facilitate the following steps: opening of the IC TM7–TM11 gap (ms4), and closure of the EC side (ms5). Concomitantly, LPC tail switches its orientation, and the lipid moves down through the cavity positioning itself near the IC gates. During OFS→OcS→ms4→ms5 transitions the IC gates remain closed. The rate-limiting step along the pathway (red bracket) is the opening of the IC gates between ms5 and the pre-IFS (see the insets). This facilitates widening of the IC vestibule as the transporter reaches the IFS. Na⁺ binding at D92 in the IFS is proposed to trigger LPC release into the cytoplasm, to complete the transport process^2^. *Bottom row (Li*⁺ *pathway, proposed inhibitory mechanism).* With Li⁺ in place of Na⁺, the cation is proposed to remain bound at E312 in ms4 and ms5, preventing both downward movement of LPC and progression of the transporter towards the IFS.

## DISCUSSION

The key unresolved question related to MFSD2A functional mechanisms that this work set out to address was how Na^+^ might drive the OcS→IFS transition in MFSD2A to enable substrate translocation to the IC side. Our unbiased MD simulations identified candidate intermediates along this pathway, emerging from a conformational shift in OcS during which the substrate engaged with its headgroup in Na^+^-bridged interactions with E312 undergoes a switch in its hydrocarbon tail coordination from TM1/8 to TM7/8. This is accompanied by protein transitioning from OcS to conformations with mixed IFS-like and OcS-like structural features, i.e., potential intermediates along OcS→IFS pathway. Concomitant to these dynamic rearrangements, Na^+^ unbinds from E312 and the substrate starts descent towards the IC side. Thus, the tail switch may represent a key initial step towards the OcS→IFS transition (**Figure 9: Supplementary Movie 1**).

Due to limited unbiased sampling, we did not observe the system progressing from the intermediates to IFS. To address this, we used enhanced sampling LDA-WTMetaD simulations to explore the full conformational landscape between OFS, OcS and IFS and build the FES. The two intermediates identified from unbiased MD lie on the energetically most favorable OcS→IFS transition pathway (**Figure 9**, Na^+^ pathway). During the LDA-WTMetaD, MFSD2A remained largely Na^+^-free but LPC-bound. Under these conditions, OcS and ms4 are isoenergetic basins while ms5 is the first uphill step towards the IFS. Importantly, the OcS→ms4→ms5 stage of the pathway is closely tracked by the unbiased MD trajectories in which transitions between these 3 states were observed. Moreover, this stage of the pathway on the FES is followed by the rate-limiting saddle point associated with the breaking of the IC functional gates in the transporter while EC vestibule is closed. After the saddle, the IC vestibule widens towards the IFS. Together, these simulations present a detailed, quantitative description of the transport-related dynamics in MFSD2A, suggesting mechanistic steps along the OcS→IFS pathway that follow Na^+^ release from E312. Full LPC translocation and IC release were not observed, likely reflecting the largely absent Na^+^-D92 interactions hypothesized to stabilize LPC-releasing state^2^.

Our unbiased MD also revealed that when the substrate at E312 was coordinated by Li^+^, the cation known to inhibit MFSD2A-mediated transport, the tail orientation switch still occurred and the protein transitioned between OcS, ms4, and ms5. However, in this case, the substrate remained engaged in prolonged Li^+^-coordinated interactions with E312, which limited its IC progression (**Supplementary Movie 2**). Taken together, we propose that Li^+^ inhibits MFSD2A-mediated transport by trapping the substrate at E312, impeding both its IC translocation and the protein progression from ms5 toward the IFS (**Figure 9**, Li^+^ pathway). Thus, we hypothesize that MFSD2A conformational sampling under Li^+^ and Na^+^ would be different. Consistent with this, our thermal shift assays on purified MFSD2A showed that increasing LPC concentration progressively destabilized the protein (more negative ΔT_m_) in the presence of Na⁺, but to a markedly smaller extent in the presence of Li⁺ (**Supplementary Figure 20**), supporting the hypothesis that MFSD2A samples distinct conformational states under Na⁺ versus Li⁺.

To test our computational predictions regarding differential binding propensities for Na^+^ and Li^+^, SPA was performed. LPC binding to MFSD2A is virtually indistinguishable regardless of the cation, Na^+^ or Li^+^, reflecting that either cation supports LPC binding to the transporter. However, the ∼5-fold higher apparent affinity of MFSD2A for Li^+^ over Na^+^, reflects the greater binding affinity with which Li^+^ is held in the cation binding site(s). Differentiating binding effects of Na^+^ and Li^+^ at the two ion binding sites (D92, E312) with SPA was unsuccessful as MFSD2A variants with D92 and/or E312 replaced with Ala showed negligible Na^+^ binding, precluding robust determinations of the mutants’ apparent affinities for the ions. However, from our computations we propose that the differential binding phenotypes of Na^+^ and Li^+^ towards the WT MFSD2A measured in SPA originate from the E312 site. The balanced interplay of the cation binding partners with Na^+^ at the E312 site appears to allow Na^+^ association with as well as its dissociation from this site required for the conformational changes associated with LPC translocation across MFSD2A. Li^+^ binds with higher affinity to MFSD2A, and likely due to its reduced dissociation from the E312 site blunts the conformational changes associated with substrate transport. Consistent with this, our flippase assays show that Li^+^ diminishes MFSD2A activity.

Li⁺’s ability to inhibit MFSD2A^1^ while still supporting substrate binding and occlusion may have clinical relevance. Our findings suggest that rather than blocking substrate binding, Li^+^ inhibits transport by trapping MFSD2A in structural intermediates, a mechanism distinct from simple competitive inhibition that may extend more broadly to how cations with distinct coordination chemistries modulate Na⁺-coupled transport. Given lithium’s clinical use for bipolar disorder^42,43^, understanding how Li⁺ perturbs Na⁺-dependent transporters at the molecular level could explain the mechanisms behind its off-target effects and guide interventions to mitigate them. Li^+^ also affects BBB physiology through other pathways, including MFSD2A-related Wnt/β-catenin signaling^44–46^ and our molecular level findings have not been integrated into broader cellular mechanisms. This will be an important future direction for interpreting Li^+^ effects on MFSD2A in a more complete physiological context.

Several other limitations and open questions remain. The simulations here were performed in a POPC/LPC membrane to facilitate comparison with our previous computational work. How physiologically relevant lipids (e.g., cholesterol, sphingomyelin, anionic phosphoinositides) modulate MFSD2A functional mechanisms and Li⁺ sensitivity remains unexplored.

Lastly, our structural insights related to the identified intermediate states in MFSD2A will require experimental validation. To this end, we note that our identified specific EC and IC distance markers distinguishing the intermediate conformations from the canonical OFS, OcS, and IFS should provide guidance for such structural experiments. For example, the computationally predicted distance changes between the states along the transport cycle could help in the design of optimal labeling strategies and in the interpretation of the results in future spectroscopic experiments such as DEER^47^ or smFRET^48^ that would probe state-to-state transitions in MFSD2A under different conditions (i.e., Na^+^ vs Li^+^, in the presence or absence of substrate). These experimental techniques have been shown to provide rigorous validation for computationally derived functional dynamics in various transporter systems.

## METHODS

### Protein Constructs and System Setup

All the atomistic systems described in this work are based on the MD simulation trajectories published earlier^22^. Briefly, the transmembrane (TM) region of *Gallus gallus* MFSD2A (ggMFSD2A) in the outward-facing state (OFS) was a homology model built on the cryo-EM structure of apo *Mus musculus* MFSD2A (mmMFSD2A; PDB: 7N98), which shares 74% sequence identity with ggMFSD2A. The N- and C-terminal domains were modelled using MODELLER v9.3^49^ (for details^2^). The full-length model was embedded in a heterogeneous lipid bilayer composed of 484 POPC and 15 LPC-18:1 lipids with the latter placed in the extracellular (EC) leaflet. The proteo-membrane complex was embedded in a solution box containing 0.15 M NaCl (Table 1). Selected frames from the prior trajectories initiated from this construct served as the starting structures for the NaCl simulations described in this work. To generate the starting structures for the LiCl systems, all Na^+^ ions in each of the selected frames were replaced with Li^+^ using VMD 1.9.4^50^, yielding identical protein and lipid configurations for both ionic conditions, thus enabling direct comparison of Na⁺ and Li⁺ effects on the protein conformational dynamics and the LPC behaviors.

**Table 1:**
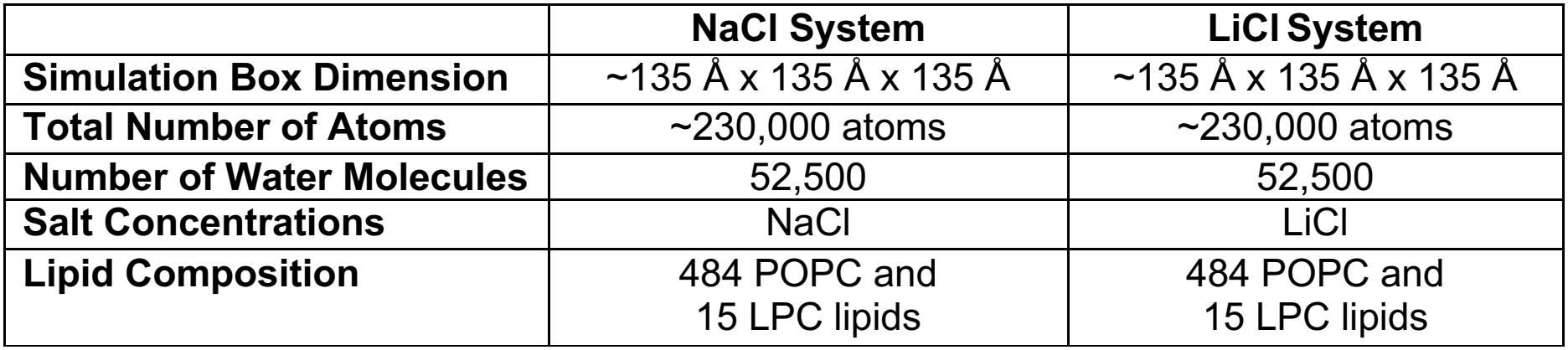
Summary of System Setup for MD Simulations.

### Selection of Initial Structures

Our previously published OFS MD trajectories^22^, from which the systems described in Table 1 were derived, captured LPC penetration into the transporter’s central cavity via TM2/11 and TM5/8 lateral portals, and rare OFS→OcS transitions associated with LPC and Na^+^ co-binding at E312. With the goal of enhancing sampling of these events and potentially probing conformational transitions from OcS towards IFS, from the earlier trajectories we selected structures spanning a range of LPC insertion depths, insertion pathways, protein conformations, and ion occupancies.

Substrate insertion depth was quantified as the z-distance between the phosphorus atom of the LPC headgroup and the Cα atom of residue F399, which served as a reference point approximately separating along z axis the central cavity from the IC vestibule (**Figure 2a-b**). The z-axis was discretized into twenty 1Å bins spanning LPC positions from the central cavity toward the EC vestibule (**Figure 2c**). Starting structures were selected based on the following criteria: (i) LPC insertion depth along the z-axis; (ii) insertion pathway, defined by whether the penetration occurred through the TM2/11 portal, the TM5/8 portal, or simultaneously through both portals; (iii) protein structural diversity, assessed by RMSD clustering of the twelve TM helices (residues 39–68, 75–101, 110–129, 137–167, 171–202, 233–263, 292–318, 328–353, 358–374, 382–416, 424–450, and 465–491) using the *gmx cluster* tool in GROMACS^51^. These criteria led to the spectrum of structures with distinct ion occupancies at the two binding sites, E312 and D92.

Following this procedure, one representative structure per insertion pathway was selected for each z-bin, yielding a total of 57 distinct starting conformations (for the lowest z-bin, z=0, no structures satisfied the selection criteria). The LPC and ion occupancy statistics in the selected structures are shown in **Figure 3a**. Structural characterization of the selected starting conformations, including RMSDs relative to the OFS, OcS and IFS structures, is provided in **Supplementary Table 1**.

### Molecular Dynamics Simulation Protocol

Prior to production MD simulations, the 57 LiCl constructs were first energy minimized (5,000 steps at 100 kJ/mole) using OpenMM 7.4.^52^ The NaCl constructs, because they were taken directly from the already simulated trajectories, were not subjected to this minimization step.

To initiate production simulations, atomic velocities for all the 57 NaCl and 57 LiCl starting structures were reinitialized and large-scale ensemble MD simulations were performed. Each of the 57 starting structures per ionic condition was simulated in eight independent replicates, yielding 456 trajectories for the NaCl and an equivalent number for the LiCl system. Individual trajectories were simulated for 1.023 μs, resulting in a cumulative sampling of ∼466 μs per ionic condition and ∼932 μs overall.

The MD simulations were performed with OpenMM 7.4.^52^, using the CHARMM36m^53^ force field for proteins and lipids, TIP3P water model, and the latest CHARMM36 ion parameters which include nonbonded fix (NBFIX) parameters^54^ for Na^+^ and Li^+^, as previously done for analogous ion coordination studies^55,56^. The simulations were performed at 310 K and 1.01325 bar under isothermal-isobaric (NPT) ensemble conditions using semi-isotropic pressure coupling, and with 4 fs integration time step (using hydrogen mass repartitioning). Particle Mesh Ewald (PME)^57–59^ method was implemented for electrostatic interactions. MonteCarloMembraneBarostat and Langevin thermostats were used to maintain constant pressure and temperature, respectively. Additional parameters for these runs included: ‘‘friction’’ set to 1.0/ps, ‘‘EwaldErrorTolerance’’ 0.0005, ‘‘rigidwater’’ True, and ‘‘ConstraintTolerance’’ 0.000001. The van der Waals interactions were calculated applying a cutoff distance of 12 Å and switching the potential from 10 Å. Trajectories were constructed by concatenating the sub-job segments for each replicate and wrapped with the system centered on the protein. For all standard MD data analyses and visualization, VMD1.9.4^50^ was used. For the structural metrics reported in **Figure 7**, the summary statistic of interest (peak location, estimated via kernel density estimation, or mean) was recalculated for each bootstrap resampling of whole trajectories (2,000 iterations; 95% CI from the 2.5th-97.5th percentiles).

### Definition of Ion and Substrate Binding States

An ion (either Na^+^ or Li^+^) was considered bound to E312 or D92 if it was within 3.5 Å of any non-backbone heavy atom of the respective residue. LPC was considered bound to E312 or D92 if its phosphorus atom was within 7 Å of the same atom. The identity of each LPC molecule was tracked individually throughout the trajectories, which allowed us to distinguish continued engagement of the same molecule from replacement by a different LPC. Frames satisfying neither criterion were classified as unoccupied. These thresholds were applied to categorize 16 discrete microstates representing all possible combinations of ion and LPC substrate occupancy at E312 and D92 (**Supplementary Table 2**). Uncertainties for the reported occupancy percentages (**Figure 3**) were estimated by bootstrap resampling of whole trajectories (1,000 bootstrap iterations; 95% CI from the 2.5th-97.5th percentiles).

### Markov State Modeling

Markov State Models (MSMs)^36–38^ were constructed on the 16 binding configuration microstates (**Supplementary Table 2**) to quantify transition kinetics between ion and LPC occupancy states. Trajectory frames from all simulations were assigned to microstates based on the criteria above, and transitions were counted at a fixed lag time, yielding a Transition Count Matrix (TCM). The TCM was then normalized by maximum likelihood estimator to obtain a Transition Probability Matrix (TPM). To ensure that the behavior is Markovian, multiple TPMs were constructed for different lag times, and the relaxation timescales of the system were extracted by using the relation:

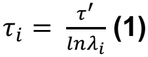

where *τ*′ is the lag-time, λ_i_ is the *i*^th^ eigenvalue of the TPM and *τ_i_* is the implied timescale corresponding to the *i*^th^ relaxation mode of the system. The Markovian behavior of TPM was checked by verifying that *τ_i_* is independent of *τ*′. Based on the Implied Timescale plot (**Supplementary Figure 3**) we tested two lag-times to build MSMs, 32 ns and 120 ns. The resulting TPMs for both NaCl and LiCl systems showed similar trends for the two lag times (see **Supplementary Tables 3-4**). Hence, we used a lag time of 32 ns for subsequent analysis (**Supplementary Figure 2**).

### Transition Path Theory (TPT) Analysis

TPT^37,39,40^ was applied to the TPMs to quantify the most probable transition pathways between the ion and substrate binding microstates. TPT constructs a flux matrix that quantifies the net probability flow between states, enabling extraction of dominant pathways and their relative contributions to the overall kinetics. For each ionic condition, a flux matrix **J** was computed from the MSM, where each element J*ᵢⱼ* is defined as:

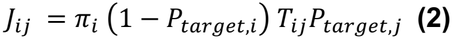

Here, π*ᵢ* is the equilibrium population of state *i*, T*ᵢⱼ* is the transition probability from state *i* to state *j*, and P*target,i* is the forward committor probability for state *i*, the probability that the system, starting from state *i*, will next reach the defined target state before returning to the defined original state. P*target,i* takes values between 0 and 1, where values close to 1 indicate states that are kinetically close to the target. In this work, source and target states were defined based on LPC and ion occupancy at E312 and D92 (**Supplementary Table 2**), as described in the Results.

The dominant transition pathways were then extracted from **J** using the MSMBuilder^60^, which identifies the highest-flux pathway through the flux matrix, i.e., the pathway carrying the greatest net probability flow from source to target. After the top pathway is identified, its flux is subtracted from **J** and the algorithm is repeated to find the next highest-flux pathway. This iterative procedure continues until a sufficient fraction of total flux is captured. Transition probabilities were normalized to fractional fluxes to enable direct comparison between NaCl and LiCl systems. Self-transitions were excluded from pathway analysis, as persistent residence within a single binding state, particularly prolonged LPC–Li⁺ co-binding at E312, was characterized separately through residence time analysis. Uncertainty in the transition probabilities shown in **Figure 4** was estimated by trajectory-level bootstrap resampling (1,000 iterations) with 95% confidence intervals taken as the 2.5^th^-97.5^th^ percentile of resampled.

### Quantification of LPC Binding Modes

LPC tail orientation in the E312-bound configuration was quantified using a signed orientation metric S relative to a reference plane *R* defined by the Cα atoms of F329, E312, and F399, which bisects the protein’s central cavity nearly vertically (**Figures 6a-c**). The plane normal was computed as:

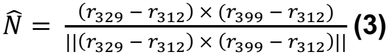

Where r_i_ (i=312, 329, or 399) denotes the radius vector of the Cα atom of the i^th^ residue. For each frame, the radius vector of the terminal carbon atom of the LPC tail *r_LPC_* was obtained and the orientation of the LPC tail relative to the above-defined plane *R* was quantified using the following definition

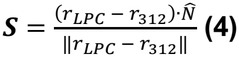

The resulting normalized S corresponds to the cosine of the angle between the LPC tail vector and the plane normal.

### Time-lagged Independent Component Analysis (tICA) of MFSD2A Conformational Dynamics

To characterize the slow conformational dynamics sampled in the simulations, we subjected MD trajectories to a dimensionality reduction procedure using time-lagged independent component analysis tICA)^35,36^. Briefly, tICA identifies the slowest collective motions in MD trajectories by solving a generalized eigenvalue problem involving two covariance matrices: the instantaneous covariance matrix:

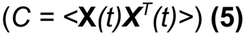

And the time-lagged covariance matrix:

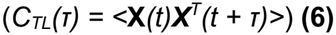

where **X***(t)* is the data vector whose components are values of collective variables at time *t*, *τ* is the chosen lag-time, and *<…>* denotes the time average. The generalized eigenvalue equation is then solved.

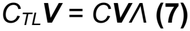

In the above, *Λ* and ***V*** denote the eigenvalue and eigenvector matrices, respectively. The eigenvectors corresponding to the largest eigenvalues define the slowest reaction coordinates. These reaction coordinates depend on the choice of data vector **X** (that is, the choice of collective variables).

### Selection of collective variables

As input features for the data vector **X(t)**, we used pairwise interhelical distances previously identified as optimal classifiers of OFS, OcS, and IFS conformational states of ggMFSD2A through linear discriminant analysis (LDA)-based^41^ and Deep Convolutional Neural Network^22^ machine learning applied to MD trajectories. These distances are: EC and IC distances TM5/8 (V200–F329, S172–T352), TM2/11 (S78–T447, L96–F427), IC distance TM3/7 (I115–A293), IC distance TM7/11 (Y294–F427), EC distance TM1/7 (F61–A316), and EC distance TM6/12 (S234–K471). The distance distributions for each descriptor across OFS, OcS, and IFS states, reproduced from those simulations^41^, are shown in **Supplementary Figure 1**.

The tICA procedure performed on these 8 distance descriptors resulted in the first three tIC eigenvectors capturing ∼70% of the slow conformational variance (**Supplementary Figure 4a–b**). Thus, all the subsequent analysis was performed on the 3D space of the first three tIC vectors.

To assess the uncertainty of the tICA population density (**Supplementary Figure 5)**, we performed a block bootstrap over independent trajectories. For each pair of tICA components, we resampled trajectories with replacement (1,000 iterations) and computed a two-dimensional histogram of the projected frames for each resample using fixed bin edges. The per-bin coefficient of variation across resamples was converted to a percent confidence scale, with values below 50% displayed as 50%, consistent with our other bootstrap-based confidence estimates^41^.

### Microstate Discretization

To evaluate structural features of the tICA-reduced 3D conformational space, we discretized this space into microstates. To find the optimum number of microstates for discretization, we considered a range of microstates, 50, 100, 200, 300, 400, and 500, and evaluated their performance with the Generalized Matrix Rayleigh Quotient (GMRQ)^61^ cross-validation score, as implemented in MSMBuilder^60^ and done in^37^. GMRQ assesses how well the eigenvectors of a training-set TPM diagonalize the TPM of a held-out test set, producing a score where higher values indicate better model performance (i.e., the model captures slow processes that generalize beyond the training data). The MD simulation data was randomly split into training (75%) and test (25%) subsets. For each subset, a TPM was constructed and decomposed into eigenvalues and eigenvectors. The GMRQ algorithm was then used to test how well eigenvectors of the training set diagonalize the TPM of the test set, producing a score defined as:

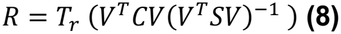

where *Tr* denotes trace of the inner matrix product in which ***V*** contains the first *n* eigenvectors of the training set TPM; ***S*** is the diagonal matrix composed of equilibrium populations of the test set (note that the equilibrium population is the first eigenvector of the TPM); and ***C*** is the inner matrix product of ***S*** and the TPM of the test set (***T***):

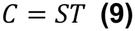

The analysis showed that a model with 200 microstates yielded the optimal GMRQ score (**Supplementary Figure 4c**) and was used for all subsequent analyses.

### Targeted MD (TMD) simulations

TMD simulations^62,63^ were run to drive MFSD2A from the initial OcS to the target IFS. The initial structure was MFSD2A in OcS with LPC18:1 and Na^+^ bound at E312 (centroid of the microstate 3 on the tICA space, **Figure 7** of the main text). The target IFS was a representative frame of the IFS class from our LDA training set (**Supplementary Figure 1**). TMD was performed on a variable representing RMSD of the heavy atoms of TM1-TM12 helices (residue segments 39-68, 75-101, 110-129, 137-167, 171-202, 233-263, 292-318, 328-353, 358-374, 382-416, 424-450, 465-491; 2562 heavy atoms in total). The elastic constant (TMDk) of 200 kcal/mol/Å^2^ was applied to lower RMSD linearly from 4.04 Å to 0 over either t=20ns or t=40ns time interval (**Supplementary Figure 10a-c**)^64^. These runs were carried out in NAMD 2.14^65^ using the same force fields and run parameters as reported throughout this work (see above).

### Linear discriminant analysis (LDA) of MD trajectories

LDA was performed on MD trajectory frames representing 5 structural classes/states: OFS, OcS, IFS, and Microstates 4 and 5 (ms4 and ms5). Each class contained 133 frames. The frames for all but the IFS class were taken from the trajectories comprising the respective microstates on the tICA space. For the IFS class, we randomly selected frames from our previously published IFS training set^22^. The LDA model was trained on the 8 distance features used in tICA (**Supplementary Table 5**) following the harmonic-mean multiclass formulation (MHLDA) as described^22^. The distances were linearly transformed using the MHLDA-derived coefficients to yield the LD1 and LD2 projections (**Supplementary Table 5**). These top LD components capture 97.6% (LD1 81.4%; LD2 16.2%) of the variation in the data.

### LDA-well tempered metadynamics (LDA-WTMetaD) simulations

We used LDA-WTMetaD^27–30^, to combine CVs representing the top two LD eigenvectors (see above and **Figure 8a**) with WTMetaD protocol^31^ to drive enhanced sampling of MFSD2A conformational dynamics. LDA-WTMetaD was initiated from the 10 walkers described in **Supplementary Table 6** (see also **Supplementary Text** for detailed protocol for selecting these walkers from the TMD simulations). The LDA-WTMetaD was performed using Gromacs-2026.3^51^ patched with PLUMED 2.9.0^66,67^. To confine sampling to the region of conformational space consistent with the structural characteristics of five defined classes, half-harmonic upper and lower walls (KAPPA = 5000 kJ/mole/nm^2^, EXP = 2) were applied to each of the 8 input distances from **Supplementary Table 5** individually, with boundaries set according to the range of values observed for each class. Each walker was run for 300ns (a cumulative sampling time of 3 μs), with the walkers sharing a common bias potential in real time (WALKERS_RSTRIDE = 2000). Gaussian hills were deposited along LD1 and LD2 (σ = 0.05, 0.05) every 2000 steps (PACE = 2000; 8ps), with an initial hill height of 3 kJ/mole and a bias factor γ of 10, consistent with a WTMetaD scheme^31,68^.

### Minimum Free Energy Pathway (MFEP) analysis

#### Free energy surface

Free energy, F(LD1, LD2), on the FES was taken from the bias of the multiple-walker WTMetaD^31,69,70^. All Gaussians deposited by the ten walkers were summed on a grid with spacing of 0.025 LD units (σ/2), and F(s) = −[γ/(γ − 1)]·V(s), where V(s) is the total bias, i.e. the sum of all Gaussians deposited by the ten walkers over 0–300 ns ^31,71^. Free energies are given relative to the OcS basin minimum. States were defined as Mahalanobis ellipses^72^ of the LDA training classes in LD space: d^2^ < 5.99 (95%) to decide whether a basin or path point belongs to a state, and d^2^ < 2.30 (68%) for the state cores (d^2^ represents Mahalanobis distance^72^).

#### Basin–saddle network

Every grid point less than 60 kJ/mole above the global minimum was assigned to a local minimum by steepest descent on the 8-connected grid. The saddle between two adjacent basins was taken as the lowest point on their common boundary^73,74^. The start basin was the basin containing the lowest grid point inside the 68% ellipse of the initial state. The end basins were all basins that overlap the 68% core of the final state and have their minimum inside its 99% ellipse (d^2^ < 9.21). A route ends at the first end basin it reaches.

#### Route enumeration and ranking

All simple paths through the basin graph from the start basin to an end basin were enumerated. A path was dropped if two non-consecutive basins on it are directly connected by a saddle no higher than the saddles it uses between them. Basins reachable from the start basin over saddles less than 1 kJ/mole above the start minimum were treated as one reactant superbasin, and routes that differ only inside it were counted once. Routes were ranked by their highest saddle (the route barrier). Each route was drawn on the grid as the minimax path between consecutive basin minima (the minimax path between two basins is defined as the path, of all the possible paths on the FES grid that connect them, whose highest point is lowest).

#### Effective barriers and route weights

Each route was treated as a one-dimensional chain of basins. Its effective barrier was obtained from the mean first-passage time of that chain ^75,76^: 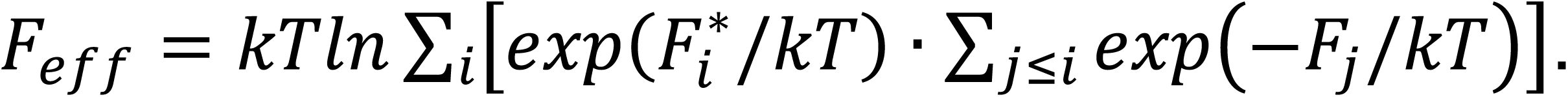 Here *F_i_*\* is the *i^th^* saddle after leaving the reactant superbasin, and the inner sum runs over the minima visited before it, including the whole reactant superbasin. All values are relative to the start minimum. Relative route weights were computed as *exp*(−*F_eff_*/*kT*), normalized over the distinct routes. These weights are approximate, because routes that share segments are not independent channels.

#### Independent path geometry checks

i. *Minimax path:* the grid path between the two end-state minima whose highest point is lowest was found with Dijkstra’s algorithm^77^ on the 8-connected grid (ties broken by path length). It was computed on FES snapshots rebuilt from the hills deposited up to each time, to follow the location and height of the rate-limiting barrier over the run. (ii) *String method:* a zero-temperature string ^78,79^ of 60 images, started from the minimax path and relaxed for 3000 iterations along −∇F (bilinear interpolation of the gridded FES). Equal arc length was restored after each step. The string gives the local MFEP and was used to check route geometry and which state ellipses the path enters. (iii) *Route tests:* the minimax barrier was recomputed with the ms4 and ms5 ellipses excluded from the path to test whether these states are obligatory intermediates. On the final (300ns) FES, all three checks were consistent with the route search. The minimax path and the string followed Route 1 (described in **Figure 8d-f**) through the ms4 and ms5 ellipses and crossed the same rate-limiting saddle region. Excluding both ellipses raised the minimax barrier by only 0.6 kJ/mole, because the path can pass along their edges within the same low-free-energy channel.

#### Uncertainties of basin and saddle free energies

Along each route, the value of a basin was taken as the minimum of F between its two neighboring saddles. The value of a saddle was taken as the maximum of F between the two neighboring basin minima. Both are relative to the OcS basin of the same surface. The same values were read from 16 FES snapshots, rebuilt from the hills deposited up to every 5ns between 225 and 300ns per walker, with the route geometry fixed. Values are reported as the final (300ns) value ± the SD over these snapshots.

#### Convergence

Convergence of the free energy surface was assessed from the free energies of the OFS, ms4, ms5 and IFS relative to the OcS, computed from the populations of the 95% ellipses as a function of simulation time. Two estimates were compared. In the first, the FES was rebuilt from the bias deposited up to each time. In the second, frames sampled after the first 90ns of each walker, when the bias is quasi-static, were reweighted by exp[(V(s,t) − c(t))/kT], where c(t) is the time-dependent bias offset^80^. They were then pooled over walkers and accumulated up to each time. The surface was considered converged when both estimates had flattened and agreed. The rms change of the FES between snapshots 2ns apart was monitored as well, revealing that the rms change fell to 0.29 kJ/mole per 2ns at 300 ns. **Mapping routes onto trajectories and barrier crossings.** Walker frames within 0.05 LD units (the hill width, σ) of a route were projected onto it by arc length s, normalized from 0 to 1, and binned (24 bins; bins with fewer than 20 frames left empty). In each bin we averaged the eight LDA distances, the TM Cα RMSD to the reference states, LPC depth and orientation, and Na⁺ occupancy at E312 and D92, computed with VMD^50^. Barrier crossings were counted per walker and per saddle from the COLVAR files (80ps stride, 0-300ns per walker). Each basin along the route was represented by a core region, a disk around its minimum with radius of min(0.07 LD units, 0.4 × the minimum-to-saddle distance). This keeps each core near the bottom of its basin and the cores of neighboring basins apart. A crossing was counted when a walker last found in the core of one basin passed within 0.05 LD units of the saddle point and next entered the core of the adjacent basin, or the reverse. Excursions toward the saddle that returned to the same basin were therefore not counted^81^. Repeated crossings of the same saddle were counted separately.

### Protein expression, purification, and binding assays

MFSD2A variants were expressed and purified as described^2^. SPA-based binding measurements^32,33^ were performed in assay buffer composed of 10 mM Tris (tris(hydroxymethyl)aminomethane)/MES (2-(N-morpholino)ethanesulfonic acid), pH 7.5, 0.1% (w/v) n-decyl-β,D-maltopyranoside (DDM) and 0.01 % (w/v) cholesterol hemisuccinate (CHS) for 30 min at 23 °C. 250 ng of MFSD2A were immobilized to 125 µg of Copper-His PVT SPA beads (revvity) in 100-µL assays with 3 µM [^22^Na]Cl (at a specific activity of 1,000 Ci/mol, National Isotope Development Center). Data were collected with a Wallac photomultiplier tube MicroBeta^TM^ or with a Hidex Sense Beta Plus 96-well plate reader in SPA mode of Performing the assay in the presence of varying concentrations of NaCl or LiCl (at a range from 0 – 1 mM, note that the contamination of NaCl in the assay buffer was determined with atomic absorption spectroscopy to be 6 µM) in the presence of 25 µM LPC yielded the effective concentration of Na^+^ or Li^+^ to displace 50% of 3 µM ^22^Na^+^ bound to MFSD2A (expressed as *EC_50_*), a constant that is reflective of the apparent difference in competitive potency of Na^+^ or Li^+^ under the applied experimental conditions. 25 µM ^3^H-LPC (100 Ci/mol, American Radiolabeled Chemicals, Inc.) binding was performed in the presence of 1 mM NaCl or LiCl, and the apparent affinity (EC_50_) for LPC binding was determined by isotopic dilutions with non-labeled LPC ranging from 0 – 500 µM. Data (n = 4 independent biological replicates) were fitted to non-linear regression analysis in GraphPad Prism 11, and the reported constants represent the mean ± s.e.m. of the fit.

### Protein reconstitution in proteoliposomes and flippase Assay

Flippase assay was performed as described earlier^24^. In short, 1-palmitoyl-2-oleoyl-sn-glycero-3-phosphocholine (POPC, Avanti) and cholesteryl hemisuccinate (CHS, 20 mol%, Cayman Chemical) were thoroughly mixed in chloroform, dried under N_2_ flow, and rehydrated in 1 mL of 100 mM HEPES (KOH) buffer, pH 7.5. The lipid suspension was incubated in a shaking incubator at 37 °C and 220 rpm for 1.5 h. β-Octyl glucoside (Anatrace) was then added to a final concentration of 1.5%, and the sample was dialyzed overnight at 4 °C using 10-kDa molecular-weight-cutoff (MWCO) Slide-A-Lyzer G3 dialysis cassettes (ThermoFisher Scientific). For protein reconstitution, Triton X-100 was added to a final concentration of 0.11% (w/v) to the liposome suspension and mixed at room temperature for 20 mins. Purified protein (MFSD2A-WT, 50 μg), previously buffer-exchanged [the protein had been exchanged into 20 mM HEPES-KOH buffer (pH 7.5) containing 140 mM KCl and 0.05% dodecyl maltoside through five successive dilution and concentration cycles using a 30-kDa MWCO Amicon centrifugal filter (Merck)], was then added dropwise. The resulting mixture was incubated at room temperature for an additional 30 min. Protein reconstitution and detergent removal were performed by sequential addition of prewashed Bio-Beads (Bio-Rad). Initially, 60 mg/mL of Bio-Beads (relative to the reaction volume) was added, followed by incubation at room temperature for 1 hour. Subsequently, an additional 120 mg/mL of Bio-Beads was added and incubated for another hour at room temperature. Finally, a third aliquot of Bio-Beads (120 mg/mL) was added, and the mixture was incubated overnight at 4°C with continuous mixing. Bio-Beads were then removed, and the proteoliposomes (PLs) were collected using a 25-G needle syringe and washed with reaction buffer consisting of 80 mM HEPES-KOH (pH 7.5) and 25 mM KCl. Briefly, 1.2 mL reaction buffer was added to the proteoliposome suspension, and the sample was centrifuged at 20,000 × g for 20 minutes at 4°C. The resulting proteoliposome pellet was washed twice more with 1.2 mL of ice-cold reaction buffer under the same centrifugation conditions. Finally, the washed proteoliposomes were resuspended in 1.5 mL of reaction buffer (80 mM HEPES-KOH, pH 7.5, and 25 mM KCl) for subsequent experiments. Empty liposomes were prepared in the same way, except for adding the protein to the Triton X-destabilized liposome suspension. The phosphatidylserine (PS)-selective fluorophore PSVue550 (Molecular Targeting Technologies) was loaded into the proteoliposome samples by adding 10 μM of the dye to the proteoliposome suspension and performing three rounds of freeze-thaw cycles. Extra unencapsulated dye was washed off three times with the reaction buffer and ultracentrifugation (20,000 × g for 20 minutes at 4°C). The dye-loaded proteoliposomes (empty and MFSD2A-WT PLs) were stored at 4°C and used readily. It is worthwhile to note here that, for the flippase assay, we had to use LPS (18:1 Lyso PS, 1-oleoyl-2-hydroxy-sn-glycero-3-phospho-L-serine, sodium salt; Avanti) instead of LPC (used for rest of the experiments in this manuscript), as PSVue550 can selectively recognize phosphatidylserine residues, through its zinc(II)-dipicolylamine functionality, and not phosphatidylcholines^82^. Each well was preloaded with reaction buffer, with the different assay conditions [+/-LPS (25 µM), +/-NaCl (140 mM), + LiCl (140 mM), and NaCl-LiCl mix (70 and 140 mM each)] and mixed well. Proteoliposomes were then added into each well of a 96-well black clear-bottomed plate (Corning) and imaged on the Azure Biosystems Imager using 524 nm excitation and 595 nm emission, and the reaction was followed for 2 hours. The images were quantified using the Fiji software (ImageJ) and plotted with Prism (GraphPad).

### Thermostability assays

To perform thermostability assays, we purified MFSD2A from HEK293 GnTI^-^ cells as previously described^2^. Size-exclusion chromatography (SEC) was performed using either a Superdex 200 Increase 5/150 GL or a 10/300 GL column (Cytiva) on a Shimadzu HPLC system (Shimadzu) in NaCl-containing buffer (20 mM HEPES pH 7.0, 150 mM NaCl, 0.025% (w/v) DDM, 0.0025% (w/v) CHS). Fractions corresponding to the monomeric peak were pooled and a portion of this material was buffer-exchanged into LiCl-containing buffer (20 mM HEPES pH 7.0, 150 mM LiCl, 0.025% (w/v) DDM, 0.0025% (w/v) CHS), prepared by adjusting the pH of HEPES with LiOH. Buffer-exchange was performed using Zeba Spin Desalting Columns, 7K MWCO (Thermo Fisher Scientific). 1-oleoyl-2-hydroxy-sn-glycero-3-phosphocholine (LPC 18:1; Avanti Polar Lipids) was supplied as a powder and dissolved in DMSO in glass vials to a stock concentration of 5 mg/mL (9.6 mM), and stored at -20°C. Prior to use, stocks were thawed at room temperature and vortexed until clear. Working stocks of 1.92, 3.84, 5.76 and 7.68 mM were prepared by dilution of the 9.6 mM stock in DMSO.

Thermal unfolding was monitored by label-free nano differential scanning fluorimetry (nanoDSF)^34^ using a Prometheus NT.48 instrument (NanoTemper Technologies). Purified protein was diluted in the appropriate salt buffer to approximately 0.078 mg/mL. 2 µL of LPC 18:1 working stock or DMSO alone was added to 17.2 µL of the diluted protein, giving final concentrations of 0.2-1.0 mM LPC 18:1, 10.4% (v/v) DMSO and approximately 0.07 mg/mL protein in all samples. Samples were incubated at room temperature for 20 min, protected from light, then centrifuged at 20,000 x g for 10 min at room temperature to remove air bubbles. Standard capillaries were filled by capillary force with approximately 10 µL of each sample and heated from 20°C to 95°C at 1°C/min, with the excitation power set to 70%. Intrinsic tryptophan and tyrosine fluorescence was recorded at 330 and 350 nm. Melting temperatures (T_m_) were determined from the inflection point of the F350/F330 ratio, taken as the maximum of its first derivative, using PR.ThermControl v2.3.1. Within each experiment, technical duplicates were averaged and ΔT_m_ was calculated relative to the DMSO-only control in the matching salt condition. Data are presented as mean ± SD of three independent experiments performed with two independent protein preparations.

## Reporting summary

Further information on research design is available in the Nature Portfolio Reporting Summary linked to this article.

## Data Availability

The raw data from the SPA, flippase, and nanoDSF assays, as well as the starting structures for the simulations and the structures for the microstates identified in this work are freely available via Zenodo public repository: https://doi.org/10.5281/zenodo.24985141. The same repository also contains dcd and psf files of the 7 unbiased MD trajectories that sampled the mixed states (Microstate 4 and Microstate 5).

## Code Availability

Code and analysis scripts supporting this study have been deposited in a publicly accessible Zenodo repository: https://doi.org/10.5281/zenodo.24985141. Any additional information required to re-analyze the data reported in this paper is available from the corresponding author upon request.

## Acknowledgements

We acknowledge Dr. Derek Shore for his help in establishing and maintaining in-house code for the Slurm scheduler to manage large-scale simulations. M.R. gratefully acknowledges Professor Harel Weinstein D.Sc. for his continued mentorship and invaluable support, whose regular discussions and insightful guidance have been instrumental in shaping this work. G.K. gratefully acknowledges support from the 1923 Fund and from Alice Bohmfalk Charitable Trust Research Grant. M.R. gratefully acknowledges support from Weill Cornell Graduate School of Medical Sciences ‘‘Markey Graduate School of Medical Science Fellowship”. B.K. and F.M. are supported in part by National Institutes of Health Grants R01EY027405 and R35GM132120 (to F.M.). The authors are grateful for the computational resources under Project BIP109 at the Oak Ridge Leadership Computing Facility, which is a DOE Office of Science User Facility supported under contract DE-AC05-00OR22725. We acknowledge the Weill Cornell Medicine High-Performance Computing Core for providing computational resources and support that contributed to the results reported in this paper. RRID:SCR_028969. The authors gratefully acknowledge the enabling role of Chris Carothers, director of the Center for Computational Innovations (CCI) at the Rensselaer Polytechnic Institute (RPI), for the kind help and support of efficient and sustained access to the AiMOS supercomputer at CCI. These resources were generously awarded through the COVID-19 High-Performance Computing Consortium. This work used Delta at National Center for Supercomputing Applications (NCSA) through allocation Project BIO240348 from the Advanced Cyberinfrastructure Coordination Ecosystem: Services & Support (ACCESS) program, which is supported by U.S. National Science Foundation grants #2138259, #2138286, #2138307, #2137603, and #2138296.

## Author Contribution Statement

M.R. and G.K. conceived the project and designed the study. M.R., G.K., and O.A performed MD simulations and carried out the MD data analysis. R.J.C. and A.D. performed expression and purification of MFSD2A WT and mutants. A.I. performed MFSD2A protein expression and purification under the guidance of R.J.C.; A.I. performed the nanoDSF experiments and data analysis, with input from R.J.C.; A.M., E.G., A.D., B.K., and A.M.P. prepared MFSD2A samples for SPA and flippase assay experiments. A.D., E.G., and M.Q. carried out SPA and flippase assays and analyzed the data. M.R., G.K., and M.Q. wrote the manuscript with inputs from A.I., R.J.C., A.D., and F.M. All authors contributed to the interpretation of the data and editing the manuscript.

