## Supplemental Tables, Figures, Movies, Text for "Inward opening pathway for substrate translocation in MFSD2A transporter and its inhibition by Lithium"

### SUPPLEMENTARY MATERIALS

| | LPC Entry Description | RMSD OFS | RMSD OcS | RMSD IFS | LPC Distance to F399 | Ion at E312 | LPC at E312 | Ion at D92 | LPC at D92 | Used for S Variable Analysis |
|---|---|---|---|---|---|---|---|---|---|---|
| **1** | Dual | 1.44 | 1.53 | 3.59 | 2 | | + | + | | |
| **2** | TM2/11 | 1.53 | 1.98 | 3.70 | 2 | | | + | + | |
| **3** | TM5/8 | 1.52 | 0.98 | 3.29 | 2 | + | + | | | **** |
| **4** | Dual | 1.36 | 1.39 | 3.36 | 3 | | + | + | | |
| **5** | TM2/11 | 1.35 | 1.63 | 3.59 | 3 | | | + | + | |
| **6** | TM5/8 | 1.65 | 1.17 | 3.23 | 3 | + | + | | | **** |
| **7** | Dual | 1.43 | 1.34 | 3.37 | 4 | | + | + | | |
| **8** | TM2/11 | 1.25 | 1.61 | 3.70 | 4 | | | + | | |
| **9** | TM5/8 | 1.57 | 1.05 | 3.12 | 4 | ++ | + | | | **** |
| **10** | Dual | 1.46 | 1.45 | 3.36 | 5 | | | + | | |
| **11** | TM2/11 | 1.50 | 1.53 | 3.69 | 5 | | | + | | |
| **12** | TM5/8 | 1.62 | 0.95 | 3.25 | 5 | + | + | | | **** |
| **13** | Dual | 1.27 | 1.40 | 3.50 | 6 | | + | + | | |
| **14** | TM2/11 | 1.31 | 1.38 | 3.60 | 6 | + | ++ | | | |
| **15** | TM5/8 | 1.45 | 0.81 | 3.40 | 6 | + | + | | | **** |
| **16** | Dual | 1.62 | 1.47 | 3.51 | 7 | + | ++ | | | |
| **17** | TM2/11 | 1.43 | 1.33 | 3.59 | 7 | + | + | | | |
| **18** | TM5/8 | 1.48 | 0.79 | 3.37 | 7 | + | + | | | **** |
| **19** | Dual | 1.64 | 1.41 | 3.55 | 8 | + | + | | | |
| **20** | TM2/11 | 1.56 | 1.51 | 3.61 | 8 | + | + | | | |
| **21** | TM5/8 | 1.45 | 0.88 | 3.46 | 8 | + | + | | | **** |
| **22** | Dual | 1.59 | 1.36 | 3.43 | 9 | + | + | | | |
| **23** | TM2/11 | 1.54 | 1.50 | 3.62 | 9 | + | | | | |
| **24** | TM5/8 | 1.55 | 0.95 | 3.43 | 9 | + | + | | | |
| **25** | Dual | 1.44 | 1.45 | 3.50 | 10 | | | + | | |
| **26** | TM2/11 | 1.33 | 1.49 | 3.79 | 10 | | | | | |
| **27** | TM5/8 | 1.52 | 1.64 | 3.60 | 10 | + | + | | | |
| **28** | Dual | 1.67 | 1.35 | 3.32 | 11 | + | + | | | |
| **29** | TM2/11 | 1.25 | 1.60 | 3.67 | 11 | | | + | | |
| **30** | TM5/8 | 1.57 | 1.51 | 3.48 | 11 | | + | | | |
| **31** | Dual | 1.69 | 1.36 | 3.41 | 12 | + | + | | | |
| **32** | TM2/11 | 1.31 | 1.38 | 3.60 | 12 | + | ++ | | | |
| **33** | TM5/8 | 1.54 | 1.64 | 3.58 | 12 | + | + | | | |
| **34** | Dual | 1.63 | 1.35 | 3.44 | 13 | + | ++ | | | |
| **35** | TM2/11 | 1.35 | 1.32 | 3.62 | 13 | + | + | | | |
| **36** | TM5/8 | 1.47 | 1.58 | 3.63 | 13 | + | + | | | |
| **37** | Dual | 1.54 | 1.22 | 3.51 | 14 | + | ++ | | | |

| | | | | | | | | |
|---|---|---|---|---|---|---|---|---|
| **38** | TM2/11 | 1.32 | 1.45 | 3.54 | 14 | | | + |
| **39** | TM5/8 | 1.44 | 1.71 | 3.34 | 14 | + | + | |
| **40** | Dual | 1.59 | 1.36 | 3.43 | 15 | + | + | |
| **41** | TM2/11 | 1.44 | 1.44 | 3.71 | 15 | + | | |
| **42** | TM5/8 | 1.39 | 1.53 | 3.28 | 15 | + | + | |
| **43** | Dual | 1.51 | 1.41 | 3.40 | 16 | + | | |
| **44** | TM2/11 | 1.45 | 1.49 | 3.83 | 16 | | | |
| **45** | TM5/8 | 1.28 | 1.42 | 3.31 | 16 | | + | |
| **46** | Dual | 1.61 | 1.35 | 3.51 | 17 | | + | |
| **47** | TM2/11 | 1.38 | 1.37 | 3.69 | 17 | | | |
| **48** | TM5/8 | 1.28 | 1.44 | 3.63 | 17 | | + | |
| **49** | Dual | 1.59 | 1.31 | 3.33 | 18 | + | | |
| **50** | TM2/11 | 1.31 | 1.38 | 3.60 | 18 | + | ++ | |
| **51** | TM5/8 | 1.42 | 1.30 | 3.31 | 18 | | | |
| **52** | Dual | 1.51 | 1.41 | 3.40 | 19 | + | | |
| **53** | TM2/11 | 1.31 | 1.40 | 3.48 | 19 | | | + |
| **54** | TM5/8 | 1.40 | 1.32 | 3.23 | 19 | + | + | |
| **55** | Dual | 1.51 | 1.41 | 3.40 | 20 | + | | |
| **56** | TM2/11 | 1.05 | 1.69 | 3.98 | 20 | | | |
| **57** | TM5/8 | 1.38 | 1.31 | 3.35 | 20 | + | + | |

**Supplementary Table 1. Structural characterization of the starting conformations for the Molecular Dynamics (MD) simulations described in this work.** The 57 starting conformations of MFSD2A (Major Facilitator Superfamily Domain containing 2a) used to initiate the MD simulations described in this study for both NaCl and LiCl systems were taken from our earlier MD trajectories. The following information for each starting structure is provided: the LPC-18:1 (LPC) entry pathway (both, through transmembrane (TM) helix pairs TM2/11 and TM5/8), the Root Mean Square Deviation (RMSD) relative to the cryo-EM outward-facing state (OFS) (PDBID: 7N98), the computationally predicted occluded (OcS Ref), and the cryo-EM inward-facing state (IFS) (PDBID: 7MJS) reference structures, and the z-distance between the LPC phosphorus atom and the F399 Cα atom (as depicted in **Figure 2**). Ion was considered bound at E312 or D92 if it was within 3.5Å of the carboxylate carbon (Cγ for D92 and C$\delta$ for E312) of the respective residue. LPC was considered bound to E312 or D92 if its phosphorus atom was within 7 Å of the carboxylate carbon atom of the respective residue. Also indicated is the presence or absence of ions or LPC at residues E312 and D92 (indicated by “+” when present and left blank when unoccupied; “++” indicates two ions at the specified residue). The last (rightmost) column indicates the structures that were the initial inputs for the trajectories used for the analysis presented in **Figure 6**. These trajectories were initiated from the conformations in which both LPC and ion were simultaneously bound at E312, and the protein was in OcS.

| State | Description of Microstates |
| --- | --- |
| 0 | Unoccupied |
| 1 | Ion at D92 |
| 2 | Ion at E312 |
| 3 | Ion at E312 and Ion at D92 |
| 4 | LPC at D92 |
| 5 | LPC at E312 |
| 6 | LPC at E312 and ion at D92 |
| 7 | LPC at E312 and LPC at D92 |
| 8 | Ion at E312 and LPC at D92 |
| 9 | LPC and Ion at D92 |
| 10 | LPC and Ion at E312 |
| 11 | LPC at E312 and LPC and Ion at D92 |
| 12 | Ion at E312 and LPC and Ion at D92 |
| 13 | LPC and Ion at E312 and Ion at D92 |
| 14 | LPC and Ion at E312 and LPC at D92 |
| 15 | LPC and Ion at E312 and LPC and ion at D92 |

**Supplementary Table 2. Definition of Markov State Model (MSM) Microstates based on site occupancy at E312 and D92.** Listing of the 16 discrete states used to construct the Markov State Models and perform Transition Path Theory (TPT) analyses of transitions between various binding configurations in the NaCl and LiCl simulations. These states represent all possible permutations of occupancy of the E312 and D92 sites by LPC and ion.

**Lag time= 32ns**

| Starting Microstate | Starting Microstate | Path | Normalized Flux | Accumulated Flux | System | Raw Path | To Microstate |
|---|---|---|---|---|---|---|---|
| 1 | Ion at D92 | LPC at E312 and Ion at D92 | 0.9036 | 0.903622 | NaCl | (1,6) | 6 |
| 1 | Ion at D92 | Ion and LPC at D92 | 0.0346 | 0.938218 | NaCl | (1,9) | 9 |
| 1 | Ion at D92 | Unoccupied | 0.0183 | 0.956540 | NaCl | (1,0) | 0 |
| 1 | Ion at D92 | Ion at E312 and Ion at D92 | 0.0175 | 0.974053 | NaCl | (1,3) | 3 |
| 1 | Ion at D92 | LPC at E312 | 0.0093 | 0.983338 | NaCl | (1,5) | 5 |
| 1 | Ion at D92 | LPC+Ion at E312 and Ion at D92 | 0.0090 | 0.992317 | NaCl | (1,13) | 13 |
| 1 | Ion at D92 | LPC at E312 and LPC+Ion at D92 | 0.0058 | 0.998141 | NaCl | (1,11) | 11 |
| 1 | Ion at D92 | LPC and Ion at E312 | 0.0007 | 0.998835 | NaCl | (1,10) | 10 |
| 1 | Ion at D92 | Ion at E312 | 0.0006 | 0.999480 | NaCl | (1,2) | 2 |
| 1 | Ion at D92 | LPC at D92 | 0.0003 | 0.999752 | NaCl | (1,4) | 4 |
| 1 | Ion at D92 | Ion at E312 and LPC+Ion at D92 | 0.0002 | 0.999909 | NaCl | (1,12) | 12 |
| 1 | Ion at D92 | LPC at E312 and LPC at D92 | 0.0001 | 0.999975 | NaCl | (1,7) | 7 |
| 1 | Ion at D92 | LPC at E312 and Ion at D92 | 0.9447 | 0.944748 | LiCl | (1,6) | 6 |
| 1 | Ion at D92 | Ion and LPC at D92 | 0.0407 | 0.985459 | LiCl | (1,9) | 9 |
| 1 | Ion at D92 | LPC at E312 and LPC+Ion at D92 | 0.0049 | 0.990375 | LiCl | (1,11) | 11 |
| 1 | Ion at D92 | Unoccupied | 0.0040 | 0.994332 | LiCl | (1,0) | 0 |
| 1 | Ion at D92 | Ion at E312 and Ion at D92 | 0.0026 | 0.996941 | LiCl | (1,3) | 3 |
| 1 | Ion at D92 | LPC+Ion at E312 and Ion at D92 | 0.0017 | 0.998664 | LiCl | (1,13) | 13 |
| 1 | Ion at D92 | LPC at E312 | 0.0007 | 0.999321 | LiCl | (1,5) | 5 |
| 1 | Ion at D92 | Ion at E312 | 0.0003 | 0.999656 | LiCl | (1,2) | 2 |
| 1 | Ion at D92 | LPC and Ion at E312 | 0.0003 | 0.999979 | LiCl | (1,10) | 10 |
| 1 | Ion at D92 | LPC at D92 | 0.0000 | 0.999990 | LiCl | (1,4) | 4 |
| 1 | Ion at D92 | Ion at E312 and LPC+Ion at D92 | 0.0000 | 1.000000 | LiCl | (1,12) | 12 |
| 9 | Ion and LPC at D92 | Ion at D92 | 0.6283 | 0.628263 | NaCl | (9,1) | 1 |
| 9 | Ion and LPC at D92 | LPC at E312 and Ion at D92 | 0.2838 | 0.912091 | NaCl | (9,6) | 6 |
| 9 | Ion and LPC at D92 | LPC at E312 and LPC+Ion at D92 | 0.0461 | 0.958146 | NaCl | (9,11) | 11 |
| 9 | Ion and LPC at D92 | Unoccupied | 0.0170 | 0.975098 | NaCl | (9,0) | 0 |
| 9 | Ion and LPC at D92 | LPC at E312 | 0.0080 | 0.983048 | NaCl | (9,5) | 5 |
| 9 | Ion and LPC at D92 | LPC at D92 | 0.0069 | 0.989949 | NaCl | (9,4) | 4 |
| 9 | Ion and LPC at D92 | LPC at E312 and LPC at D92 | 0.0062 | 0.996100 | NaCl | (9,7) | 7 |
| 9 | Ion and LPC at D92 | Ion at E312 and Ion at D92 | 0.0021 | 0.998200 | NaCl | (9,3) | 3 |
| 9 | Ion and LPC at D92 | LPC+Ion at E312 and Ion at D92 | 0.0015 | 0.999700 | NaCl | (9,13) | 13 |
| 9 | Ion and LPC at D92 | Ion at E312 | 0.0002 | 0.999850 | NaCl | (9,2) | 2 |
| 9 | Ion and LPC at D92 | Ion at E312 and LPC at D92 | 0.0002 | 1.000000 | NaCl | (9,8) | 8 |
| 9 | Ion and LPC at D92 | Ion at D92 | 0.6210 | 0.621019 | LiCl | (9,1) | 1 |
| 9 | Ion and LPC at D92 | LPC at E312 and Ion at D92 | 0.3527 | 0.973726 | LiCl | (9,6) | 6 |
| 9 | Ion and LPC at D92 | LPC at E312 and LPC+Ion at D92 | 0.0260 | 0.999682 | LiCl | (9,11) | 11 |
| 9 | Ion and LPC at D92 | LPC+Ion at E312 and Ion at D92 | 0.0003 | 1.000000 | LiCl | (9,13) | 13 |
| 6 | LPC at E312 and Ion at D92 | Ion at D92 | 0.9373 | 0.937255 | NaCl | (6,1) | 1 |
| 6 | LPC at E312 and Ion at D92 | Ion and LPC at D92 | 0.0162 | 0.953466 | NaCl | (6,9) | 9 |
| 6 | LPC at E312 and Ion at D92 | LPC at E312 | 0.0112 | 0.964622 | NaCl | (6,5) | 5 |
| 6 | LPC at E312 and Ion at D92 | LPC+Ion at E312 and Ion at D92 | 0.0108 | 0.975452 | NaCl | (6,13) | 13 |
| 6 | LPC at E312 and Ion at D92 | Unoccupied | 0.0093 | 0.984749 | NaCl | (6,0) | 0 |
| 6 | LPC at E312 and Ion at D92 | LPC at E312 and LPC+Ion at D92 | 0.0082 | 0.992905 | NaCl | (6,11) | 11 |
| 6 | LPC at E312 and Ion at D92 | Ion at E312 and Ion at D92 | 0.0058 | 0.998749 | NaCl | (6,3) | 3 |

| | | | | | | | |
|---|---|---|---|---|---|---|---|
| 6 | LPC at E312 and Ion at D92 | LPC and Ion at E312 | 0.0005 | 0.999255 | NaCl | (6,10) | 10 |
| 6 | LPC at E312 and Ion at D92 | Ion at E312 | 0.0003 | 0.999572 | NaCl | (6,2) | 2 |
| 6 | LPC at E312 and Ion at D92 | LPC+Ion at E312 and LPC+Ion at D92 | 0.0003 | 0.999829 | NaCl | (6,15) | 15 |
| 6 | LPC at E312 and Ion at D92 | LPC at D92 | 0.0001 | 0.999923 | NaCl | (6,4) | 4 |
| 6 | LPC at E312 and Ion at D92 | Ion at E312 and LPC+Ion at D92 | 0.0001 | 1.000000 | NaCl | (6,12) | 12 |
| 6 | LPC at E312 and Ion at D92 | Ion at D92 | 0.9641 | 0.964060 | LiCl | (6,1) | 1 |
| 6 | LPC at E312 and Ion at D92 | Ion and LPC at D92 | 0.0236 | 0.987654 | LiCl | (6,9) | 9 |
| 6 | LPC at E312 and Ion at D92 | LPC at E312 and LPC+Ion at D92 | 0.0064 | 0.994014 | LiCl | (6,11) | 11 |
| 6 | LPC at E312 and Ion at D92 | LPC+Ion at E312 and Ion at D92 | 0.0032 | 0.997230 | LiCl | (6,13) | 13 |
| 6 | LPC at E312 and Ion at D92 | Ion at E312 and Ion at D92 | 0.0007 | 0.997976 | LiCl | (6,3) | 3 |
| 6 | LPC at E312 and Ion at D92 | LPC at E312 | 0.0006 | 0.998605 | LiCl | (6,5) | 5 |
| 6 | LPC at E312 and Ion at D92 | LPC and Ion at E312 | 0.0006 | 0.999222 | LiCl | (6,10) | 10 |
| 6 | LPC at E312 and Ion at D92 | Unoccupied | 0.0006 | 0.999798 | LiCl | (6,0) | 0 |
| 6 | LPC at E312 and Ion at D92 | Ion at E312 | 0.0002 | 1.000000 | LiCl | (6,2) | 2 |
| 5 | LPC at E312 | Unoccupied | 0.7201 | 0.720118 | NaCl | (5,0) | 0 |
| 5 | LPC at E312 | LPC and Ion at E312 | 0.2129 | 0.933042 | NaCl | (5,10) | 10 |
| 5 | LPC at E312 | Ion at E312 | 0.0523 | 0.985331 | NaCl | (5,2) | 2 |
| 5 | LPC at E312 | LPC at E312 and Ion at D92 | 0.0050 | 0.990323 | NaCl | (5,6) | 6 |
| 5 | LPC at E312 | Ion at D92 | 0.0043 | 0.994632 | NaCl | (5,1) | 1 |
| 5 | LPC at E312 | LPC at D92 | 0.0032 | 0.997799 | NaCl | (5,4) | 4 |
| 5 | LPC at E312 | LPC at E312 and LPC at D92 | 0.0016 | 0.999352 | NaCl | (5,7) | 7 |
| 5 | LPC at E312 | Ion and LPC at D92 | 0.0002 | 0.999555 | NaCl | (5,9) | 9 |
| 5 | LPC at E312 | LPC+Ion at E312 and Ion at D92 | 0.0002 | 0.999716 | NaCl | (5,13) | 13 |
| 5 | LPC at E312 | LPC+Ion at E312 and LPC at D92 | 0.0001 | 0.999820 | NaCl | (5,14) | 14 |
| 5 | LPC at E312 | Ion at E312 and LPC at D92 | 0.0001 | 0.999896 | NaCl | (5,8) | 8 |
| 5 | LPC at E312 | LPC at E312 and LPC+Ion at D92 | 0.0001 | 0.999958 | NaCl | (5,11) | 11 |
| 5 | LPC at E312 | Unoccupied | 0.7094 | 0.709440 | LiCl | (5,0) | 0 |
| 5 | LPC at E312 | LPC and Ion at E312 | 0.2369 | 0.946304 | LiCl | (5,10) | 10 |
| 5 | LPC at E312 | Ion at E312 | 0.0485 | 0.994768 | LiCl | (5,2) | 2 |
| 5 | LPC at E312 | Ion at D92 | 0.0018 | 0.996540 | LiCl | (5,1) | 1 |
| 5 | LPC at E312 | LPC at E312 and Ion at D92 | 0.0017 | 0.998200 | LiCl | (5,6) | 6 |
| 5 | LPC at E312 | LPC at D92 | 0.0014 | 0.999550 | LiCl | (5,4) | 4 |
| 5 | LPC at E312 | LPC at E312 and LPC at D92 | 0.0003 | 0.999803 | LiCl | (5,7) | 7 |
| 5 | LPC at E312 | LPC+Ion at E312 and LPC at D92 | 0.0001 | 0.999916 | LiCl | (5,14) | 14 |
| 5 | LPC at E312 | Ion at E312 and LPC at D92 | 0.0001 | 1.000000 | LiCl | (5,8) | 8 |
| 0 | Unoccupied | LPC at E312 | 0.7549 | 0.754884 | NaCl | (0,5) | 5 |
| 0 | Unoccupied | Ion at E312 | 0.1315 | 0.886355 | NaCl | (0,2) | 2 |
| 0 | Unoccupied | LPC and Ion at E312 | 0.0901 | 0.976464 | NaCl | (0,10) | 10 |
| 0 | Unoccupied | Ion at D92 | 0.0089 | 0.985378 | NaCl | (0,1) | 1 |
| 0 | Unoccupied | LPC at D92 | 0.0083 | 0.993630 | NaCl | (0,4) | 4 |
| 0 | Unoccupied | LPC at E312 and Ion at D92 | 0.0044 | 0.997990 | NaCl | (0,6) | 6 |
| 0 | Unoccupied | LPC at E312 and LPC at D92 | 0.0012 | 0.999180 | NaCl | (0,7) | 7 |
| 0 | Unoccupied | Ion and LPC at D92 | 0.0005 | 0.999634 | NaCl | (0,9) | 9 |
| 0 | Unoccupied | Ion at E312 and LPC at D92 | 0.0001 | 0.999783 | NaCl | (0,8) | 8 |
| 0 | Unoccupied | LPC at E312 and LPC+Ion at D92 | 0.0001 | 0.999863 | NaCl | (0,11) | 11 |
| 0 | Unoccupied | LPC+Ion at E312 and LPC at D92 | 0.0001 | 0.999932 | NaCl | (0,14) | 14 |
| 0 | Unoccupied | Ion at E312 and Ion at D92 | 0.0000 | 0.999972 | NaCl | (0,3) | 3 |
| 0 | Unoccupied | LPC at E312 | 0.7083 | 0.708304 | LiCl | (0,5) | 5 |
| 0 | Unoccupied | Ion at E312 | 0.1607 | 0.868966 | LiCl | (0,2) | 2 |
| 0 | Unoccupied | LPC and Ion at E312 | 0.1066 | 0.975596 | LiCl | (0,10) | 10 |

| | | | | | | | |
|---|---|---|---|---|---|---|---|
| 0 | Unoccupied | LPC at D92 | 0.0113 | 0.986913 | LiCl | (0,4) | 4 |
| 0 | Unoccupied | Ion at D92 | 0.0106 | 0.997557 | LiCl | (0,1) | 1 |
| 0 | Unoccupied | LPC at E312 and Ion at D92 | 0.0015 | 0.999073 | LiCl | (0,6) | 6 |
| 0 | Unoccupied | LPC at E312 and LPC at D92 | 0.0008 | 0.999916 | LiCl | (0,7) | 7 |
| 0 | Unoccupied | LPC+Ion at E312 and LPC at D92 | 0.0001 | 1.000000 | LiCl | (0,14) | 14 |
| 2 | Ion at E312 | Unoccupied | 0.6457 | 0.645748 | NaCl | (2,0) | 0 |
| 2 | Ion at E312 | LPC at E312 | 0.2692 | 0.914976 | NaCl | (2,5) | 5 |
| 2 | Ion at E312 | LPC and Ion at E312 | 0.0819 | 0.996881 | NaCl | (2,10) | 10 |
| 2 | Ion at E312 | Ion at D92 | 0.0015 | 0.998421 | NaCl | (2,1) | 1 |
| 2 | Ion at E312 | LPC at D92 | 0.0008 | 0.999171 | NaCl | (2,4) | 4 |
| 2 | Ion at E312 | LPC at E312 and Ion at D92 | 0.0007 | 0.999901 | NaCl | (2,6) | 6 |
| 2 | Ion at E312 | LPC at E312 and LPC at D92 | 0.0000 | 0.999941 | NaCl | (2,7) | 7 |
| 2 | Ion at E312 | Ion at E312 and LPC at D92 | 0.0000 | 0.999961 | NaCl | (2,8) | 8 |
| 2 | Ion at E312 | Ion and LPC at D92 | 0.0000 | 0.999980 | NaCl | (2,9) | 9 |
| 2 | Ion at E312 | LPC+Ion at E312 and Ion at D92 | 0.0000 | 1.000000 | NaCl | (2,13) | 13 |
| 2 | Ion at E312 | LPC and Ion at E312 | 0.9283 | 0.928315 | LiCl | (2,10) | 10 |
| 2 | Ion at E312 | Unoccupied | 0.0533 | 0.981604 | LiCl | (2,0) | 0 |
| 2 | Ion at E312 | LPC at E312 | 0.0160 | 0.997653 | LiCl | (2,5) | 5 |
| 2 | Ion at E312 | Ion at E312 and LPC at D92 | 0.0007 | 0.998398 | LiCl | (2,8) | 8 |
| 2 | Ion at E312 | Ion at E312 and Ion at D92 | 0.0007 | 0.999078 | LiCl | (2,3) | 3 |
| 2 | Ion at E312 | Ion at D92 | 0.0003 | 0.999376 | LiCl | (2,1) | 1 |
| 2 | Ion at E312 | LPC at E312 and Ion at D92 | 0.0002 | 0.999553 | LiCl | (2,6) | 6 |
| 2 | Ion at E312 | LPC+Ion at E312 and LPC at D92 | 0.0002 | 0.999730 | LiCl | (2,14) | 14 |
| 2 | Ion at E312 | Ion at E312 and LPC+Ion at D92 | 0.0001 | 0.999870 | LiCl | (2,12) | 12 |
| 2 | Ion at E312 | LPC+Ion at E312 and Ion at D92 | 0.0001 | 0.999953 | LiCl | (2,13) | 13 |
| 2 | Ion at E312 | LPC at D92 | 0.0000 | 1.000000 | LiCl | (2,4) | 4 |
| 10 | LPC and Ion at E312 | LPC at E312 | 0.6744 | 0.674419 | NaCl | (10,5) | 5 |
| 10 | LPC and Ion at E312 | Unoccupied | 0.2723 | 0.946688 | NaCl | (10,0) | 0 |
| 10 | LPC and Ion at E312 | Ion at E312 | 0.0504 | 0.997073 | NaCl | (10,2) | 2 |
| 10 | LPC and Ion at E312 | Ion at D92 | 0.0010 | 0.998093 | NaCl | (10,1) | 1 |
| 10 | LPC and Ion at E312 | LPC at D92 | 0.0009 | 0.998992 | NaCl | (10,4) | 4 |
| 10 | LPC and Ion at E312 | LPC at E312 and Ion at D92 | 0.0007 | 0.999709 | NaCl | (10,6) | 6 |
| 10 | LPC and Ion at E312 | LPC at E312 and LPC at D92 | 0.0002 | 0.999891 | NaCl | (10,7) | 7 |
| 10 | LPC and Ion at E312 | Ion at E312 and LPC at D92 | 0.0000 | 0.999939 | NaCl | (10,8) | 8 |
| 10 | LPC and Ion at E312 | LPC+Ion at E312 and LPC at D92 | 0.0000 | 0.999964 | NaCl | (10,14) | 14 |
| 10 | LPC and Ion at E312 | Ion at E312 and Ion at D92 | 0.0000 | 0.999976 | NaCl | (10,3) | 3 |
| 10 | LPC and Ion at E312 | LPC at E312 and LPC+Ion at D92 | 0.0000 | 0.999988 | NaCl | (10,11) | 11 |
| 10 | LPC and Ion at E312 | LPC+Ion at E312 and Ion at D92 | 0.0000 | 1.000000 | NaCl | (10,13) | 13 |
| 10 | LPC and Ion at E312 | Ion at E312 | 0.8848 | 0.884784 | LiCl | (10,2) | 2 |
| 10 | LPC and Ion at E312 | LPC at E312 | 0.0748 | 0.959544 | LiCl | (10,5) | 5 |
| 10 | LPC and Ion at E312 | Unoccupied | 0.0337 | 0.993253 | LiCl | (10,0) | 0 |
| 10 | LPC and Ion at E312 | LPC+Ion at E312 and LPC at D92 | 0.0025 | 0.995730 | LiCl | (10,14) | 14 |
| 10 | LPC and Ion at E312 | LPC+Ion at E312 and Ion at D92 | 0.0021 | 0.997825 | LiCl | (10,13) | 13 |
| 10 | LPC and Ion at E312 | Ion at E312 and LPC at D92 | 0.0008 | 0.998659 | LiCl | (10,8) | 8 |
| 10 | LPC and Ion at E312 | LPC at E312 and Ion at D92 | 0.0005 | 0.999174 | LiCl | (10,6) | 6 |
| 10 | LPC and Ion at E312 | Ion at D92 | 0.0003 | 0.999450 | LiCl | (10,1) | 1 |
| 10 | LPC and Ion at E312 | LPC at D92 | 0.0003 | 0.999716 | LiCl | (10,4) | 4 |
| 10 | LPC and Ion at E312 | Ion at E312 and Ion at D92 | 0.0002 | 0.999876 | LiCl | (10,3) | 3 |
| 10 | LPC and Ion at E312 | LPC at E312 and LPC at D92 | 0.0001 | 1.000000 | LiCl | (10,7) | 7 |

**Supplementary Table 3. Full Transition Pathways between MFSD2A binding states from Transition Path Theory (TPT) analysis of NaCl and LiCl simulations at lag-time=32ns.** Transition pathways were computed from the MSMs constructed from MD simulations of MFSD2A in NaCl and LiCl conditions at lag time= 32ns. Microstates are defined by occupancy of LPC and ion at E312 and D92 sites, as described in **Figure 4** (see also **Supplementary Table 2**). For each starting state, pathways are shown by normalized flux. The latter indicates the fraction of total flux carried by each pathway. Accumulated flux represents the cumulative fraction captured by subsequent pathways.

**Lag time= 120ns**

| Starting Microstate | Starting Microstate | Path | Normalized Flux | Accumulated Flux | System | Raw Path | To Microstate |
|---|---|---|---|---|---|---|---|
| 1 | Ion at D92 | LPC at E312 and Ion at D92 | 0.8644 | 0.864351 | NaCl | (1,6) | 6 |
| 1 | Ion at D92 | Unoccupied | 0.0462 | 0.910559 | NaCl | (1,0) | 0 |
| 1 | Ion at D92 | LPC+Ion at D92 | 0.0296 | 0.940201 | NaCl | (1,9) | 9 |
| 1 | Ion at D92 | LPC at E312 | 0.0255 | 0.965711 | NaCl | (1,5) | 5 |
| 1 | Ion at D92 | Ion at E312 and Ion at D92 | 0.0132 | 0.978902 | NaCl | (1,3) | 3 |
| 1 | Ion at D92 | LPC+Ion at E312 and Ion at D92 | 0.0082 | 0.987067 | NaCl | (1,13) | 13 |
| 1 | Ion at D92 | LPC at E312 and LPC+Ion at D92 | 0.0061 | 0.993136 | NaCl | (1,11) | 11 |
| 1 | Ion at D92 | LPC+Ion at E312 | 0.0031 | 0.996224 | NaCl | (1,10) | 10 |
| 1 | Ion at D92 | Ion at E312 | 0.0023 | 0.998509 | NaCl | (1,2) | 2 |
| 1 | Ion at D92 | LPC at D92 | 0.0007 | 0.999251 | NaCl | (1,4) | 4 |
| 1 | Ion at D92 | LPC at E312 and LPC at D92 | 0.0004 | 0.999659 | NaCl | (1,7) | 7 |
| 1 | Ion at D92 | Ion at E312 and LPC+Ion at D92 | 0.0002 | 0.999811 | NaCl | (1,12) | 12 |
| 1 | Ion at D92 | LPC at E312 and Ion at D92 | 0.9271 | 0.927122 | LiCl | (1,6) | 6 |
| 1 | Ion at D92 | LPC+Ion at D92 | 0.0397 | 0.966840 | LiCl | (1,9) | 9 |
| 1 | Ion at D92 | LPC+Ion at E312 and Ion at D92 | 0.0096 | 0.976432 | LiCl | (1,13) | 13 |
| 1 | Ion at D92 | Unoccupied | 0.0070 | 0.983476 | LiCl | (1,0) | 0 |
| 1 | Ion at D92 | LPC at E312 and LPC+Ion at D92 | 0.0047 | 0.988185 | LiCl | (1,11) | 11 |
| 1 | Ion at D92 | Ion at E312 and Ion at D92 | 0.0046 | 0.992814 | LiCl | (1,3) | 3 |
| 1 | Ion at D92 | Ion at E312 | 0.0041 | 0.996918 | LiCl | (1,2) | 2 |
| 1 | Ion at D92 | LPC+Ion at E312 | 0.0017 | 0.998626 | LiCl | (1,10) | 10 |
| 1 | Ion at D92 | LPC at E312 | 0.0012 | 0.999869 | LiCl | (1,5) | 5 |
| 1 | Ion at D92 | LPC at D92 | 0.0001 | 0.999990 | LiCl | (1,4) | 4 |
| 1 | Ion at D92 | Ion at E312 and LPC+Ion at D92 | 0.0000 | 1.000000 | LiCl | (1,12) | 12 |
| 9 | LPC+Ion at D92 | Ion at D92 | 0.5199 | 0.519910 | NaCl | (9,1) | 1 |
| 9 | LPC+Ion at D92 | LPC at E312 and Ion at D92 | 0.3848 | 0.904699 | NaCl | (9,6) | 6 |
| 9 | LPC+Ion at D92 | LPC at E312 | 0.0336 | 0.938280 | NaCl | (9,5) | 5 |
| 9 | LPC+Ion at D92 | Unoccupied | 0.0324 | 0.970666 | NaCl | (9,0) | 0 |
| 9 | LPC+Ion at D92 | LPC at E312 and LPC+Ion at D92 | 0.0194 | 0.990045 | NaCl | (9,11) | 11 |
| 9 | LPC+Ion at D92 | LPC at D92 | 0.0029 | 0.992965 | NaCl | (9,4) | 4 |
| 9 | LPC+Ion at D92 | LPC+Ion at E312 | 0.0017 | 0.994691 | NaCl | (9,10) | 10 |
| 9 | LPC+Ion at D92 | LPC at E312 and LPC at D92 | 0.0016 | 0.996284 | NaCl | (9,7) | 7 |
| 9 | LPC+Ion at D92 | Ion at E312 and Ion at D92 | 0.0013 | 0.997611 | NaCl | (9,3) | 3 |
| 9 | LPC+Ion at D92 | LPC+Ion at E312 and Ion at D92 | 0.0013 | 0.998938 | NaCl | (9,13) | 13 |
| 9 | LPC+Ion at D92 | Ion at E312 | 0.0011 | 1.000000 | NaCl | (9,2) | 2 |
| 9 | LPC+Ion at D92 | Ion at D92 | 0.5756 | 0.575571 | LiCl | (9,1) | 1 |
| 9 | LPC+Ion at D92 | LPC at E312 and Ion at D92 | 0.4156 | 0.991213 | LiCl | (9,6) | 6 |
| 9 | LPC+Ion at D92 | LPC at E312 and LPC+Ion at D92 | 0.0066 | 0.997803 | LiCl | (9,11) | 11 |
| 9 | LPC+Ion at D92 | Unoccupied | 0.0010 | 0.998828 | LiCl | (9,0) | 0 |
| 9 | LPC+Ion at D92 | Ion at E312 | 0.0004 | 0.999268 | LiCl | (9,2) | 2 |
| 9 | LPC+Ion at D92 | LPC+Ion at E312 | 0.0003 | 0.999561 | LiCl | (9,10) | 10 |
| 9 | LPC+Ion at D92 | LPC+Ion at E312 and Ion at D92 | 0.0003 | 0.999854 | LiCl | (9,13) | 13 |
| 9 | LPC+Ion at D92 | Ion at E312 and Ion at D92 | 0.0001 | 1.000000 | LiCl | (9,3) | 3 |
| 6 | LPC at E312 and Ion at D92 | Ion at D92 | 0.8951 | 0.895132 | NaCl | (6,1) | 1 |
| 6 | LPC at E312 and Ion at D92 | LPC at E312 | 0.0293 | 0.924474 | NaCl | (6,5) | 5 |
| 6 | LPC at E312 and Ion at D92 | Unoccupied | 0.0239 | 0.948417 | NaCl | (6,0) | 0 |
| 6 | LPC at E312 and Ion at D92 | LPC+Ion at D92 | 0.0227 | 0.971136 | NaCl | (6,9) | 9 |
| 6 | LPC at E312 and Ion at D92 | LPC+Ion at E312 and Ion at D92 | 0.0079 | 0.979075 | NaCl | (6,13) | 13 |
| 6 | LPC at E312 and Ion at D92 | LPC at E312 and LPC+Ion at D92 | 0.0074 | 0.986458 | NaCl | (6,11) | 11 |
| 6 | LPC at E312 and Ion at D92 | Ion at E312 and Ion at D92 | 0.0062 | 0.992680 | NaCl | (6,3) | 3 |
| 6 | LPC at E312 and Ion at D92 | LPC+Ion at E312 | 0.0045 | 0.997202 | NaCl | (6,10) | 10 |
| 6 | LPC at E312 and Ion at D92 | Ion at E312 | 0.0017 | 0.998903 | NaCl | (6,2) | 2 |
| 6 | LPC at E312 and Ion at D92 | LPC at D92 | 0.0005 | 0.999428 | NaCl | (6,4) | 4 |
| 6 | LPC at E312 and Ion at D92 | LPC at E312 and LPC at D92 | 0.0004 | 0.999788 | NaCl | (6,7) | 7 |
| 6 | LPC at E312 and Ion at D92 | LPC+Ion at E312 and LPC+Ion at D92 | 0.0002 | 0.999945 | NaCl | (6,15) | 15 |
| 6 | LPC at E312 and Ion at D92 | Ion at D92 | 0.9469 | 0.946864 | LiCl | (6,1) | 1 |
| 6 | LPC at E312 and Ion at D92 | LPC+Ion at D92 | 0.0293 | 0.976157 | LiCl | (6,9) | 9 |
| 6 | LPC at E312 and Ion at D92 | LPC+Ion at E312 and Ion at D92 | 0.0089 | 0.985106 | LiCl | (6,13) | 13 |
| 6 | LPC at E312 and Ion at D92 | LPC at E312 and LPC+Ion at D92 | 0.0060 | 0.991123 | LiCl | (6,11) | 11 |
| 6 | LPC at E312 and Ion at D92 | Ion at E312 and Ion at D92 | 0.0024 | 0.993508 | LiCl | (6,3) | 3 |
| 6 | LPC at E312 and Ion at D92 | Unoccupied | 0.0023 | 0.995851 | LiCl | (6,0) | 0 |

| | | | | | | | |
|---|---|---|---|---|---|---|---|
| 6 | LPC at E312 and Ion at D92 | LPC+Ion at E312 | 0.0022 | 0.998080 | LiCl | (6,10) | 10 |
| 6 | LPC at E312 and Ion at D92 | LPC at E312 | 0.0010 | 0.999081 | LiCl | (6,5) | 5 |
| 6 | LPC at E312 and Ion at D92 | Ion at E312 | 0.0009 | 0.999969 | LiCl | (6,2) | 2 |
| 6 | LPC at E312 and Ion at D92 | LPC at D92 | 0.0000 | 1.000000 | LiCl | (6,4) | 4 |
| 5 | LPC at E312 | Unoccupied | 0.7201 | 0.720135 | NaCl | (5,0) | 0 |
| 5 | LPC at E312 | LPC+Ion at E312 | 0.1934 | 0.913540 | NaCl | (5,10) | 10 |
| 5 | LPC at E312 | Ion at E312 | 0.0533 | 0.966830 | NaCl | (5,2) | 2 |
| 5 | LPC at E312 | LPC at E312 and Ion at D92 | 0.0137 | 0.980531 | NaCl | (5,6) | 6 |
| 5 | LPC at E312 | Ion at D92 | 0.0123 | 0.992868 | NaCl | (5,1) | 1 |
| 5 | LPC at E312 | LPC at D92 | 0.0043 | 0.997189 | NaCl | (5,4) | 4 |
| 5 | LPC at E312 | LPC at E312 and LPC at D92 | 0.0012 | 0.998382 | NaCl | (5,7) | 7 |
| 5 | LPC at E312 | LPC+Ion at D92 | 0.0009 | 0.999308 | NaCl | (5,9) | 9 |
| 5 | LPC at E312 | LPC+Ion at E312 and Ion at D92 | 0.0003 | 0.999634 | NaCl | (5,13) | 13 |
| 5 | LPC at E312 | LPC at E312 and LPC+Ion at D92 | 0.0001 | 0.999758 | NaCl | (5,11) | 11 |
| 5 | LPC at E312 | LPC+Ion at E312 and LPC at D92 | 0.0001 | 0.999876 | NaCl | (5,14) | 14 |
| 5 | LPC at E312 | Ion at E312 and LPC at D92 | 0.0001 | 0.999945 | NaCl | (5,8) | 8 |
| 5 | LPC at E312 | Unoccupied | 0.5675 | 0.567463 | LiCl | (5,0) | 0 |
| 5 | LPC at E312 | LPC+Ion at E312 | 0.3261 | 0.893533 | LiCl | (5,10) | 10 |
| 5 | LPC at E312 | Ion at E312 | 0.0996 | 0.993104 | LiCl | (5,2) | 2 |
| 5 | LPC at E312 | Ion at D92 | 0.0031 | 0.996189 | LiCl | (5,1) | 1 |
| 5 | LPC at E312 | LPC at E312 and Ion at D92 | 0.0024 | 0.998621 | LiCl | (5,6) | 6 |
| 5 | LPC at E312 | LPC at D92 | 0.0007 | 0.999323 | LiCl | (5,4) | 4 |
| 5 | LPC at E312 | LPC+Ion at E312 and Ion at D92 | 0.0005 | 0.999774 | LiCl | (5,13) | 13 |
| 5 | LPC at E312 | LPC+Ion at E312 and LPC at D92 | 0.0002 | 0.999950 | LiCl | (5,14) | 14 |
| 5 | LPC at E312 | LPC at E312 and LPC at D92 | 0.0000 | 0.999975 | LiCl | (5,7) | 7 |
| 5 | LPC at E312 | Ion at E312 and LPC at D92 | 0.0000 | 1.000000 | LiCl | (5,8) | 8 |
| 0 | Unoccupied | LPC at E312 | 0.7454 | 0.745385 | NaCl | (0,5) | 5 |
| 0 | Unoccupied | Ion at E312 | 0.1070 | 0.852430 | NaCl | (0,2) | 2 |
| 0 | Unoccupied | LPC+Ion at E312 | 0.1019 | 0.954304 | NaCl | (0,10) | 10 |
| 0 | Unoccupied | Ion at D92 | 0.0231 | 0.977432 | NaCl | (0,1) | 1 |
| 0 | Unoccupied | LPC at E312 and Ion at D92 | 0.0116 | 0.989004 | NaCl | (0,6) | 6 |
| 0 | Unoccupied | LPC at D92 | 0.0076 | 0.996564 | NaCl | (0,4) | 4 |
| 0 | Unoccupied | LPC at E312 and LPC at D92 | 0.0015 | 0.998099 | NaCl | (0,7) | 7 |
| 0 | Unoccupied | LPC+Ion at D92 | 0.0009 | 0.999023 | NaCl | (0,9) | 9 |
| 0 | Unoccupied | LPC at E312 and LPC+Ion at D92 | 0.0003 | 0.999348 | NaCl | (0,11) | 11 |
| 0 | Unoccupied | LPC+Ion at E312 and Ion at D92 | 0.0002 | 0.999587 | NaCl | (0,13) | 13 |
| 0 | Unoccupied | Ion at E312 and Ion at D92 | 0.0002 | 0.999795 | NaCl | (0,3) | 3 |
| 0 | Unoccupied | Ion at E312 and LPC at D92 | 0.0002 | 0.999951 | NaCl | (0,8) | 8 |
| 0 | Unoccupied | LPC at E312 | 0.4853 | 0.485290 | LiCl | (0,5) | 5 |
| 0 | Unoccupied | Ion at E312 | 0.2893 | 0.774585 | LiCl | (0,2) | 2 |
| 0 | Unoccupied | LPC+Ion at E312 | 0.1982 | 0.972810 | LiCl | (0,10) | 10 |
| 0 | Unoccupied | Ion at D92 | 0.0149 | 0.987756 | LiCl | (0,1) | 1 |
| 0 | Unoccupied | LPC at D92 | 0.0069 | 0.994618 | LiCl | (0,4) | 4 |
| 0 | Unoccupied | LPC at E312 and Ion at D92 | 0.0049 | 0.999485 | LiCl | (0,6) | 6 |
| 0 | Unoccupied | LPC+Ion at D92 | 0.0002 | 0.999635 | LiCl | (0,9) | 9 |
| 0 | Unoccupied | LPC at E312 and LPC at D92 | 0.0001 | 0.999764 | LiCl | (0,7) | 7 |
| 0 | Unoccupied | Ion at E312 and LPC at D92 | 0.0001 | 0.999871 | LiCl | (0,8) | 8 |
| 0 | Unoccupied | LPC+Ion at E312 and LPC at D92 | 0.0001 | 0.999957 | LiCl | (0,14) | 14 |
| 0 | Unoccupied | LPC+Ion at E312 and Ion at D92 | 0.0000 | 1.000000 | LiCl | (0,13) | 13 |
| 2 | Ion at E312 | Unoccupied | 0.6007 | 0.600714 | NaCl | (2,0) | 0 |
| 2 | Ion at E312 | LPC at E312 | 0.3095 | 0.910254 | NaCl | (2,5) | 5 |
| 2 | Ion at E312 | LPC+Ion at E312 | 0.0769 | 0.987203 | NaCl | (2,10) | 10 |
| 2 | Ion at E312 | Ion at D92 | 0.0064 | 0.993623 | NaCl | (2,1) | 1 |
| 2 | Ion at E312 | LPC at E312 and Ion at D92 | 0.0046 | 0.998236 | NaCl | (2,6) | 6 |
| 2 | Ion at E312 | LPC at D92 | 0.0012 | 0.999426 | NaCl | (2,4) | 4 |
| 2 | Ion at E312 | LPC at E312 and LPC at D92 | 0.0002 | 0.999617 | NaCl | (2,7) | 7 |
| 2 | Ion at E312 | LPC+Ion at D92 | 0.0002 | 0.999787 | NaCl | (2,9) | 9 |
| 2 | Ion at E312 | LPC+Ion at E312 and Ion at D92 | 0.0001 | 0.999894 | NaCl | (2,13) | 13 |
| 2 | Ion at E312 | Ion at E312 and Ion at D92 | 0.0001 | 0.999979 | NaCl | (2,3) | 3 |
| 2 | Ion at E312 | Ion at E312 and LPC at D92 | 0.0000 | 1.000000 | NaCl | (2,8) | 8 |
| 2 | Ion at E312 | LPC+Ion at E312 | 0.8512 | 0.851191 | LiCl | (2,10) | 10 |
| 2 | Ion at E312 | Unoccupied | 0.1094 | 0.960566 | LiCl | (2,0) | 0 |
| 2 | Ion at E312 | LPC at E312 | 0.0322 | 0.992760 | LiCl | (2,5) | 5 |
| 2 | Ion at E312 | Ion at D92 | 0.0033 | 0.996052 | LiCl | (2,1) | 1 |
| 2 | Ion at E312 | Ion at E312 and Ion at D92 | 0.0019 | 0.997998 | LiCl | (2,3) | 3 |
| 2 | Ion at E312 | LPC at E312 and Ion at D92 | 0.0007 | 0.998695 | LiCl | (2,6) | 6 |

| | | | | | | | |
|---|---|---|---|---|---|---|---|
| 2 | Ion at E312 | LPC+Ion at E312 and Ion at D92 | 0.0004 | 0.999124 | LiCl | (2,13) | 13 |
| 2 | Ion at E312 | Ion at E312 and LPC at D92 | 0.0003 | 0.999457 | LiCl | (2,8) | 8 |
| 2 | Ion at E312 | Ion at E312 and LPC+Ion at D92 | 0.0002 | 0.999676 | LiCl | (2,12) | 12 |
| 2 | Ion at E312 | LPC at D92 | 0.0001 | 0.999805 | LiCl | (2,4) | 4 |
| 2 | Ion at E312 | LPC+Ion at E312 and LPC at D92 | 0.0001 | 0.999935 | LiCl | (2,14) | 14 |
| 2 | Ion at E312 | LPC at E312 and LPC at D92 | 0.0000 | 0.999976 | LiCl | (2,7) | 7 |
| 10 | LPC+Ion at E312 | LPC at E312 | 0.6243 | 0.624313 | NaCl | (10,5) | 5 |
| 10 | LPC+Ion at E312 | Unoccupied | 0.3177 | 0.942022 | NaCl | (10,0) | 0 |
| 10 | LPC+Ion at E312 | Ion at E312 | 0.0428 | 0.984785 | NaCl | (10,2) | 2 |
| 10 | LPC+Ion at E312 | LPC at E312 and Ion at D92 | 0.0068 | 0.991601 | NaCl | (10,6) | 6 |
| 10 | LPC+Ion at E312 | Ion at D92 | 0.0048 | 0.996421 | NaCl | (10,1) | 1 |
| 10 | LPC+Ion at E312 | LPC at D92 | 0.0018 | 0.998193 | NaCl | (10,4) | 4 |
| 10 | LPC+Ion at E312 | LPC+Ion at E312 and Ion at D92 | 0.0011 | 0.999256 | NaCl | (10,13) | 13 |
| 10 | LPC+Ion at E312 | LPC at E312 and LPC at D92 | 0.0004 | 0.999610 | NaCl | (10,7) | 7 |
| 10 | LPC+Ion at E312 | LPC+Ion at D92 | 0.0002 | 0.999764 | NaCl | (10,9) | 9 |
| 10 | LPC+Ion at E312 | Ion at E312 and Ion at D92 | 0.0001 | 0.999870 | NaCl | (10,3) | 3 |
| 10 | LPC+Ion at E312 | Ion at E312 and LPC at D92 | 0.0001 | 0.999965 | NaCl | (10,8) | 8 |
| 10 | LPC+Ion at E312 | LPC at E312 and LPC+Ion at D92 | 0.0000 | 0.999988 | NaCl | (10,11) | 11 |
| 10 | LPC+Ion at E312 | Ion at E312 | 0.8125 | 0.812530 | LiCl | (10,2) | 2 |
| 10 | LPC+Ion at E312 | LPC at E312 | 0.1006 | 0.913168 | LiCl | (10,5) | 5 |
| 10 | LPC+Ion at E312 | Unoccupied | 0.0715 | 0.984708 | LiCl | (10,0) | 0 |
| 10 | LPC+Ion at E312 | LPC+Ion at E312 and Ion at D92 | 0.0076 | 0.992269 | LiCl | (10,13) | 13 |
| 10 | LPC+Ion at E312 | LPC+Ion at E312 and LPC at D92 | 0.0023 | 0.994606 | LiCl | (10,14) | 14 |
| 10 | LPC+Ion at E312 | LPC at E312 and Ion at D92 | 0.0017 | 0.996278 | LiCl | (10,6) | 6 |
| 10 | LPC+Ion at E312 | Ion at D92 | 0.0013 | 0.997585 | LiCl | (10,1) | 1 |
| 10 | LPC+Ion at E312 | Ion at E312 and LPC at D92 | 0.0009 | 0.998506 | LiCl | (10,8) | 8 |
| 10 | LPC+Ion at E312 | LPC at D92 | 0.0007 | 0.999234 | LiCl | (10,4) | 4 |
| 10 | LPC+Ion at E312 | Ion at E312 and Ion at D92 | 0.0005 | 0.999776 | LiCl | (10,3) | 3 |
| 10 | LPC+Ion at E312 | LPC at E312 and LPC at D92 | 0.0002 | 0.999985 | LiCl | (10,7) | 7 |
| 10 | LPC+Ion at E312 | LPC+Ion at D92 | 0.0000 | 1.000000 | LiCl | (10,9) | 9 |

**Supplementary Table 4. Full Transition Pathways between MFSD2A binding states from TPT analysis of NaCl and LiCl simulations at lag-time=120ns.** Transition pathways were computed from the MSMs constructed from MD simulations of MFSD2A in NaCl and LiCl conditions at lag time= 120ns. Microstates are defined by occupancy of LPC and ion at E312 and D92 sites, as described in **Figure 4** (see also **Supplementary Table 2**). For each starting state, pathways are shown by normalized flux. The latter indicates the fraction of total flux carried by each pathway. Accumulated flux represents the cumulative fraction captured by subsequent pathways.

| Features | Residue pair | Segments | LD1 | LD2 | Lower wall (Å) | Upper wall (Å) |
| --- | --- | --- | --- | --- | --- | --- |
| D1 | F329-V200 | EC TM5/8 | 0.3538 | 0.2482 | 8.0 | 24.0 |
| D2 | S78-T447 | EC TM2/TM11 | 0.6137 | 0.2564 | 4.0 | 18.0 |
| D3 | I115-A293 | IC TM3-TM7 | -0.391 | 0.2992 | 30.0 | 46.0 |
| D4 | Y294-F427 | IC TM7-TM11 | 0.1699 | -0.814 | 6.0 | 14.0 |
| D5 | A316-F61 | EC TM1-TM7 | 0.1129 | 0.1259 | 5.0 | 20.0 |
| D6 | S172-T352 | IC TM5-TM8 | -0.4185 | 0.3068 | 5.0 | 23.0 |
| D7 | F427-L96 | IC TM2-TM11 | -0.3552 | 0.0931 | 6.0 | 20.0 |
| D8 | S234-K471 | EC TM6-TM12 | 0.0485 | -0.0437 | 24.0 | 44.0 |

**Supplementary Table 5: Structural features used in the LDA and tICA dimensionality reduction**. Shown in columns 1-5 are: Eight pairwise residue distances (D1–D8), spanning EC and IC transmembrane helical regions, and their weights to the LD1 and LD2 eigenvectors (serving as CVs in the LDA-WTMetaD simulations). Columns 6-7 indicate lower and upper wall boundaries applied to the 8 distances during the LDA-WTMetaD.

| Walker | RMSD to IFS | RMSD to OcS |
| --- | --- | --- |
| 0 | 3.73 | 0.67 |
| 1 | 3.21 | 1.07 |
| 2 | 2.70 | 1.49 |
| 3 | 2.61 | 1.76 |
| 4 | 2.27 | 2.15 |
| 5 | 2.00 | 2.40 |
| 6 | 1.68 | 2.95 |
| 7 | 1.56 | 2.80 |
| 8 | 1.18 | 3.34 |
| 9 | 1.25 | 3.05 |

**Supplementary Table 6: Global structural characteristics of the walkers at the start of the LDA-WTMetaD simulations.** Given are per walker TM domain $C\alpha$ atom RMSD values with respect to IFS and OcS.

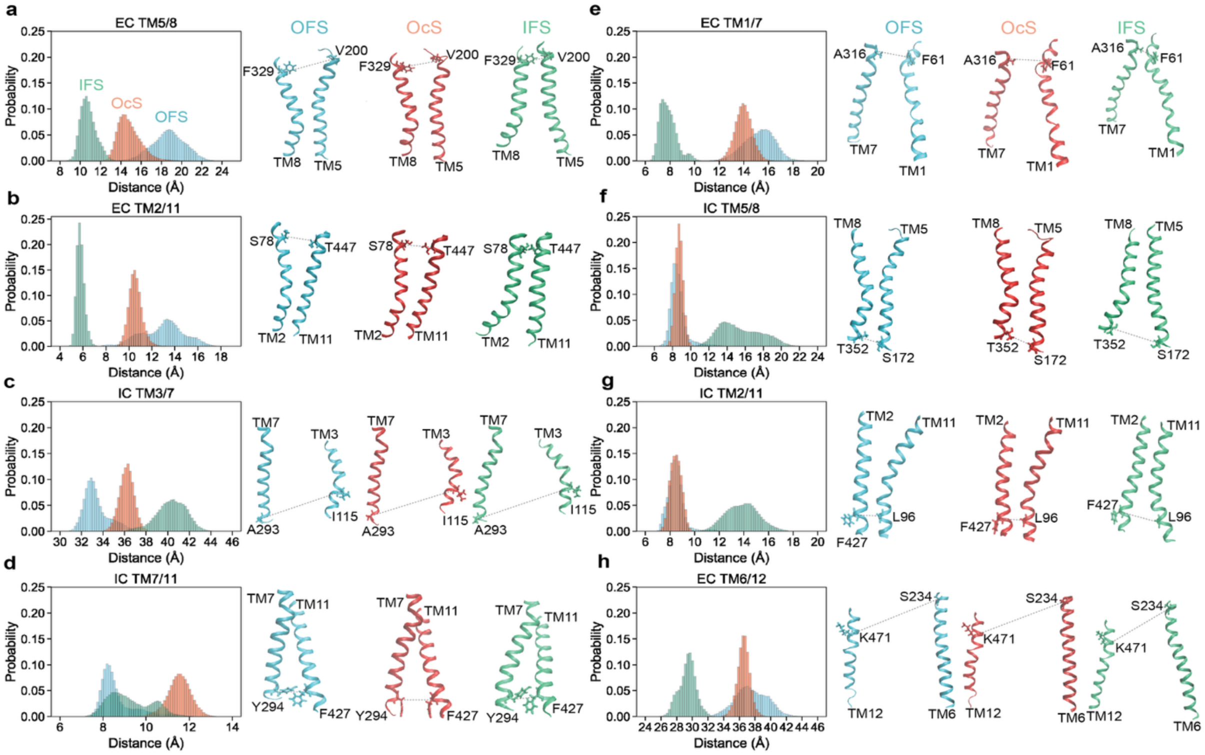

**Supplementary Figure 1. Distances structurally differentiating OFS, OcS and IFS conformations in MFSD2A used for tICA dimensionality reduction. (a-h)** Histograms showing the probability distributions of pair-wise (Cα) distances between residues **(a)** V200-F329 (EC TM5/8); **(b)** S78-T447 (EC TM2/11); **(c)** I115-A293 (IC TM3/7); **(d)** Y294-F427 (IC TM7/11); **(e)** F61-A316 (EC TM1/7); **(f)** S172-T352 (IC TM5/8); **(g)** L96-F427 (IC TM2/11); **(h)** S234-K471 (EC TM6/12) in OFS, OcS and IFS states from our previously published MD simulations[41]. Colors indicate conformational states: OFS (blue), OcS (red), and IFS (green). The accompanying snapshots show the relevant pairs of TMs and respective residues in the 3 states. Distance distributions are reproduced from[41] and are based on the analysis of 18 µs unbiased MD across 36 independent replicates for OFS, OcS, and IFS states.

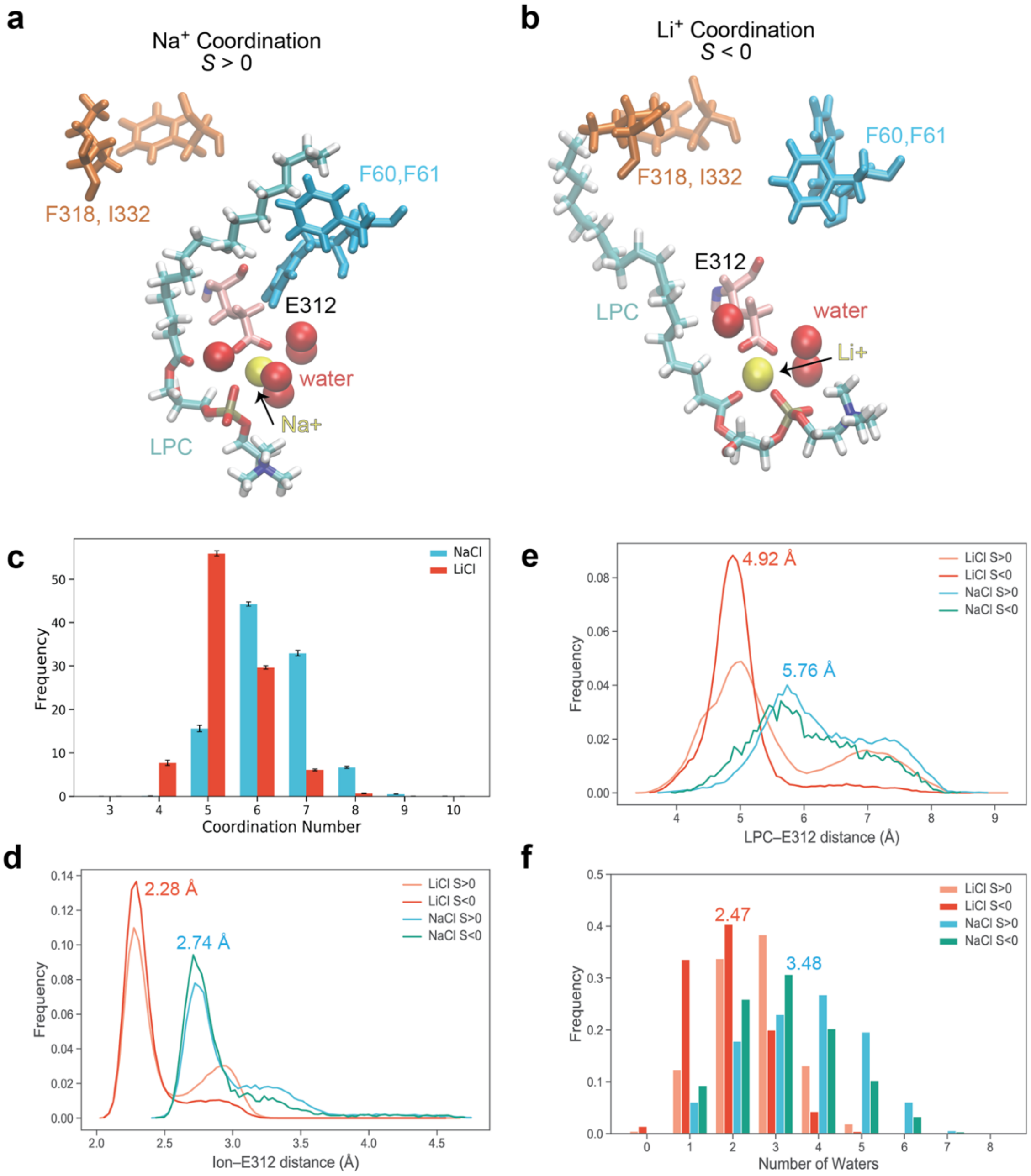

**Supplementary Figure 2. LPC binding modes at E312 are different in the presence of co-bound $Na^+$ vs $Li^+$. (a-b)** Representative structures from the NaCl (a) and the LiCl (b) systems, showing LPC headgroup bound at E312 with S>0 **(a)** or S<0 **(b)** tail orientation (i.e., the tail interacting with residues F60 and F61 **(a)** or F318 and I332 **(b)**, respectively). The co-bound $Na^+$ and $Li^+$ ions are shown as yellow spheres, and the water Oxygen atoms in the ion coordination shell are depicted as red spheres. **(c)** Distribution of the total coordination number of the $Na^+$ or $Li^+$ ion bound at E312, defined as the number of oxygen atoms (from E312, the LPC phosphate and water) within 3.5 Å of the ion **(d)** Distribution of the distances between the bound ion and the C$\delta$ atom of residue E312 in the NaCl and LiCl systems shown separately for the S>0 and S<0 LPC tail orientation conditions. **(e**) Distribution of LPC phosphate-E312 distances (C$\delta$ atom) under the same conditions as in panel c. **(f)** Number of water molecules within 3.5 Å of the $Na^+$ or $Li^+$ ion, in frames where the ion is bound at the E312 site, under the same conditions as in panel c. Panels c-e include only the subset of replicates in which LPC and ion were simultaneously bound at E312 (243 replicates of 456 for LiCl; 247 of 456 for NaCl). Peak and mean values reported in the text for panels c–e were computed via kernel density estimation (distance peaks) or direct averaging (water coordination numbers) across all contributing frames, with 95% confidence intervals from bootstrap resampling over independent trajectories.

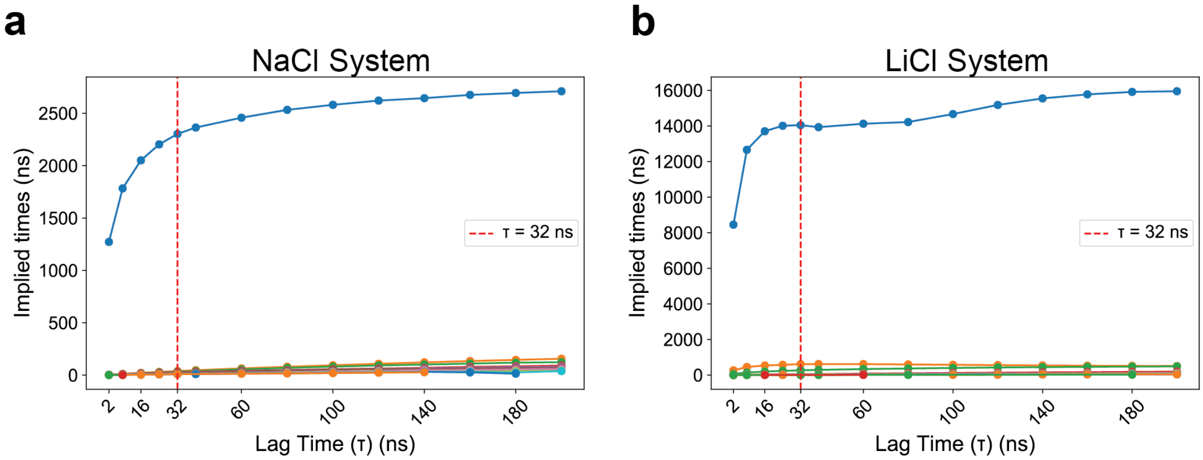

**Supplementary Figure 3. Implied Timescale Analysis used to determine the lag time for construction of MSM and for TPT analyses for the NaCl and LiCl simulations.** Implied timescales plotted as a function of lag time ($\tau$) for NaCl **(a)** and LiCl (**b**) system. The dashed red line indicates the selected lag time of $\tau = 32$ ns used for MSM construction. Plateauing behavior of the slowest implied timescale plot with increasing lag time indicates convergence.

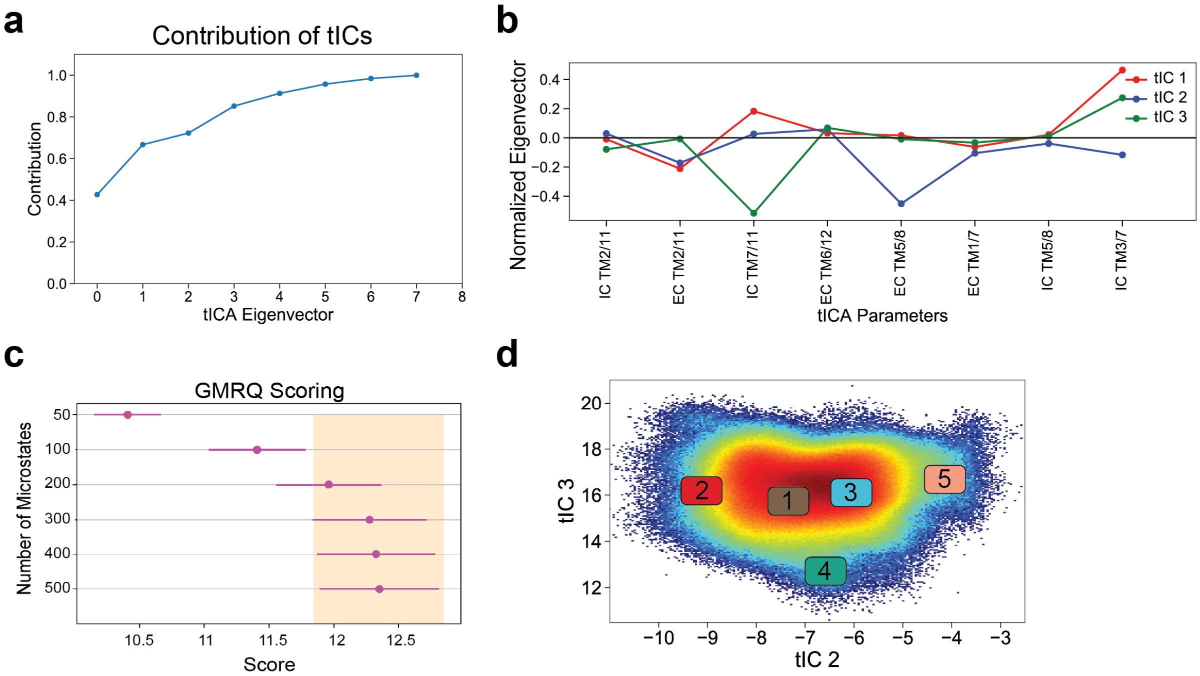

**Supplementary Figure 4. Characterization of Time-lagged Independent Components (tICs) for MFSD2A Conformational Analysis. (a)** Cumulative contribution of tICA eigenvectors to the overall variance of the system, showing that the first three tICs capture ~70% of the variance. **(b)** Contribution of the structural features used in the tICA dimensionality reduction to the first three tICA eigenvectors. tICs1 and 3 primarily capture IC conformational changes, whereas tIC2 predominantly reflects EC rearrangements. **(c)** Generalized Matrix Rayleigh Quotient (GMRQ) scoring used to determine the optimal number of microstates for the discretization of the tICA space. GMRQ scores were calculated by randomly splitting the data into training (75%) and test sets (25%) (see Methods). **(d)** Projection of the simulation data onto the tIC2–tIC3 space, with representative microstates indicated in **Figure 7**.

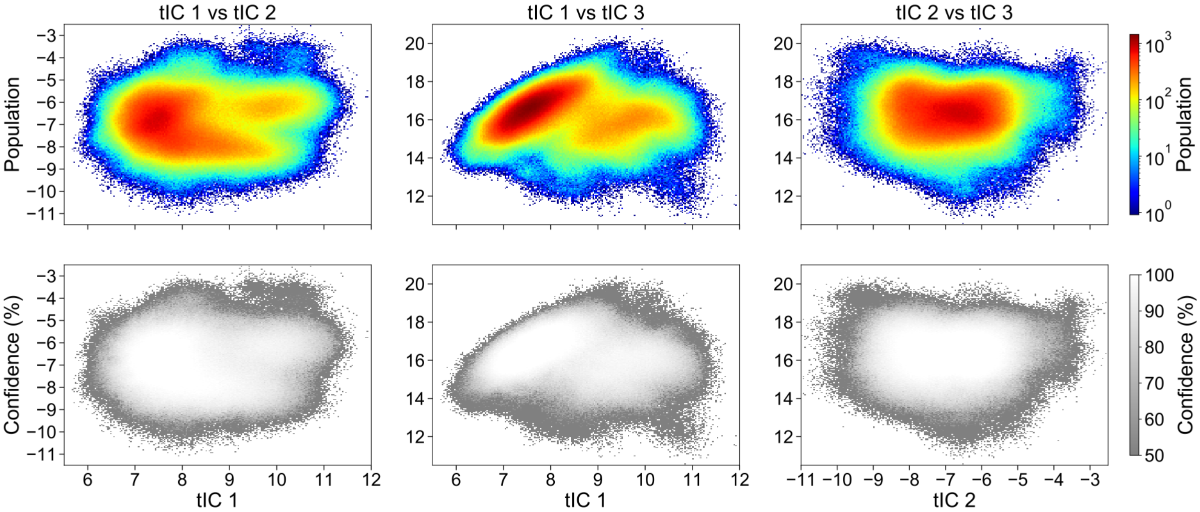

**Supplementary Figure 5: Bootstrap uncertainty quantification of the tICA-reduced conformational landscape.** (top row) Population density of the simulation ensemble projected onto pairwise combinations of the first three tICs: tIC1 vs. tIC2 (left), tIC1 vs. tIC3 (center), tIC2 vs. tIC3 (right). Population per bin, log-scale (jet colormap). (Bottom row) Bootstrap confidence per bin (block bootstrap, 1,000 iterations over independent trajectories; see Methods), White indicates high-confidence (robustly sampled) bins; darker grey indicates lower-confidence (sparsely sampled) bins.

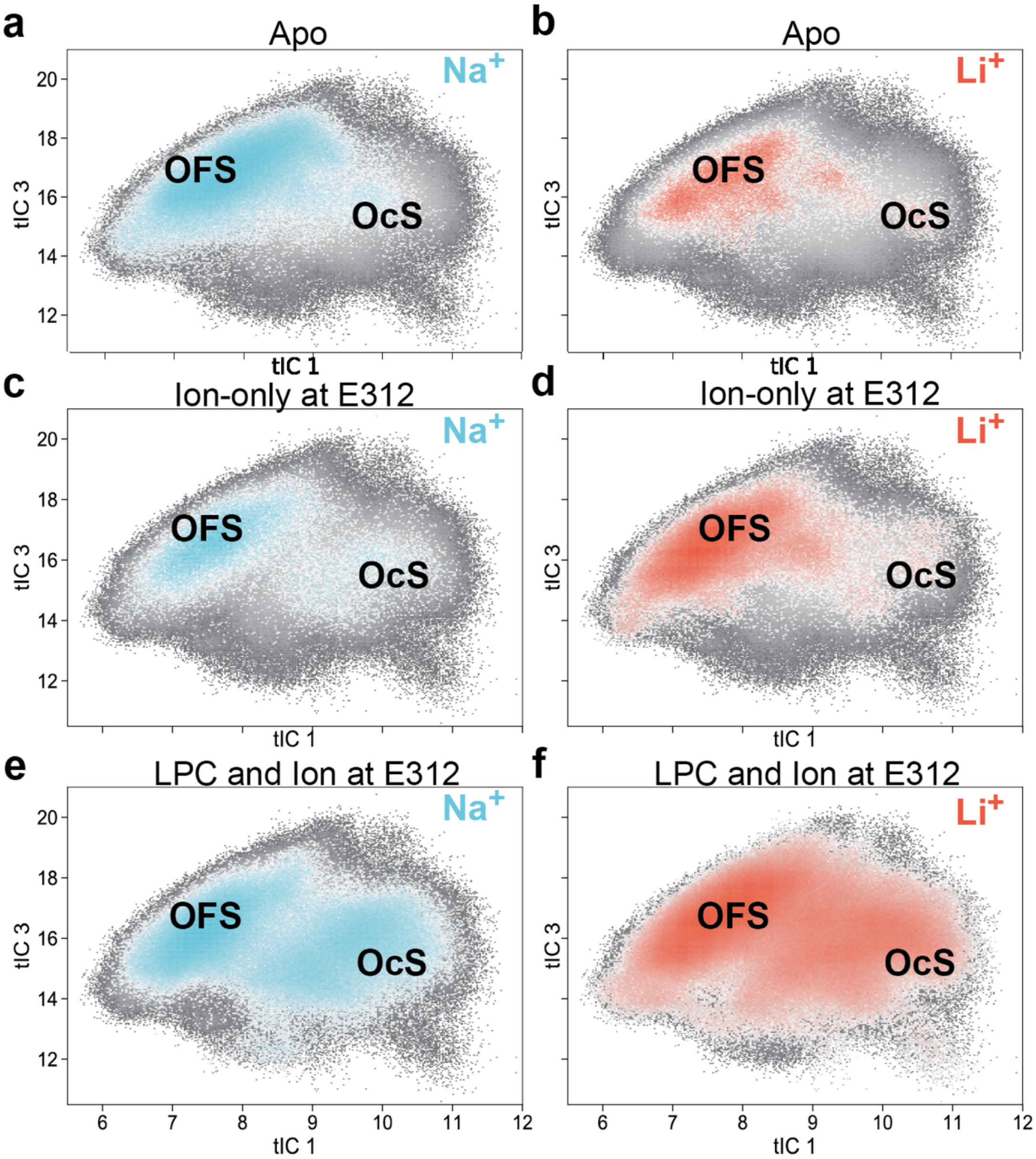

**Supplementary Figure 6. Substrate binding facilitates occlusion of MFSD2A.** Projection onto the tIC1–tIC3 2D space of the trajectory subsets representing the following conditions: **(a-b)** apo conformations, defined by the absence of an ion within 3.5Å of the carboxylate carbon ($C\delta$) of E312 and by the absence of LPC phosphate (P) atom within the protein central cavity (minimum distance between P and E312 $C\delta$ >7Å; and LPC P >12Å from F399 $C\alpha$); **(c-d)** ion bound conformations, in which $Na^+$ or $Li^+$ is within 3.5Å of the $C\delta$ of E312; and **(e-f)** ion-substrate bound conformations, in which $Na^+$ or $Li^+$ is within 3.5Å of the $C\delta$ of E312 and minimum distance between LPC P atom and E312 $C\delta$ is within 7Å. The data for the $Na^+$ and $Li^+$ systems are shown in panels a, c, e and b, d, f, respectively.

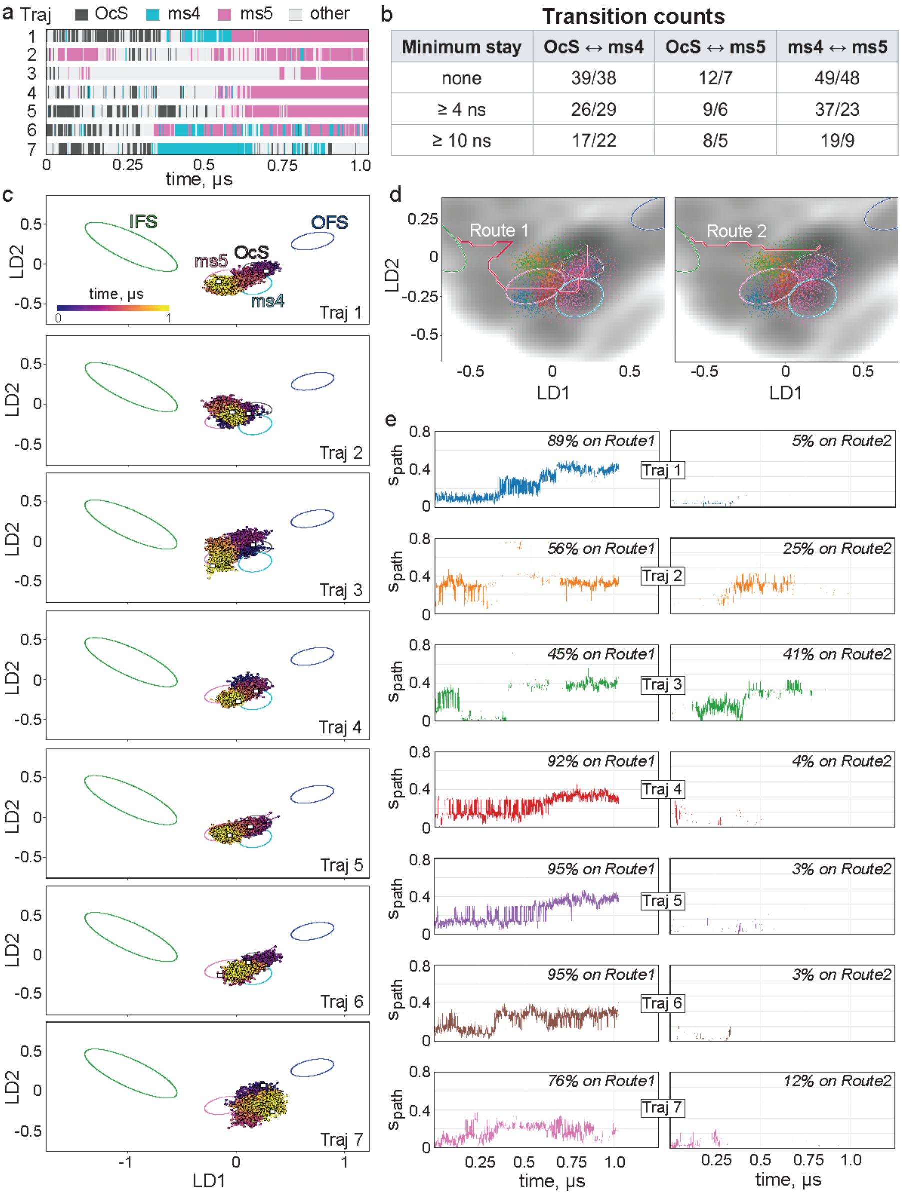

b **Transition counts**

| Minimum stay | OcS ↔ ms4 | OcS ↔ ms5 | ms4 ↔ ms5 |
| --- | --- | --- | --- |
| none | 39/38 | 12/7 | 49/48 |
| ≥ 4 ns | 26/29 | 9/6 | 37/23 |
| ≥ 10 ns | 17/22 | 8/5 | 19/9 |

**Supplementary Figure 7. Ensemble MD trajectories closely track Route 1 pathway. (a)** State strips of the seven unbiased MD trajectories in which transitions between the OcS, ms4, and ms5 were observed. The strip of each run is colored according to the instantaneous state/basin the system is in (OcS – black, ms4 – cyan, ms5 – pink, outside of all three states – grey). For each tICA microstate, the fraction of its frames inside each LDA ellipse was computed. Of the 25 most populated microstates in the seven trajectories (≥ 82 frames each), those with ≥ 54% of their frames inside one 95% LDA ellipse were assigned to that state. After this procedure, the data was smoothed to eliminate spurious edge effects: each frame received the state label most frequent in a 5-frame (4.0ns) window centered on it (in case of a tie, the frame's own label was kept). **(b)** Between-state transitions from the data in panel a. For this analysis, core-set rule (milestoning) was used: frames in microstates outside the three states keep the label of the last state visited, and a transition is an entry into a different state. A visit lasts from the entry until the entry into a different state. Transitions are reported either without or with a minimum stay (≥ 4 ns, ≥ 10 ns) in the new state. **(c)** Projections of the 7 trajectories from panel a onto the LD space with the Mahalanobis ellipses enclosing 95% of the data in the respective state classes shown. **(d)** Zoomed-in view of the FES from **Figure 8d** (colored here in greyscale) highlighting juxtapositioning of the projections of the 7 trajectories from panel a (different colored dots) with Route 1 (left) and Route 2 (right) pathways (red lines) described in the Main text. **(e)** Position $s_{path}$ along Route 1 (left) and Route 2 (right) against time for the 7 trajectories from panel a. Gaps are frames more than 0.1 LD from the route. $s_{path}=0$ and $s_{path}=1$ correspond to the OcS and IFS states, respectively, and values of 0.21, 0.36, and 0.63 represent ms4, ms5, and the main barrier, respectively. Percent of frames for each trajectory being on Route 1 or Route 2 (within 0.1 LD) are also given.

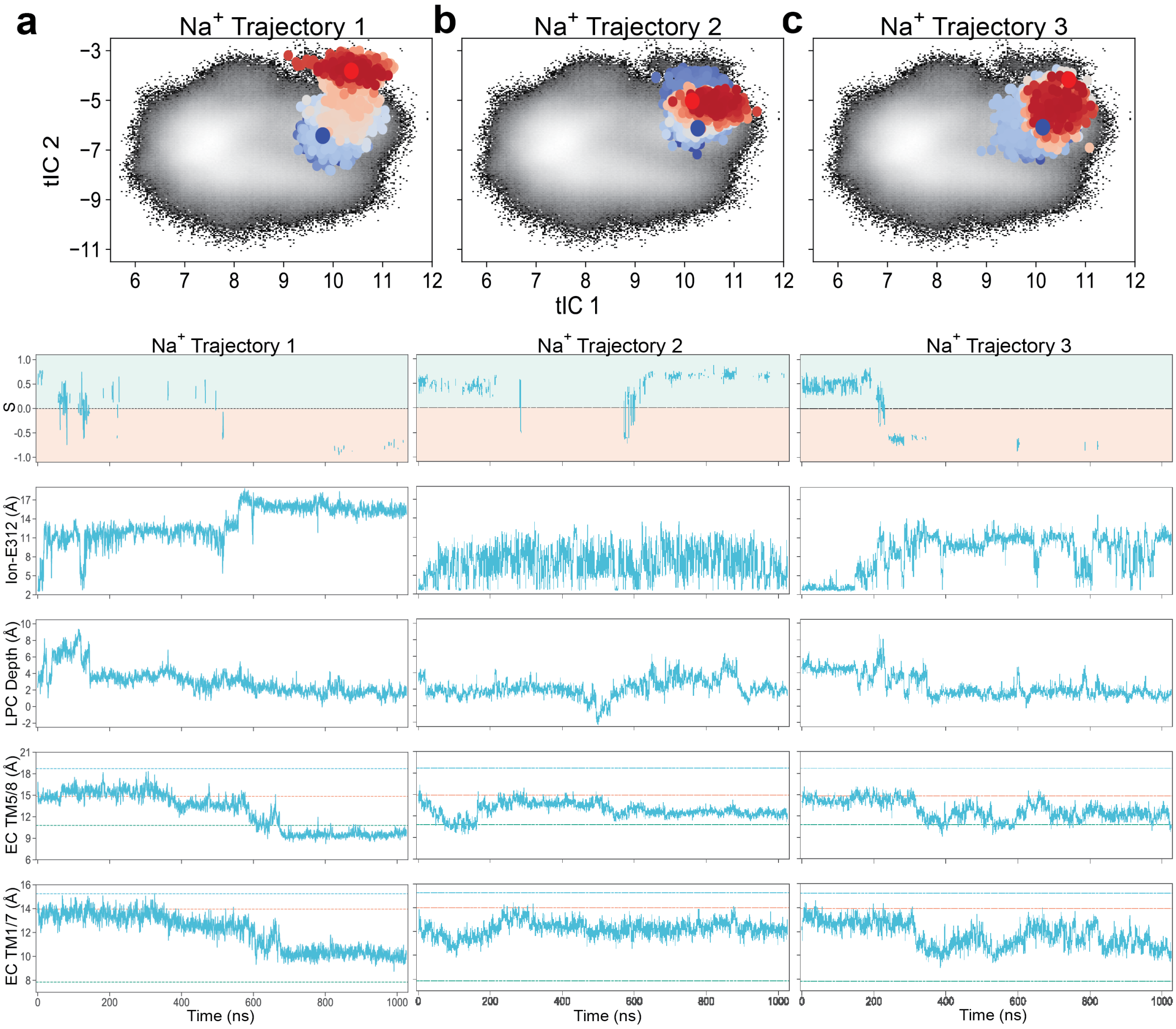

**Supplementary Figure 8. Time evolution of LPC tail orientation and EC distances in trajectories that visit Microstate 5**. **(a–c)** $Na^+$ trajectories projected onto the tIC1–tIC2 space. Colored points indicate the time-progression of each trajectory (starting in blue and ending in red). The panels below show (from top to bottom) the corresponding time traces: the LPC tail orientation S variable (defined in Methods, and calculated only for the frames in which the LPC was bound at E312), the ion–E312 distance (measured to the C$\delta$ atom of E312), the LPC headgroup insertion depth in the central cavity (z-distance to F399 Cα, as defined in **Figure 2**), and the EC TM1/7 (V200–F329 Cα) and TM5/8 (F61–A316 Cα) distances.

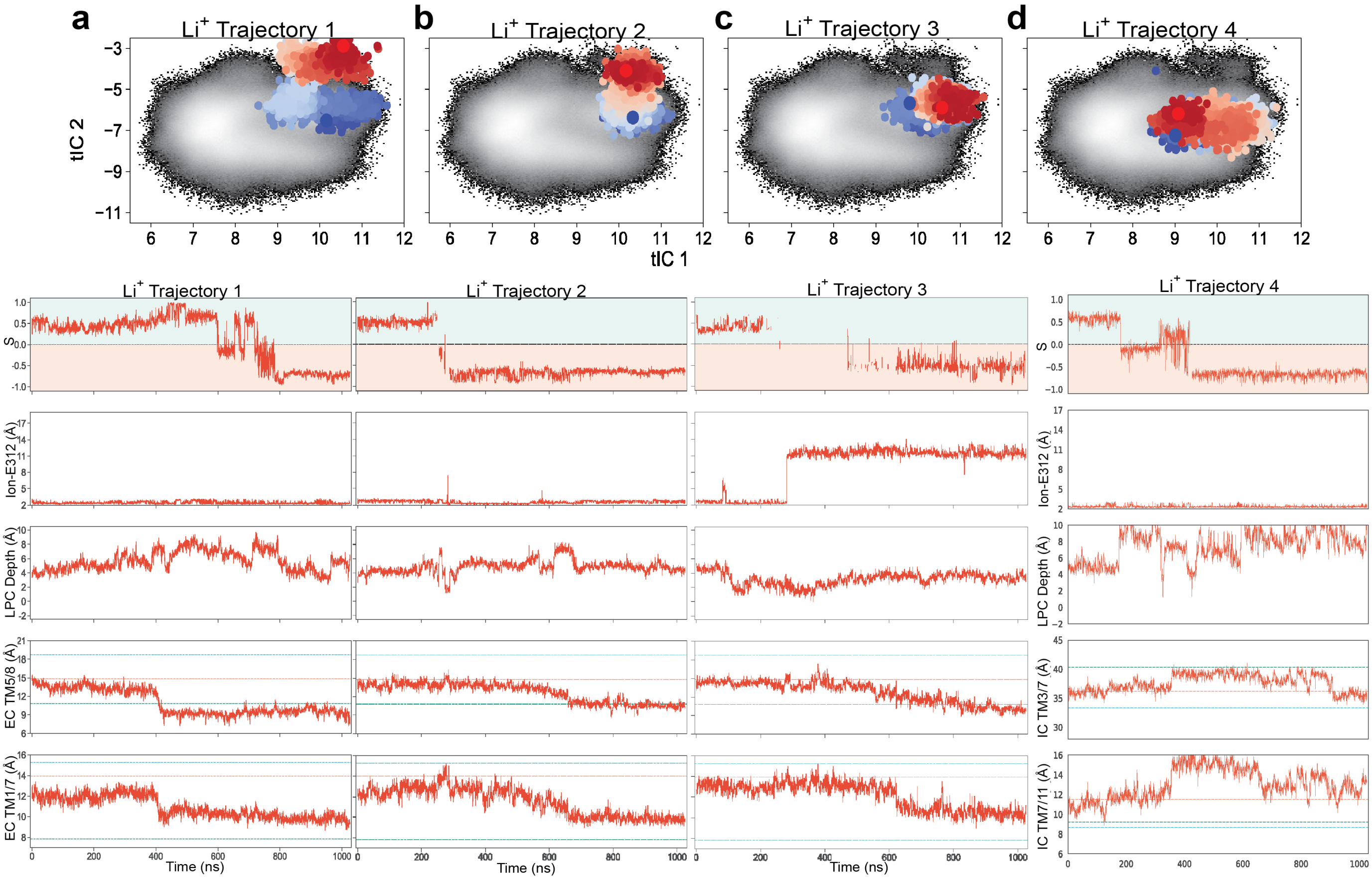

**Supplementary Figure 9. Time evolution of LPC tail orientation and EC distances in trajectories that visit Microstate 4 and 5 . (a–d)** $Li^+$ trajectories projected onto the tIC1–tIC2 space. Colored points indicate the time-progression of each trajectory (starting in blue and ending in red). The panels below show (from top to bottom) the corresponding time traces: the LPC tail orientation S variable (defined in Methods, and calculated only for the frames in which the LPC was bound at E312), the ion–E312 distance (measured to the C$\delta$ atom of E312), the LPC headgroup insertion depth in the central cavity (z-distance to F399 Cα, as defined in **Figure 2**), and for Microstate 5: the EC TM1/7 (V200–F329 Cα) and TM5/8 (F61–A316 Cα) distances; for Microstate 4: IC TM3/7 (I115–A293) and IC TM7/11 (Y294-F427).

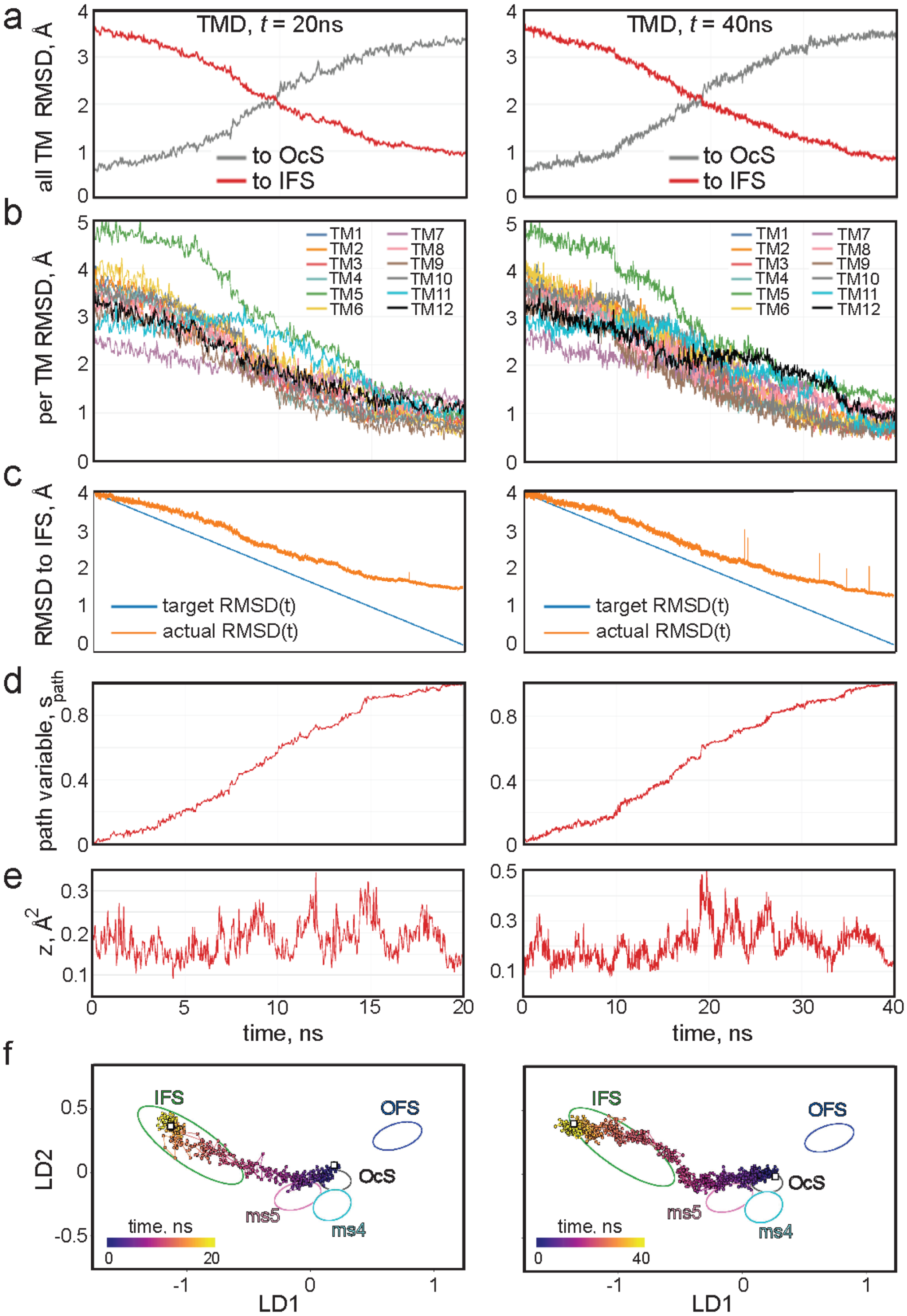

**Supplementary Figure 10. TMD simulations driving MFSD2A from OcS to IFS**. **(a)** TM domain Cα atom RMSD to OcS (grey) and to IFS (red) during t=20ns (left) and t=40ns (right) long TMD simulations. **(b)** Cα atom RMSD to IFS for each TM during t=20ns (left) and t=40ns (right) long TMD simulations. **(c)** Time evolution of the target (blue) and actual (red) TM domain heavy atom RMSD during t=20ns (left) and t=40ns (right) long TMD simulations. **(d-e)** Time evolution of the path variable, $s_{path}$ (d) and the distance from the path, z (e) during t=20ns (left) and t=40ns (right) long TMD simulations (see **Supplementary Text** for $s_{path}$ and z definitions). **(f)** Projection of the t=20ns (left) and t=40ns (right) long TMD simulations onto the LD space. The Mahalanobis ellipses, enclosing 95% of the data in the respective state classes, are shown (see Methods). The trajectory points are colored according to the time.

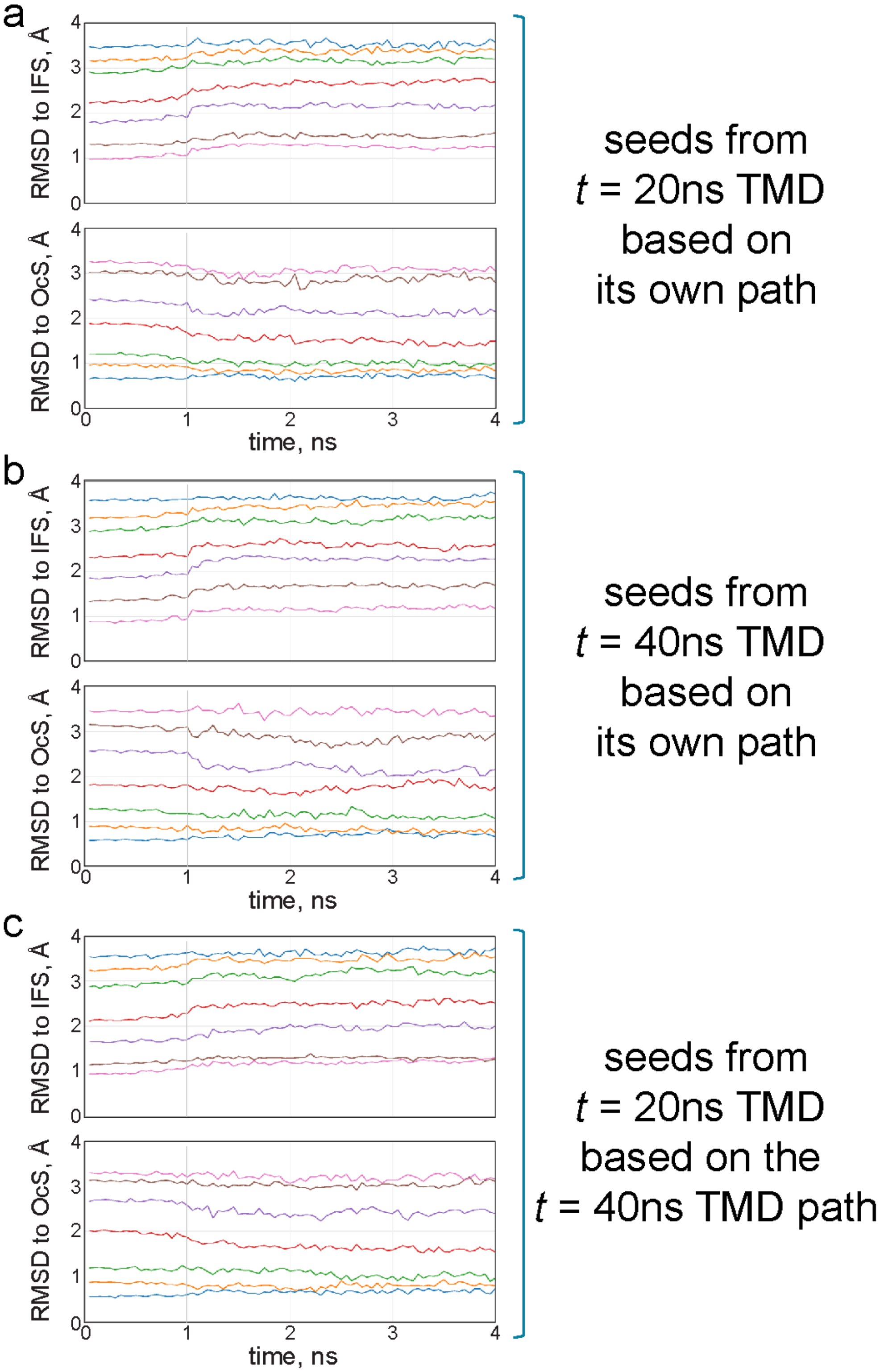

**Supplementary Figure 11. Relaxation of the seeds from the TMD runs. (a)** Time evolution of the TM domain Cα atom RMSD to IFS (top) and to OcS (bottom) in the relaxation MD simulations of the 7 seeds/structures that were selected from the t=20ns TMD runs by projecting them onto the t=20ns TMD path. **(b)** Time evolution of the TM domain Cα atom RMSD to IFS (top) and to OcS (bottom) in the relaxation MD simulations of the 7 seeds/structures that were selected from the t=40ns TMD runs by projecting them onto the t=40ns TMD path. **(c)** Time evolution of the TM domain Cα atom RMSD to IFS (top) and to OcS (bottom) in the relaxation MD simulations of the 7 seeds/structures that were selected from the t=20ns TMD runs by projecting them onto the t=40ns TMD path. See **Supplementary Text** for more details.

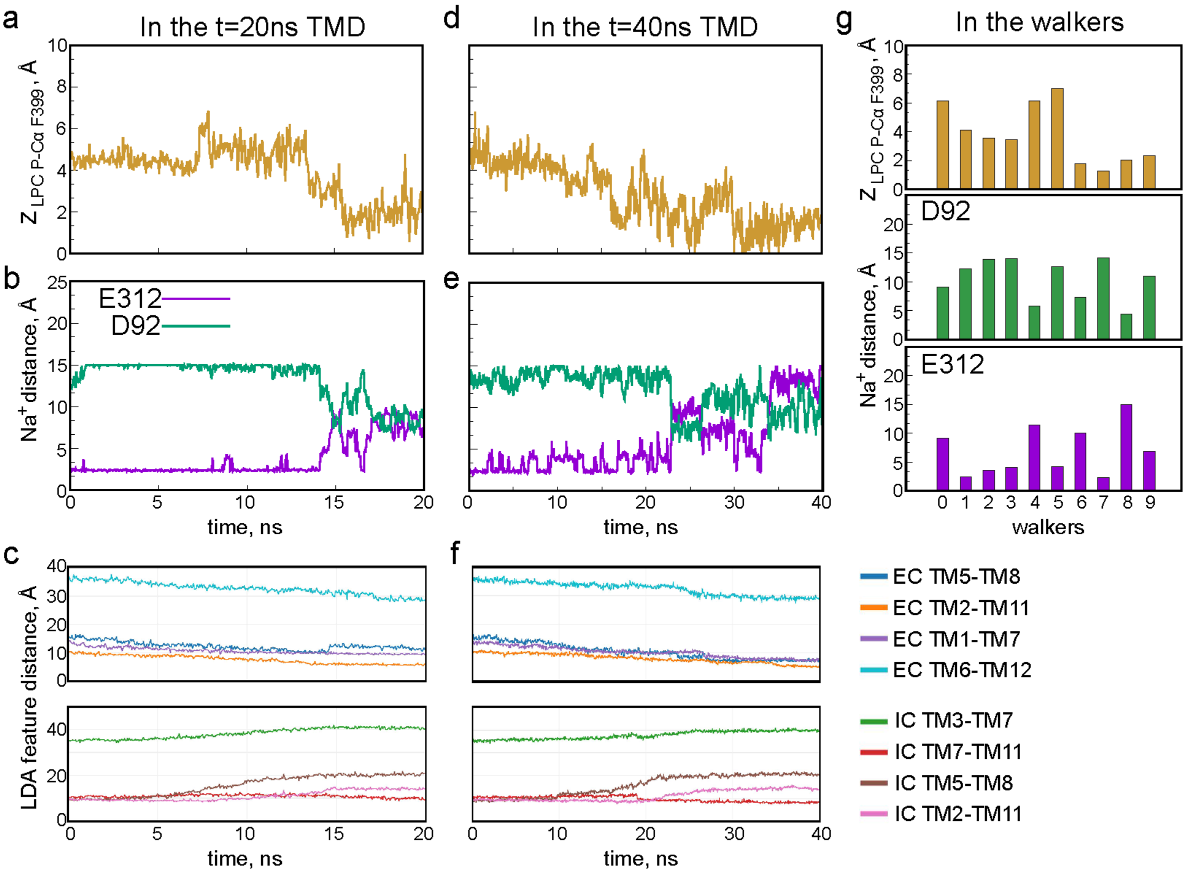

**Supplementary Figure 12. Structural changes during the TMD simulations. (a-b)** Change in the z-directional distance between the phosphorus atom of the LPC initially bound at E312 and Cα atom of F399 during the t=20ns (a) and t=40ns (b) long TMD simulations. z=0 represents the horizontal plane of the F399 Cα atom. **(c-d)** Distance between the sidechain heavy atoms of E312 (purple) or D92 (green) and the nearest $Na^+$ ion during the t=20ns (c) and t=40ns (d) long TMD simulations. **(e-f)** Time evolution of the 8 pair-wise distances used in the tICA and LDA dimensionality reduction analyses during the t=20ns (e) and t=40ns (f) long TMD simulations. **(g)** Z-directional distance between the phosphorus atom of the LPC initially bound at E312 and Cα atom of F399 (top), distance between the sidechain heavy atoms of E312 and the nearest $Na^+$ (middle), and distance between the sidechain heavy atoms of D92 and the nearest $Na^+$ (bottom) in the 10 walker structures used to initialize LDA-WTMetaD.

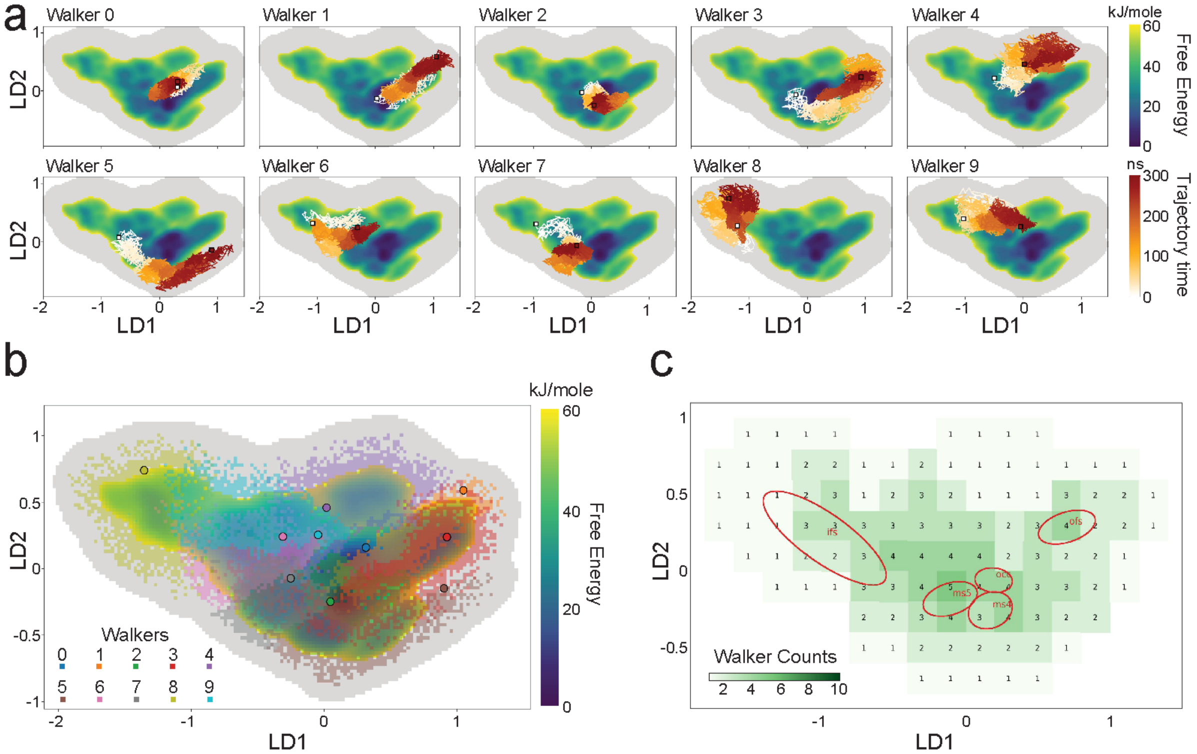

**Supplementary Figure 13. Walker coverage of the FES during LDA-WTMetaD. (a)** Individual walker trajectories projected onto the final FES. The walker trajectories are colored according to time from white → orange → dark red; open square represents start, and filled dot – end of each walker trajectory. The FES is colored according to the F values with grey background representing regions with F>60 kJ/mole. **(b)** Each walker's visited cells over the whole run are drawn in its own color on top of the FES (same F scale coloring as in panel a). Overlapping footprints are blended. Circles are the final positions of the walkers at 300ns. **(c)** Number of walkers sampling each region of the LD space. Number of distinct walkers that spent at least 1ns in each 0.2 × 0.2 LD cell over the whole run (color coded and printed numbers). Red ellipses are the 95% state regions. The OcS/ms4/ms5 region and the central channel toward IFS are sampled by 3–5 walkers per cell (maximum 5), the IFS ellipse by 1–3 and the OFS ellipse by 2-4.

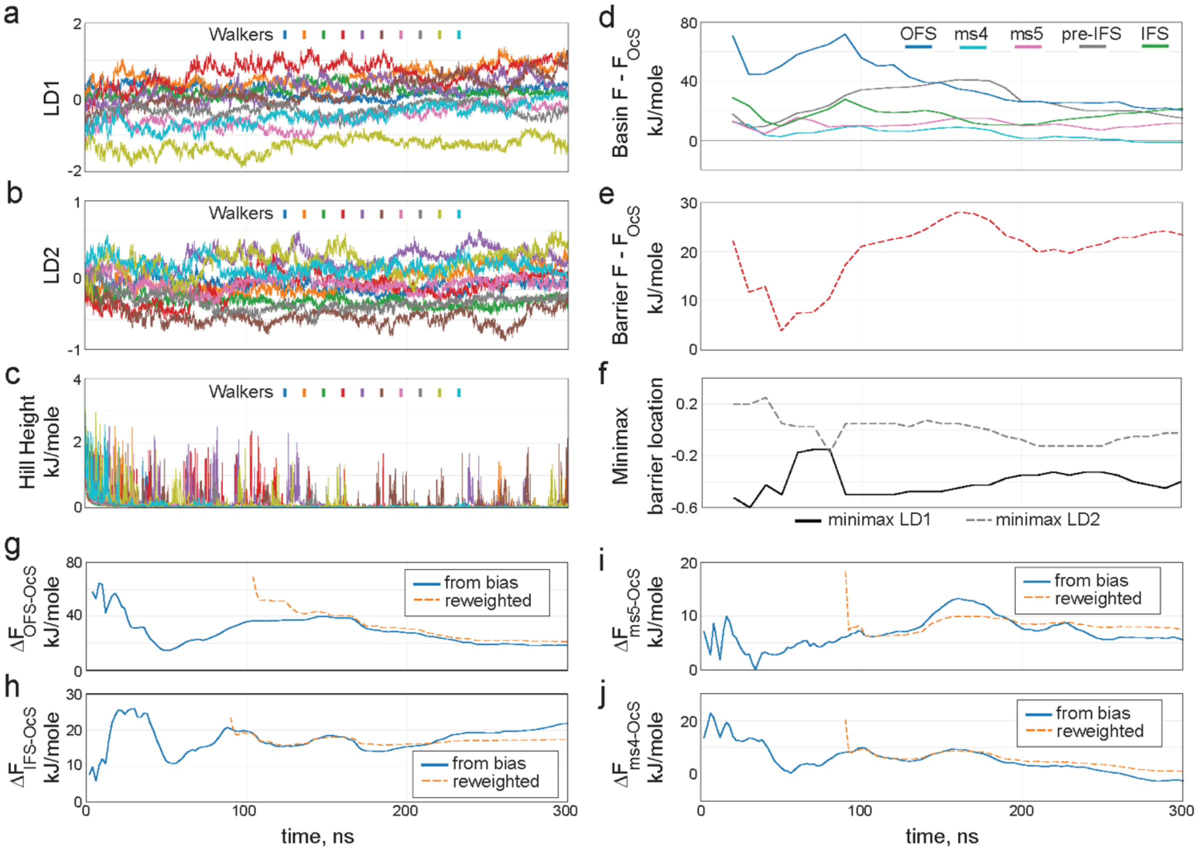

**Supplementary Figure 14. Convergence of the LDA-WTMetaD simulations. (a-b)** Time evolution of the walker positions along LD1 (**a**) and LD2 (**b**) during the LDA-WTMetaD. **(c)** Height of the Gaussian each walker deposited as a function of simulation time per walker. Hill heights fall from the initial 3 kJ/mole to near zero within ~20ns; late spikes of 1–2 kJ/mole are due to walkers entering regions with little bias. **(d-e)** Time evolution of basin free energies (d) and the main barrier (e) along the Route 1 OFS→IFS pathway (see **Figure 8d-f** in the main text). The values are calculated relative to the OcS basin from the FES reconstructed every 10ns per walker. **(f)** LD1 (solid) and LD2 (dashed) coordinates of the minimax barrier as a function of time during the LDA-WTMetaD (see Methods). **(g-j)** Free energy of the OFS (g), IFS (h), ms5 (i), and ms4 (j) state regions on the FES relative to OcS as a function of simulation time per walker calculated from the accumulated bias (solid) and by reweighting the walker frames (dashed lines; starts at ~90–105 ns, once the bias is quasi-static, i.e., rms change of the FES < 1 kJ/mole per 2 ns; see Methods). The OFS and ms5 values are flat within the last 50ns of the trajectory, ms4 is stable after ~280ns. The remaining drift on the IFS side limits the precision of the IFS-side energies, but not the order of states along the pathway or the location of the rate-limiting barrier, which have been stable since ~190 ns per walker (panel e).

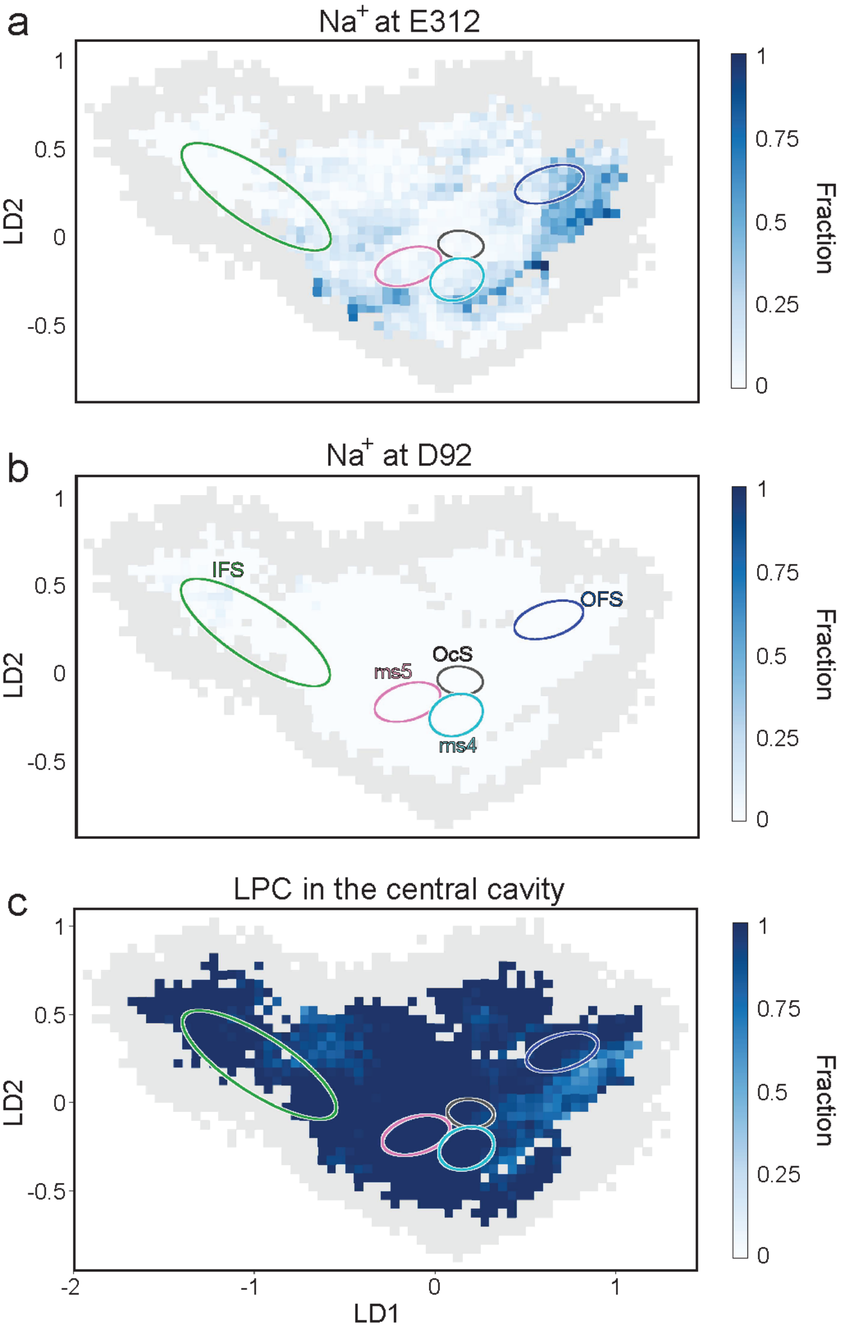

**Supplementary Figure 15. Ion and LPC occupancies during LDA-WTMetaD. (a)** Fraction of frames per cell (0.05 × 0.05 LD-unit size) with $Na^+$ ion within 3.5Å of E312. **(b)** Fraction of frames per cell with $Na^+$ ion within 3.5Å of D92. **(c)** Fraction of frames per cell with LPC in the central cavity, LPC is considered in the cavity when the z coordinate of its phosphorus atom lies between those of the E312 and residue 399 Cα atoms. The colored ellipses on all the panels are the 95% state regions, and light grey regions represent cells with fewer than 20 frames. $Na^+$ is bound at E312 in 26% of OFS frames, but only 2% of OcS, 10.5% of ms4, 5.8% of ms5 and 3.3% of IFS frames. D92 associates with $Na^+$ only at the far-IFS edge beyond the IFS ellipse (1.2 % of IFS frames). LPC, on the other hand, remains bound in the central cavity nearly in all frames (96 % of OFS, 97 % of OcS, 99.6 % of ms4, 100% of ms5 and 98 % of IFS).

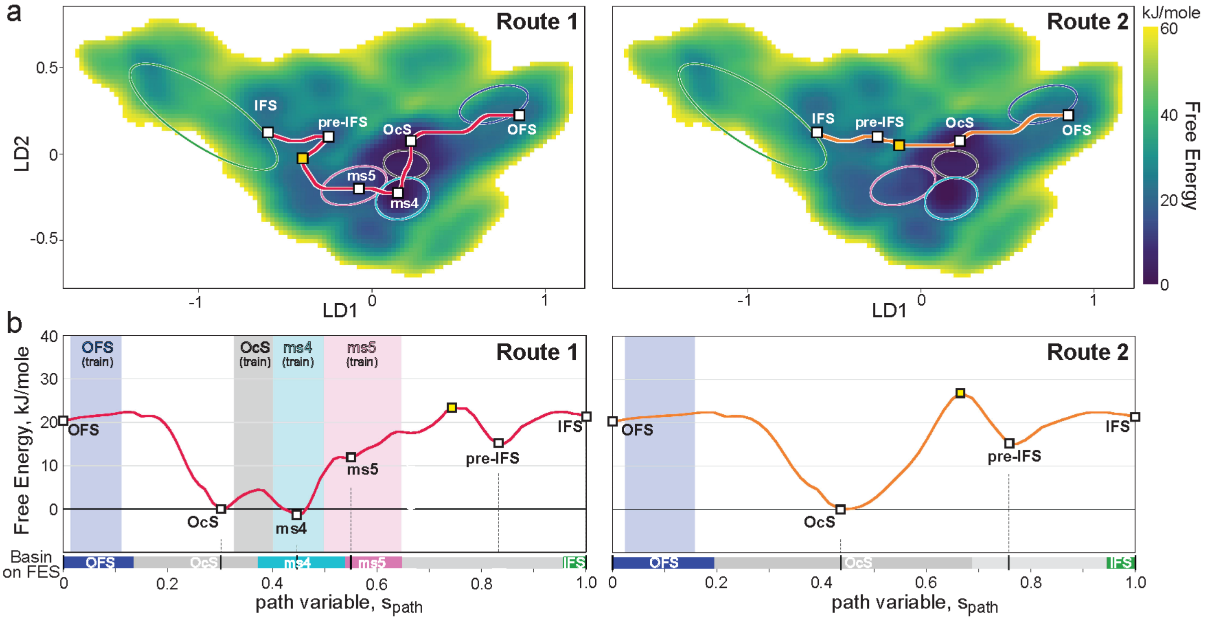

c

**Barrier Crossings along Route 1**

| Transition | Barrier (kJ/mole) | Crossings (fwd/back) | Walker ID | First-Last Event (ns) |
| --- | --- | --- | --- | --- |
| OFS→OcS | 22.4 ± 1.6 | 2 (1/1) | 1 | 41-194 |
| OcS→ms4 | 4.5 ± 1.1 | 3 (2/1) | 1, 2 | 9-158 |
| ms4→ms5 | 12.0 ± 1.5 | 11 (5/6) | 2, 3 | 7-100 |
| ms5→pre-IFS | 23.4 ± 3.3 | 2 (1/1) | 7 | 47-54 |
| pre-IFS→IFS | 22.4 ± 2.4 | 4 (1/3) | 5, 6 | 7-184 |

**Barrier Crossings along Route 2**

| Transition | Barrier (kJ/mole) | Crossings (fwd/back) | Walker ID | First-Last Event (ns) |
| --- | --- | --- | --- | --- |
| OFS→OcS | 22.4 ± 1.6 | 2 (1/1) | 1 | 41-194 |
| OcS→pre-IFS | 26.9 ± 3.7 | 0 | - | - |
| pre-IFS→IFS | 22.4 ± 2.4 | 4 (1/3) | 5, 6 | 7-184 |

**Supplementary Figure 16. Energetically most favorable OFS→IFS routes from LDA-WTMetaD.** (**a**) The two most probable OFS→IFS routes, Route 1 (left) and Route 2 (right) on the FES (colored according to the F value relative to the OcS basin). Squares mark basins (white) and the highest barrier (yellow). (**b**) F (relative to the OcS basin) against the normalized path variable along Route 1 (left) and Route 2 (right) from panel a. Shaded bands: stretches of the routes inside the 95% ellipse of the indicated training states. The bars below the panels show the FES basin each point belongs to. (**c**) Statistics of barrier crossings along Route 1 (left) and Route 2 (right). For each transition shown are barrier height (relative to the OcS basin), number of total as well as forward and backward barrier crossings, walker IDs that crossed the barrier, and the first and last crossing event timepoints. The errors on the barrier heights represent SDs (see Methods).

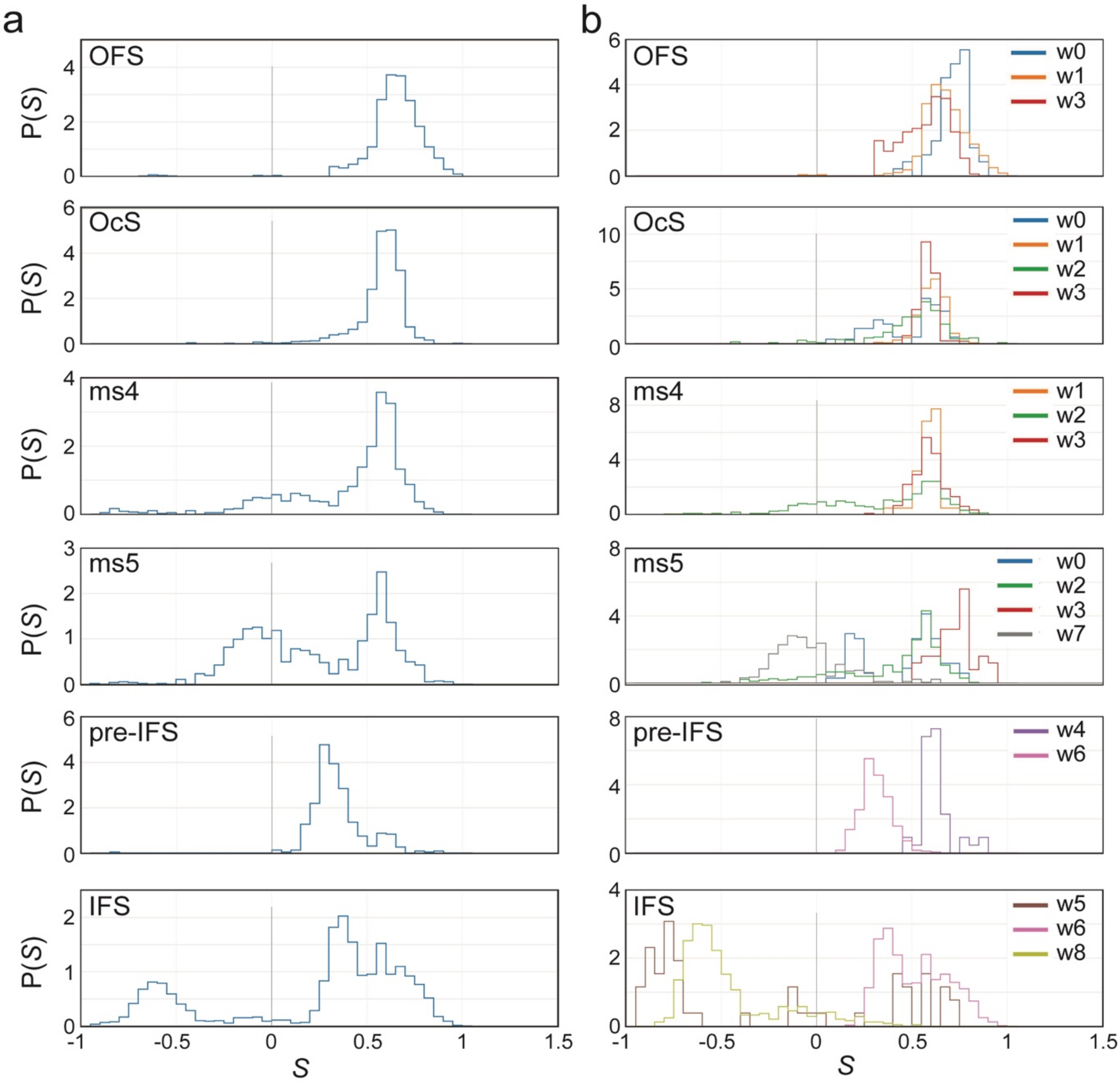

**Supplementary Figure 17. Orientation of the E312-bound LPC tail during LDA-WTMetaD. (a)** Histograms of S parameter values (see Methods) in OFS, OcS, ms4, ms5, pre-IFS, and IFS FES basins. **(b)** The same as in panel a, only presented per individual walker that visited the respective basin during the simulations.

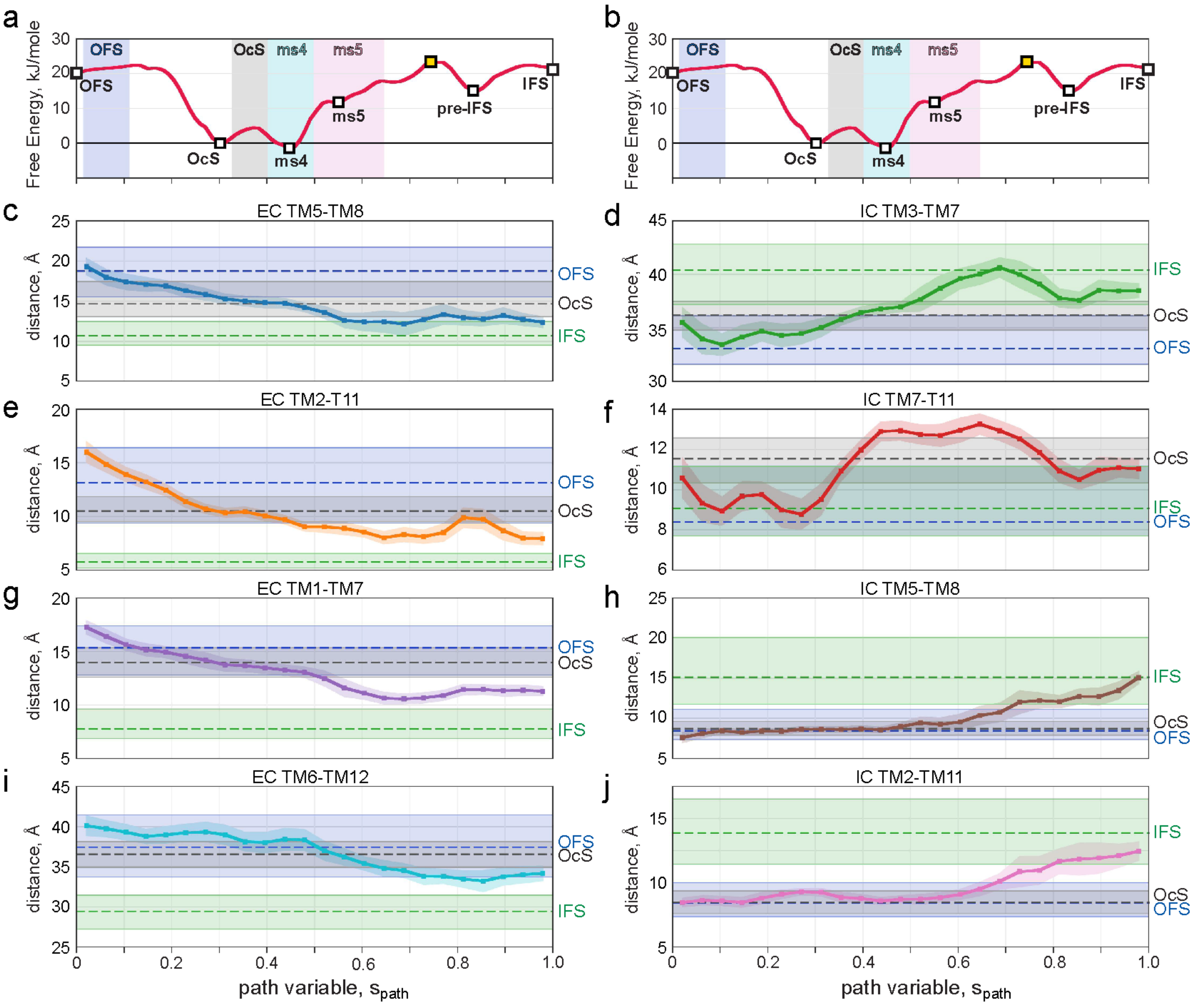

**Supplementary Figure 18. Structural changes in MFSD2A along Route 1 OFS→IFS pathway. (a-b)** The free energy profile along Route 1 reproduced from **Figure 8f** shown here as a guide. **(c-j)** Evolution of the eight pair-wise distances used in tICA/LDA analysis (see also **Supplementary Figure 1**) as a function of the path variable $s_{path}$. On each panel, shaded bands represent stretches of the route inside the 95% ellipse of the indicated training states (OFS, OcS, ms4, ms5). Panels c-j also depict mean reference values for the respective distances in the training OFS (black), OcS (blue), and IFS (green) sets (horizontal dashed lines), and the 95%-iles of the training data (shaded rectangles); see also **Supplementary Figure 1** histograms.

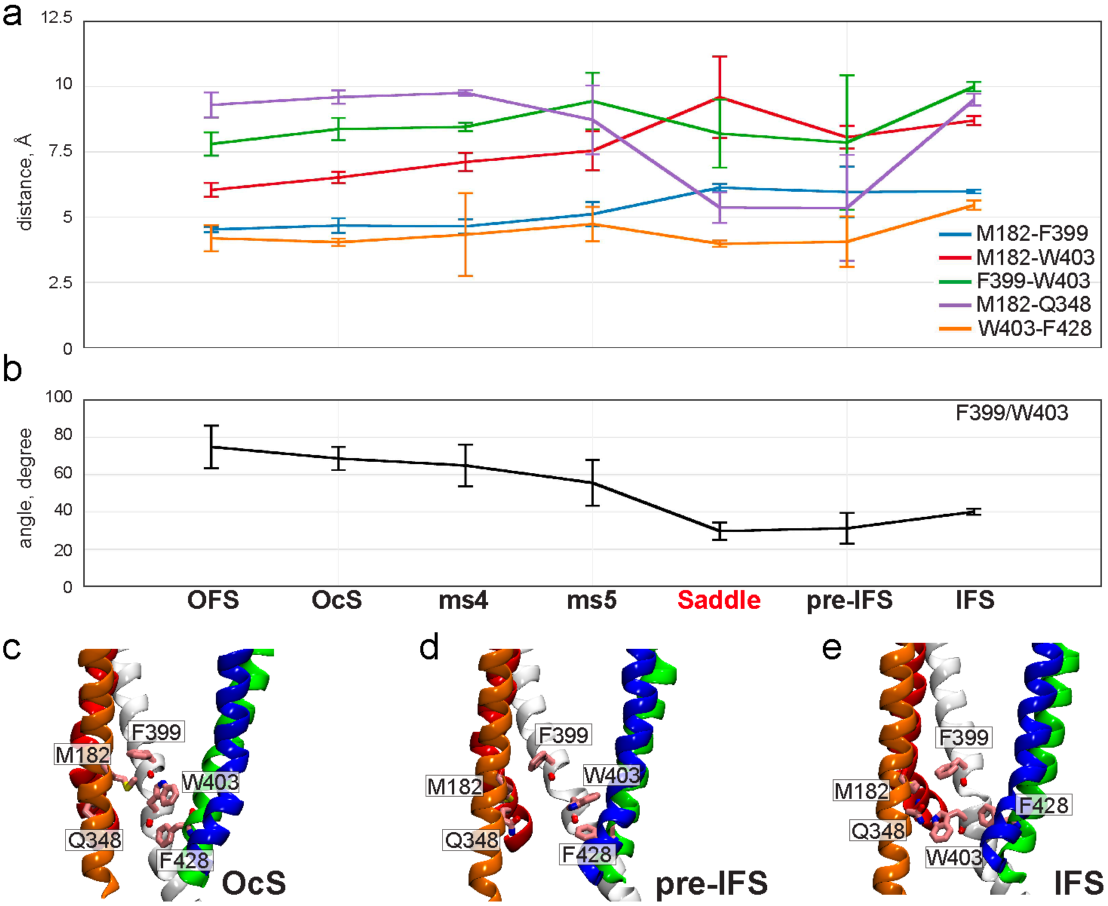

**Supplementary Figure 19. The IC gate geometry along the Route 1.** **(a)** Distance between M182 SD atom and the F399 ring centroid (blue), between M182 SD atom and the W403 ring centroid (red), between F399 to W403 ring centroids (green), between M182 to Q348 sidechain heavy atoms (purple), and between W403 to F428 sidechain heavy atoms (orange) in the Route 1 regions (OFS, OcS, ms4, ms5, Saddle/barrier, pre-IFS, and IFS). **(b)** Angle between the F399 and W403 ring normals (with 0° being parallel rings and 90° – perpendicular) in the Route 1 regions. Error bars in panels a-b represent SD of per-walker means (walkers with ≥ 50 frames in the region), or SEM from 5-ns block means (used for the IFS where only one walker qualified). **(c-e)** Representative structural snapshots of MFSD2A in OcS (c), pre-IFS (d), and IFS (e) highlighting conformational switch in M182 (interacting with F399/W403 in OcS, swaying towards Q348 in pre-IFS and then disengaging from it in IFS) and relative rearrangement of the F399 and W403 rings from more parallel in OcS to more perpendicular in IFS.

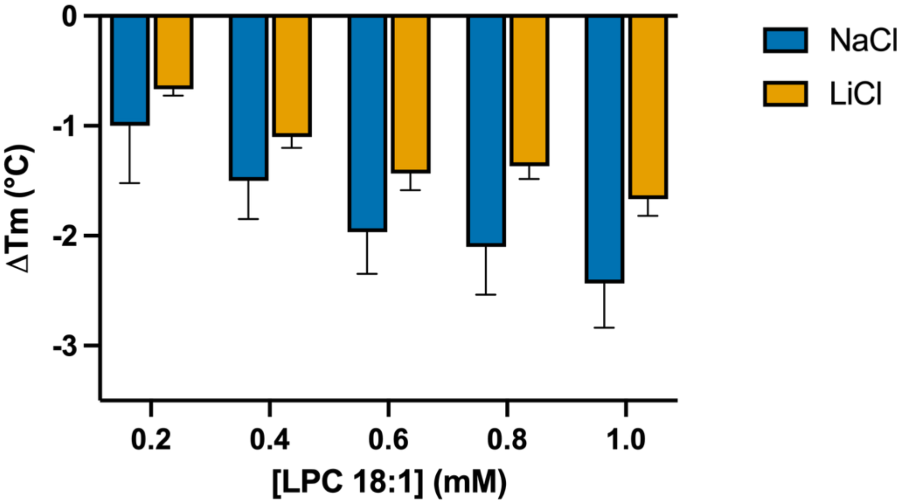

**Supplementary Figure 20. LPC 18:1 destabilizes MFSD2A less in the presence of $Li^+$ than $Na^+$.** Thermal stability measurements using nano differential scanning fluorimetry (nanoDSF) were performed on purified MFSD2A incubated with increasing concentrations of LPC 18:1 (0.2-1.0 mM) in buffer containing either NaCl (blue) or LiCl (yellow). Melting temperatures ($T_m$) were determined from the inflection point of the $F_{350}/F_{330}$ ratio, taken as the maximum of its first derivative. $\Delta T_m$ was calculated relative to control (10.4% DMSO, 0 mM LPC) in the same salt condition within each experiment. Data are from three independent experiments (n=3), each in technical duplicate, from two independent protein preparations. Bars represent the mean and error bars represent standard deviation.

**Supplementary Movie 1. NaCl system: $Na^+$ release from E312 is followed by the LPC tail orientation switch and progression of LPC toward the intracellular side.** The movie shows a representative unbiased MD trajectory in the NaCl system (Trajectory ID 3; described in **Supplementary Figure 8c**), in which MFSD2A transitions from the OcS to the ms4/ms5 mixed states. The protein is shown as a white cartoon, with TM2 (blue), TM5 (orange), TM8 (red) and TM11 (green) highlighted. Residues D92 (blue) and E312 (magenta) are shown in VDW representation, the intracellular gate residues M182, F399 and W403 in pink licorice, $Na^+$ as a yellow sphere, and the LPC substrate in VDW representation. At the start of the trajectory, the LPC headgroup is engaged in $Na^+$-mediated interactions with E312, and its hydrocarbon tail is oriented toward TM1/TM8 ($S > 0$). $Na^+$ then dissociates from E312, and the LPC tail switches orientation toward TM7/TM8 ($S < 0$). This is followed by contraction of the extracellular TM1/7 and TM5/8 distances and progression of the LPC headgroup toward F399 on the intracellular side. Water molecules, all the other lipids and ions are omitted for clarity.

**Supplementary Movie 2. LiCl system: $Li^+$ remains bound at E312 and retains LPC in the central cavity despite the LPC tail orientation switch.** The movie shows a representative unbiased MD trajectory of MFSD2A in the LiCl system (Trajectory ID 1; described in **Supplementary Figure 9a**). The protein is shown as a white cartoon with TM2 (blue), TM5 (orange), TM8 (red) and TM11 (green) highlighted, as in Figure 1, and LPC is shown in VDW representation. Residues D92 (blue) and E312 (magenta) are shown in VDW representation, the intracellular gate residues M182, F399 and W403 in pink licorice, and $Li^+$ as a pink sphere. Starting from the OcS with the LPC headgroup bound at E312 via $Li^+$ and the tail oriented toward TM1/TM8 ($S > 0$), the extracellular ends of TM5/TM8 and TM1/TM7 come together, and the LPC tail subsequently switches toward TM7/TM8 ($S < 0$). Throughout the trajectory, $Li^+$ remains bound at E312 (ion–E312 distance ~2.3 Å; **Supplementary Figure 9a**), and the LPC headgroup stays in the central cavity, with no progression toward the intracellular side. Water molecules, all the other lipids and ions are omitted for clarity.

### SUPPLEMENTARY TEXT

#### $Na^+$ and $Li^+$ induce distinct LPC binding modes at E312

Analysis of the ion coordination shell at E312 and the coordinated LPC headgroup interactions revealed further differences between the NaCl and LiCl systems. This analysis, shown in **Supplementary Figure 2**, was restricted to the subset of replicates in which LPC and ion were simultaneously bound at E312 (243 of 456 replicates for LiCl and 247 of 456 for NaCl). Both $Li^+$ and $Na^+$ at the E312 site are coordinated by one E312 carboxylate oxygen, one LPC phosphate oxygen, and a variable number of water molecules. Thus, $Li^+$ most frequently adopts a total coordination number of 5 (55.9% of frames) or 6 (29.6% of frames), with a mean of ~5.4 and an average of 2.47 coordinating waters. In contrast, $Na^+$ most frequently adopts a total coordination number of 6 (44.2% of frames), 7 (32.8% of frames), or occasionally 8 (6.6% of frames), with a mean of ~6.3 and an average of 3.48 coordinating waters. As expected from its smaller size, $Li^+$ forms closer contacts with the E312 carboxyl group (major peak at 2.28 Å [95% CI: 2.28–2.29]) than $Na^+$ (the peak at 2.74 Å [95% CI: 2.74–2.75], **Supplementary Figure 2c**). This brings the LPC phosphate closer to E312 in LiCl (4.92 Å [95% CI: 4.89–4.96] vs. 5.76 Å [95% CI: 5.67–5.82] in NaCl; **Supplementary Figure 2d**). $Li^+$ is also more dehydrated than $Na^+$ (**Supplementary Figure 2e**), as $Na^+$ is coordinated by an average of 3.48 waters [95% CI: 3.35–3.63] compared to 2.47 [95% CI: 2.39–2.54] for $Li^+$.

Interestingly, the specific orientation of the LPC tail further modulates the interactions at E312. In the LiCl, when the LPC tail is oriented toward F318/I332 ($S<0$ orientation; **Supplementary Figure 2c**), the major peak for the ion-E312 distance distribution (~2.28 Å [95% CI: 2.28–2.29]) is enhanced, suggesting that the $S<0$ orientation promotes a more compact $Li^+$ binding site at E312. At the same time, the LPC phosphate moiety positions closer to E312 when the LPC tail is in $S<0$ orientation (major peak at ~4.87 Å; [95% CI: 4.85–4.93], **Supplementary Figure 2d**). Concomitant with these trends, we find that in $S<0$ conformations, the extent of $Li^+$ hydration decreases (1.93 water molecules [95% CI: 1.82–2.07] vs. 2.58 [95% CI: 2.50–2.65] in $S>0$; **Supplementary Figure 2e**).

In contrast, in the presence of $Na^+$ at the E312 site, the LPC tail orientation does not have a strong effect on the ion-E312 and LPC-E312 interactions, or on the ion coordination shell overall (NaCl $S>0$: 3.57 water molecules [95% CI: 3.41–3.74] vs. $S<0$: 3.07 [95% CI: 2.96–3.29]; **Supplementary Figure 2e**). Overall, this analysis reveals that $Li^+$ at E312 creates a tighter, more compact interaction site for LPC compared to $Na^+$, and that, in the presence of $Li^+$ at this site, the LPC tail orientation and the LPC headgroup binding propensities at E312 are coupled to each other. Our results indicate that $Na^+$ and $Li^+$ binding at E312 give rise to distinct LPC tail orientations, LPC headgroup and ion positioning with respect to E312, and ion hydration, provides an explanation for the different binding kinetics for the two ions at E312 uncovered in our MSM/TPT analysis. In light of these ion-specific differences, and our previous findings that $Na^+$ and LPC co-binding at E312 promotes OFS→OcS transitions in MFSD2A, we next examined how the occupancy of the E312 site by $Na^+$ or $Li^+$ in the current simulations influenced protein conformation.

#### Path collective variables analysis of the Targeted MD (TMD) trajectories and selection of seeds for multiple walker LDA-well tempered metadynamics (LDA-WTMetaD)

In order to select from the TMD trajectories seed structures (walkers) for subsequent LDA-WTMetaD simulations, the following steps were taken:

1) Each TMD pathway (t=20ns and t=40ns) was divided into 12 nodes. Each node represented an aligned average of Cα coordinates over a 1ns window (to remove thermal noise of single frames), the first node being the starting OcS structure and the last node – the average over the last 1ns of the TMD. With this procedure, adjacent node-to-node RMSD varied within 0.46-0.8Å. Following path collective variables analysis described by[62], we then calculated progress along the path ($s_{path}$) and the distance from the path ($z$) according to:

$$s_{path} = \sum i e^{-\lambda {d_i}^2} / \sum e^{-\lambda {d_i}^2}$$

$$z = -(1/\lambda) ln \sum e^{-\lambda {d_i}^2}$$

where $d_i$ is the Cα RMSD of the TMD frame to $i^{th}$ node, and

$\lambda = 2.3/\langle RMSD\ between\ adjacent\ nodes \rangle \approx$ 6.5 $Å^{-2}$.

As shown in **Supplementary Figure 10d-e**, for both runs $s_{path}$ rises from 0 to 1 as $z$ stays low and relatively flat, confirming that each run follows a defined path.

2) We then divided the two pathways into 7 “targets” corresponding to $s_0$ = 0, 0.15, 0.27, 0.5, 0.65, 0.85, 1 values for the t=40ns run pathway and to $s_0$ = 0.04, 0.15, 0.27, 0.5, 0.65, 0.85, 1 values from the t=20ns run (the 0.04 offset for the first $s_0$ between the two runs was chosen so to avoid selecting twice the same target that would correspond to the initial OcS structure). For each target $s_0$, candidate frames were those with $|s - s_0| \leq 0.25$ node spacing and $z$ parameter below the $z_{WALL}$ set as 1.5 x the $99^{th}$ percentile of $z$ over all the frames in the run. Among the candidates, the frame with the lowest $z$, i.e. the frame closest to the reference path at that progress, was selected. If no frame satisfied both criteria, the frame with $s_{path}$ closest to $s_0$ was used.

Using this formulation, 3 sets of structures were selected: 7 structures from the t=40ns TMD on its own $s_{path}$ pathway, 7 structures from the t=20ns TMD on its own $s_{path}$ pathway, and 7 structures from the t=20ns TMD on the $s_{path}$ pathway of the t=40ns TMD.

3) The selected 21 seeds were subjected to short 2-stage MD relaxation protocol using NAMD 3.0b6. Stage 1 included: minimization for 2000 steps, and velocity reset at 310K followed by 1ns NPT MD simulations with positional restraints on the TM backbone that were gradually released (1.0 → 0.5 → 0.25 → 0.1 kcal/mol/$Å^2$). During Stage 2, NPT MD simulations were performed for 3ns without positional restraints but using harmonic Colvars restraint on $s_{path}$ variable at the seed value (force constant of k = 10 kcal/mol per node-$spacing^2$). The resulting analysis of MD trajectories (**Supplementary Figure 11**) showed TM Cα RMSD flat during stage 1, then drifting by 0.2–0.3 Å when the backbone restraints were released, plateauing within ~0.2ns, indicating each seed settling into a local basin.

4) From the last frames of the 21 trajectories, we selected 10 structures as starting seeds/walkers for LDA-WTMetaD using the following four criteria: i) Structures within ~0.15Å RMSD of each other were treated as duplicates. This applied to the $s_0$ = 0 and 0.15 seeds of every set, the three $s_0$ = 0.27 seeds, and, in Set 3, the $s_0$ = 0.85 and 1 seeds, which converged

to the same structure; ii) Only two walkers were placed on the OcS side; this was because of the downhill slope toward the OcS seen during relaxation, suggesting the walkers would spontaneously sample this state; iii) Concentrating on the middle of the transition and the IFS end – the stretches of the pull that met the most resistance (release of TM5 and rearrangement of TM5/6/11/12 **Supplementary Figure 10b**). Seeds from both the t=40ns and the t=20ns routes were kept in this range; and iv) Covering the RMSD range evenly.

The selected structures spanned 3.73–1.18 Å TM Cα RMSD range from the IFS target and 0.67–3.34 Å TM Cα RMSD range from the OcS (**Supplementary Table 6**). The pairwise TM Cα RMSD computed between the final structures showed that each seed’s nearest neighbor lied 1.00–1.16 Å away.
